# Interaction between mutational processes and coding sequences drive enrichments of specific loss-of-function mutations in tumor suppressor genes

**DOI:** 10.64898/2026.12.15.774256

**Authors:** Diljeet Kaur, Ziyue Gao

## Abstract

The occurrence of driver mutations varies across cancer types and among tumors of the same type. Although these differences are largely attributed to stochasticity and variation in somatic selection, they may also reflect differences in the baseline mutation probabilities across tumors. Here, we tested whether mutational processes differ in their propensity and sequence-context preferences in generating loss-of-function mutations in tumor suppressor genes. By enumerating all possible predicted loss-of-function mutations in 84 high-confidence tumor suppressor genes, we quantified the loss-of-function susceptibility of these genes to each COSMIC single-base substitution mutational signature. We found that stop-gain and splice-disrupting mutations are both concentrated in a limited subset of trinucleotide mutation types, with stop-gain mutations particularly enriched for C>A and C>T substitutions, reflecting the structure of the genetic code. Furthermore, mutational signatures differ substantially in their propensity to generate predicted loss-of-function mutations, with SBS10a, SBS10d, and SBS36 showing the highest stop-gain propensities due to the predominance of C>A mutations in specific sequence contexts in their profiles. Consistent with our predictions, *POLE* exonuclease domain-mutant tumors were enriched for stop-gain mutations in sequence contexts preferentially targeted by SBS10a in endometrial cancer and by SBS10b in colorectal and endometrial cancers. We further extended our framework to systematically identify candidate signature-specific loss-of-function mutation hotspots across cancer types in the TCGA and PCAWG datasets, and found empirical support for several additional predictions, including SBS2-associated hotspots in breast and bladder cancers. Together, these findings show that the interaction between gene sequence and the sequence-context preferences of mutational processes can shape not only the rates of cancer driver mutations but also the identities of the specific mutations generated, thereby contributing to tissue-specific driver mutation hotspots.

**Author summary:** Cancer driver mutations help tumors develop and grow, and different tumors often carry distinct driver mutations. These differences can reflect both how much a mutation benefits a tumor cell and how often it arises. Here, we studied how mutational processes shape the chances that a mutation will inactivate a tumor suppressor gene, a gene that normally helps protect against cancer. By analyzing predicted loss-of-function mutations in tumor suppressor genes, we found that mutational processes differ in how likely they generate inactivating mutations and which DNA sequence contexts they favor. Mutations observed in human tumors supported several of our predictions of loss-of-function mutation enrichment in specific sequence contexts. These findings suggest that differences in how mutations arise help explain why particular driver mutations are often found in certain cancers.

## Introduction

Among the many somatic mutations in cancer genomes, a small subset are cancer driver mutations that promote tumor initiation and progression, whereas the vast majority are passenger mutations that do not contribute meaningfully to tumor fitness [1]. Because passenger mutations are largely unaffected by somatic selection, their genome-wide patterns are particularly informative for studying mutagenic processes operating in cancer genomes. Accordingly, mutational signatures were derived by decomposing catalogs of somatic mutations, dominated by passenger mutations, into characteristic combinations of mutations defined by mutation type and local sequence context [2, 3].These mutational signatures have revealed the effects of diverse endogenous and exogenous mutagenic processes, including DNA repair deficiencies, APOBEC deamination activity, ultraviolet radiation, tobacco smoke, reactive oxygen species activity, and defective DNA polymerase proofreading [2–6].

Heterogeneity in mutation rates across sites can give rise to systematic differences in the functional consequences of mutations. In particular, the sequence-context preferences of mutational processes can influence both where mutations occur and the types of functional alterations they produce. In support of this, Adler et al. analyzed somatic mutations across more than 12,000 cancer genomes and found that, across protein-coding genes, stop-gain mutations were disproportionately associated with mutational signatures linked to tobacco smoking, APOBEC activity, and reactive oxygen species. They further showed that these enrichments could be explained by the interaction between the trinucleotide preferences of these signatures and the structure of the genetic code [7]. Similarly, Mishra et al. found that mutational processes differ in their contributions to amino acid substitutions predicted to create or disrupt short linear protein motifs involved in cellular signaling [8]. Together, these studies suggest that the sequence context preferences of mutational processes are associated with specific classes of functional alterations they generate. However, both studies relied on attributing mutations already observed in tumors to mutational signatures, an approach limited by uncertainty in signature attribution [9] and the confounding effects of somatic selection. Moreover, neither study directly quantified the propensity of different mutagenic processes to generate specific classes of functional mutations in individual cancer driver genes based on their underlying sequence composition.

Whereas mutational processes influence which mutations arise in the first place, somatic selection favors the clonal expansion of cells harboring advantageous driver mutations. Thus, the abundance of a particular cancer driver mutation in a cancer type is expected to reflect the combined effects of mutation supply and somatic selection, as illustrated by several examples of observed recurrent driver mutations. For example, the recurrent *TP53* R249S mutation in hepatocellular carcinomas has been linked to aflatoxin exposure [10], and APOBEC-mediated mutagenesis has been implicated in the generation of recurrent *PIK3CA* E542K and E545K mutations in human papillomavirus-associated cancers [11]. More systematically, Giacomelli et al. integrated experimentally measured functional effects of thousands of *TP53* variants from saturation mutagenesis screens with estimates of their baseline mutation probabilities derived from mutational signatures. Their model incorporating both mutational probabilities and functional effects accurately predicted position-specific mutation frequencies in *TP53* observed across human cancers, illustrating the combined effects of mutational supply and somatic selection [12]. However, while these studies provide evidence that biased mutation supply can shape driver mutation patterns in individual cancer genes, they offer limited insight into the generality of this phenomenon.

Several recent studies have systematically examined associations between mutational signature activity and driver mutation patterns across cancer genes and cancer types. Using somatic mutation data from 11,336 tumors spanning 22 cancer types, Temko et al. identified associations between the occurrence of specific recurrent driver mutations and the activities of mutational signatures, including those associated with tobacco smoking, APOBEC activity, and mismatch repair deficiency. By further comparing the observed relative frequencies of alternative driver mutations within individual genes with their expected frequencies based on mutational signature activities, they found that differences in mutation supply alone could not fully explain the observed driver mutation patterns, suggesting an important role for differential somatic selection [13]. Similarly, Poulos et al. analyzed 7,815 cancer exomes across 26 cancer types and used logistic regression to identify associations between mutational signature activity and the occurrence of 50 recurrent driver mutations. They identified 39 significant associations across 11 cancer types, providing further evidence that mutational processes influence which driver mutations recur in tumors [14]. However, both studies focused on individual recurrent driver mutations, leaving open whether similar associations extend to classes of driver mutations that share functional effects but rarely recur at any single site.

Tumors with *POLE* mutations that impair its proofreading activity illustrate how a mutational process can preferentially generate a class of driver mutations. These tumors exhibit genome-wide hypermutability and strong sequence-context biases, specifically enrichments of T[C>A]T and T[C>T]G substitutions, characteristic of the *POLE*-associated mutational signatures SBS10a and SBS10b respectively [6, 15–17]. Previous studies have linked these sequence-context preferences to the enrichment of nonsense mutations at glutamic acid and arginine codons in tumor suppressor genes in *POLE*-mutant colorectal and endometrial tumors [16, 18]. These observations demonstrate how a mutational signature’s sequence context preferences and a gene’s sequence composition can jointly favor specific driver mutations. However, it remains unclear whether other mutational processes likewise favor specific loss-of-function (LoF) mutations in particular tumor suppressor genes.

Collectively, these studies provide compelling evidence that mutational processes shape the functional consequences of resultant mutations and contributes to variation in driver mutation patterns across tumors. However, many of these investigations started from mutations already observed in tumors and identified associations between particular driver mutations or mutation classes and mutational signatures before investigating the sequence features underlying these associations. A complementary approach would be to start from the sequences of cancer driver genes and the known context preferences of mutational processes to predict which functional mutations are more likely to arise, irrespective of whether they are recurrent or have even been observed in tumors. This approach would reveal how different mutational processes vary in their propensity to generate driver mutations and which sequence features make individual cancer driver genes more susceptible to these mutations.

Here, we address these questions by developing a sequence-based framework to characterize how different mutational processes contribute to the generation of predicted LoF (pLoF) mutations in tumor suppressor genes. Specifically, we enumerated all possible single-nucleotide substitutions in 84 high-confidence tumor suppressor genes and identified those predicted to generate stop-gain or splice-disrupting LoF mutations. We found that C>A and C>T substitutions account for a disproportionate share of stop-gain mutations, reflecting the structure of the genetic code, whereas splice-disrupting pLoF mutations are more evenly distributed across substitution classes. Accordingly, mutational signatures differ substantially in both their propensity to generate different classes of pLoF mutations and in the sequence contexts they favor. While SBS10a, SBS10d, and SBS36 exhibited the highest propensities to generate stop-gain pLoF mutations, SBS14 and SBS26 exhibited the highest propensities to generate splice-disrupting pLoF mutations. Analyses of somatic mutations from The Cancer Genome Atlas (TCGA) [19, 20] revealed that *POLE*-mutant endometrial tumors were significantly enriched for stop-gain pLoF mutations at glutamic acid codons in the sequence contexts favored by SBS10a, whereas both *POLE*-mutant colorectal and endometrial tumors were enriched for stop-gain pLoF mutations at arginine codons in the sequence context favored by SBS10b. Finally, we extended our framework to systematically predict candidate signature-specific pLoF mutation hotspots across tumor suppressor genes and cancer types, finding empirical support for several additional predictions in the TCGA and Pan-Cancer Analysis of Whole Genomes (PCAWG) [21] datasets, including SBS2-associated hotspots in breast and bladder cancers. Together, our findings show that the interaction between mutational processes and gene sequence features can bias the supply and spectrum of tumor suppressor LoF mutations available for somatic selection to act on.

## Results

### Codon composition of tumor suppressor genes influences the number of pLoF variants beyond gene length

Broadly, cancer can be promoted by loss-of-function (LoF) alterations in tumor suppressor genes or activating alterations in proto-oncogenes. In this study, we focused on tumor suppressor genes, because pLoF variants can be more readily identified from computational annotation, whereas activating variants are often more difficult to infer from sequence annotation alone [22, 23]. Given the lack of universal consensus on which genes function as tumor suppressors and the cancer types in which they exert tumor-suppressive effects [24, 25], we defined a high-confidence set of tumor suppressor genes by integrating information from four cancer driver gene compendia [25–28]. Three of these compendia computationally inferred cancer driver genes from non-neutral patterns of somatic mutation, whereas the fourth was based on expert manual curation of evidence from published literature [25]. To compile our list, we classified a gene as a tumor suppressor in a cancer type only when its role was supported by at least two sources with no conflicting classification (see Methods). Our stringent criteria yielded 145 high-confidence tumor suppressor gene-cancer type pairs, spanning 85 unique genes across 43 cancer types (S1 Table). Subsequent analyses focused on 84 genes, excluding *AMER1*, for which no variants met our pLoF criteria (see Methods).

We then functionally annotated all possible single-substitution variants in each tumor suppressor gene using VEP, which predicted their molecular consequences on the transcript including stop-gain, missense, synonymous, and splice-disruption [29]. To ensure the robustness of pLoF variants identified, we also used LOFTEE to filter for high-confidence pLoF variants [22]. The number of both total possible substitutions and high-confidence pLoF substitutions varied substantially across genes (Figs S1A and 1A). Despite these differences in absolute counts, the relative frequencies of functional annotation classes were relatively stable across genes (S1B and S2 Figs). On average, pLoF variants accounted for 4.5% (ranging from 1.3% to 8.8%) of all possible single-nucleotide variants in the coding sequence of each gene (S1B Fig). The relative contributions of different categories of pLoF variants were also broadly consistent across genes, with similar proportions of stop-gain (mean 63.5%) and splice-disrupting (mean 36.5%) variants (S2 Fig).

We first performed several sanity checks based on expected relationships of pLoF variant counts with gene structural properties. The number of possible stop-gain pLoF variants increased with coding sequence length (Fig 1C), consistent with longer genes providing more opportunities for single-nucleotide substitutions that could introduce premature termination codons. However, coding sequence length alone does not fully determine the number of possible stop-gain variants. Only 18 out of 61 sense codons can be converted into a stop codon by a single-nucleotide substitution (Fig 1B), and we refer to these as “stopogenic codons” following previous literature [30]. In a multivariable regression, both coding sequence length and stopogenic codon count were significant predictors of the number of possible stop-gain pLoF variants (p-value<2×10^-16^ and p-value=8.6×10^-3^, respectively). In other words, conditional on coding sequence length, genes containing more stopogenic codons have more potential stop-gain variants, suggesting that codon composition contributes to variation in pLoF mutational opportunity (Fig 1C).

**Fig 1.**
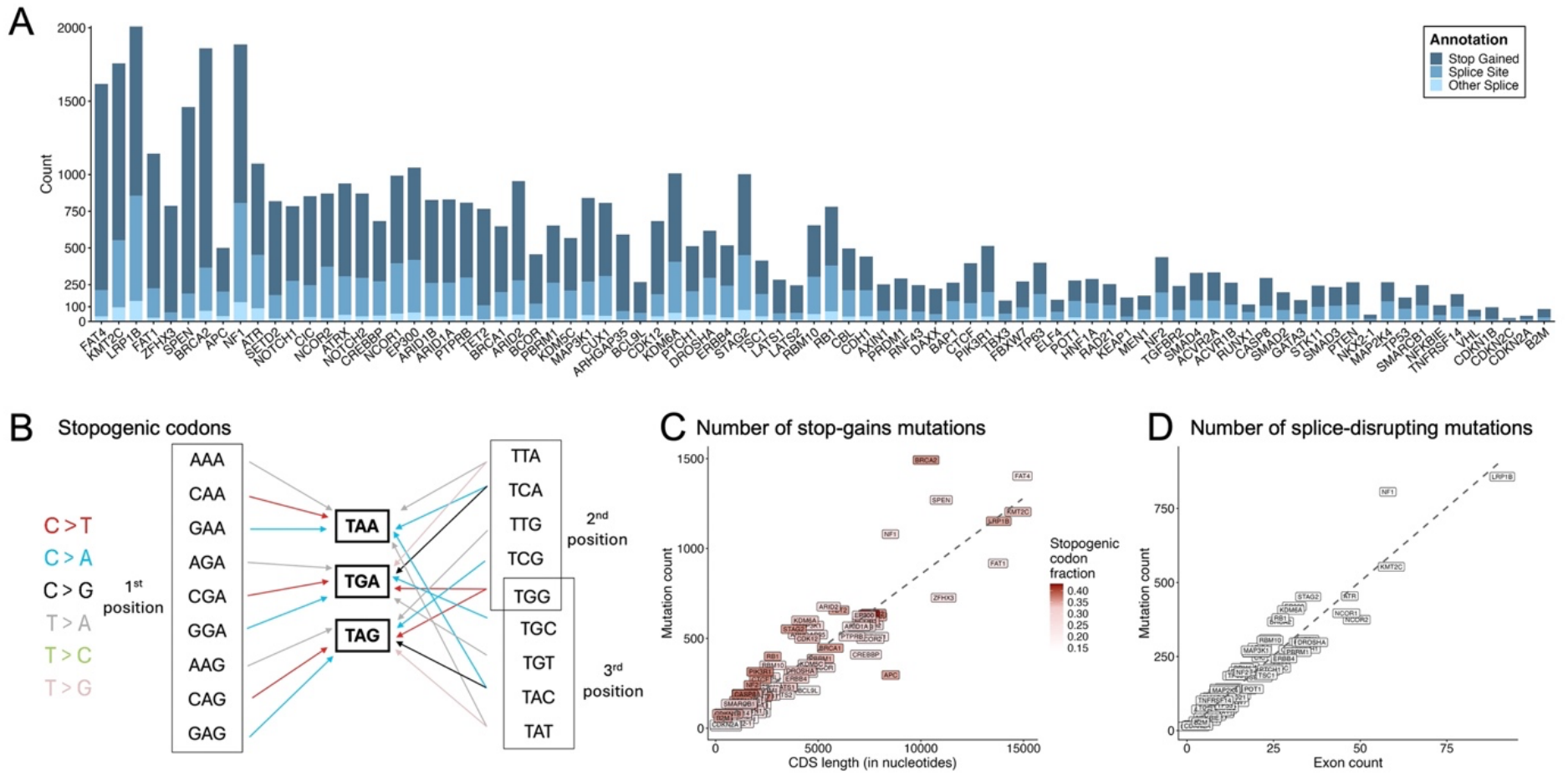
Codon composition and gene structure shape the opportunity for pLoF mutations in tumor suppressor genes. **A.** Counts of all possible high-confidence predicted loss-of-function (pLoF) single-nucleotide variants (SNVs) in 84 tumor suppressor genes, annotated using Ensembl VEP with its LOFTEE plugin. **B.** The 18 stopogenic codons that can be converted to stop codons by a single-nucleotide substitution, grouped by the position of the stop-generating substitution within the codon. TGG can generate a stop codon through substitutions at either the second or third position in the codon. Arrows are colored by single base substitution class. **C.** Possible pLoF stop-gain variant counts increase with coding sequence (CDS) length (x-axis; β = 0.083, *p* < 2 × 10⁻¹⁶) and stopogenic codon fraction (point color; β = 780.6, p = 0.0086) in a multivariable linear regression. **D.** Possible pLoF splice-disrupting variant counts, including splice-site and other splice-disrupting variants, increase with exon count (x-axis; β = 10.02, *p* < 2 × 10⁻¹⁶).

On the other hand, the number of variants that disrupt splice sites scaled significantly with exon count, consistent with each exon introducing additional splice donor and acceptor sites susceptible to mutation (Fig 1D). Together, these findings support the reliability of the computational framework used to annotate pLoF variants in tumor suppressor genes, demonstrating concordance with expected mutational opportunities based on predictable features of gene structure.

### Unequal contributions of trinucleotide mutation types to pLoF variants

Across the 84 analyzed tumor suppressor genes, we categorized all possible pLoF variants by their corresponding 96-channel trinucleotide mutation type based on the substitution type and flanking sequences in GRCh38 reference genome. Stop-gain mutations exhibited marked concentration by mutation class, with only 22 distinct trinucleotide mutation types accounting for 80% of all possible stop-gain events across the 84 genes (Fig 2A). C>A and C>T substitutions contributed disproportionately to the generation of stop-gain pLoF mutations, whereas other substitution classes, such as T>G and C>G, made comparatively minor contributions (Fig 2B). This reflects the structure of the genetic code: among the 23 possible single-nucleotide substitutions that convert sense codons to stop codons, seven are C>A substitutions and five are C>T substitutions (Fig 1B).

**Fig 2.**
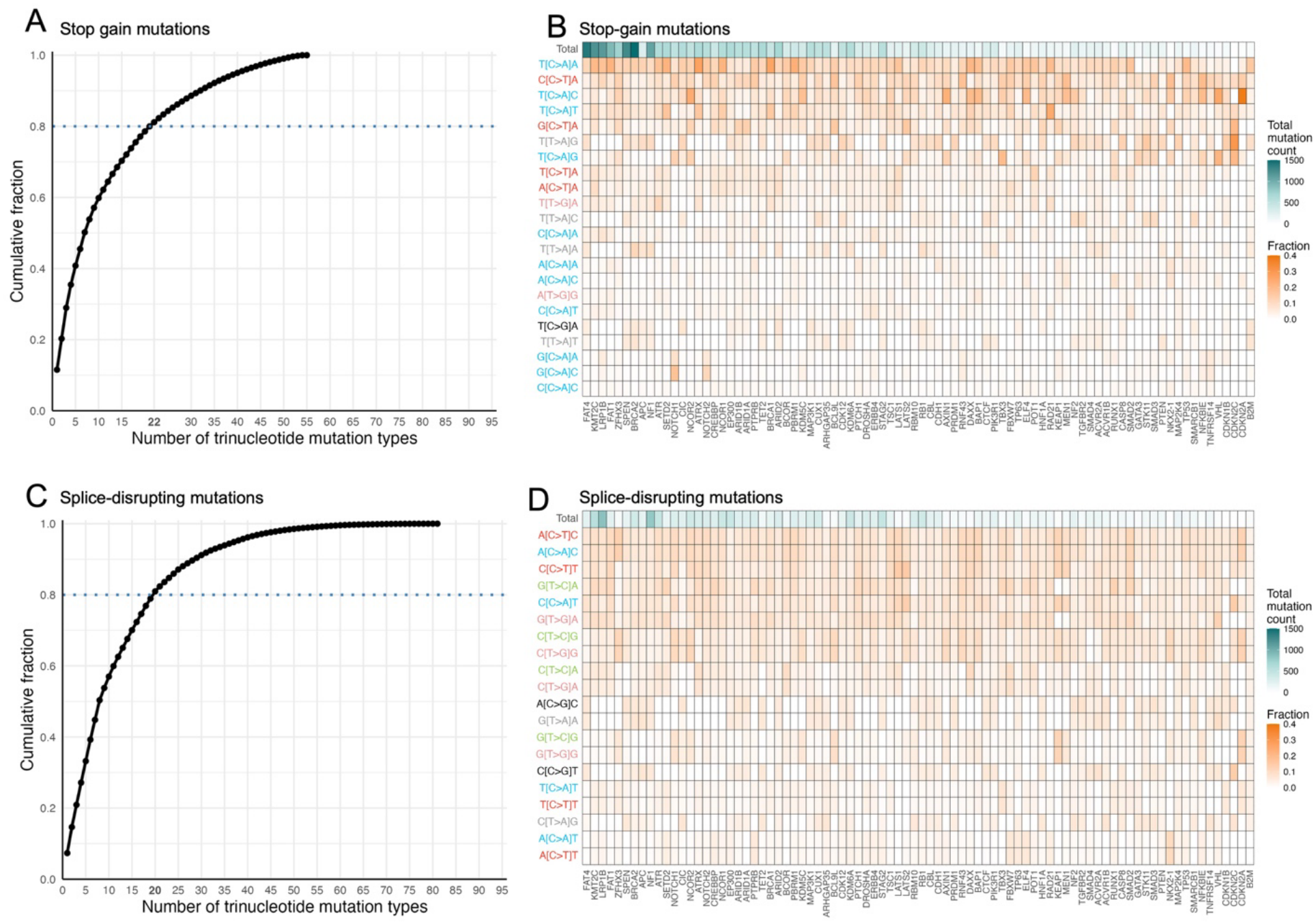
A limited set of trinucleotide mutation types accounts for most possible stop-gain and splice-disrupting pLoF variants. **A.** Cumulative contribution of trinucleotide mutation types to possible stop-gain variants across 84 tumor suppressor genes. For each gene, we calculated the fraction of possible stop-gain pLoF variants attributable to each mutation type, then ranked mutation types by their mean fraction across genes. The dashed blue line marks 80% cumulative contribution, reached by the top 22 trinucleotide mutation types. **B.** Contribution of each of the top 22 trinucleotide mutation types to the total number of possible stop-gain pLoF variants in each of the 84 tumor suppressor genes. The top row shows the total count per gene. **C.** Cumulative contribution of trinucleotide mutation types to possible splice-disrupting pLoF variants, including splice-site and other splice-disrupting pLoF variants, calculated as in (A). The top 20 mutation types reach 80% cumulative contribution. **D.** Contribution of the top 20 trinucleotide mutation types to the total number of possible splice-disrupting pLoF variants in each tumor suppressor gene, visualized in a manner similar to panel (B).

The contribution of mutation types also varied by codon position. Most (60%) potential stop-gain substitutions occurred at the first nucleotide of the codon (S3 Fig), consistent with the fact that nine of the 23 possible sense-to-stop codon substitutions affect this position (Fig 1B). This enrichment is also consistent with the first codon position being a major determinant of amino acid identity [31]. Overall, the unequal contribution of mutation types to stop-gain pLoF variants is largely explained by the structure of the genetic code, which favors specific single nucleotide substitution classes and codon positions in the generation of stop-gain variants.

Potential splice-disrupting pLoF variants were also concentrated among a limited number of trinucleotide mutation types, with 20 types accounting for 80% of all possible events across the 84 genes (Fig 2C). In contrast to stop-gain variants, however, no single-nucleotide substitution class dominated splice-disrupting pLoF variants (Fig 2D). Collectively, these results demonstrate that the two classes of pLoF variants exhibit distinct biases across trinucleotide mutation types: stop-gain pLoF mutations are preferentially generated by C>A and C>T substitutions and by changes at the first codon position, whereas splice site-disrupting pLoF variants receive more balanced contributions from different substitution classes.

### Mutational signatures differ in their propensity to generate stop-gain driver mutations

We next asked whether COSMIC single base substitution (SBS) signatures differ in their propensity to generate stop-gain pLoF mutations in tumor suppressor genes. For each gene-signature pair, we defined “stop-gain susceptibility” for the gene (or “stop-gain propensity” for the mutational signature) as the probability that a random mutation in the coding sequence, generated according to the signature’s trinucleotide mutation profile, would produce a stop-gain pLoF variant. We calculated this probability by combining the trinucleotide mutation profile of the signature with the stop-gain pLoF opportunities in the gene (see Methods).

This analysis revealed substantial differences among signatures in their propensity to generate stop-gain pLoF mutations (Fig 3, left). SBS10d, SBS10a, and SBS36 had the highest average stop-gain propensities, indicating that a mutation produced by these processes has a relatively higher predicted probability to introduce a premature stop codon in a tumor suppressor gene. These signature-specific differences were broadly consistent across the 84 analyzed genes, although the absolute propensity varied among genes because of differences in their sequence composition (S4 Fig).

**Fig 3.**
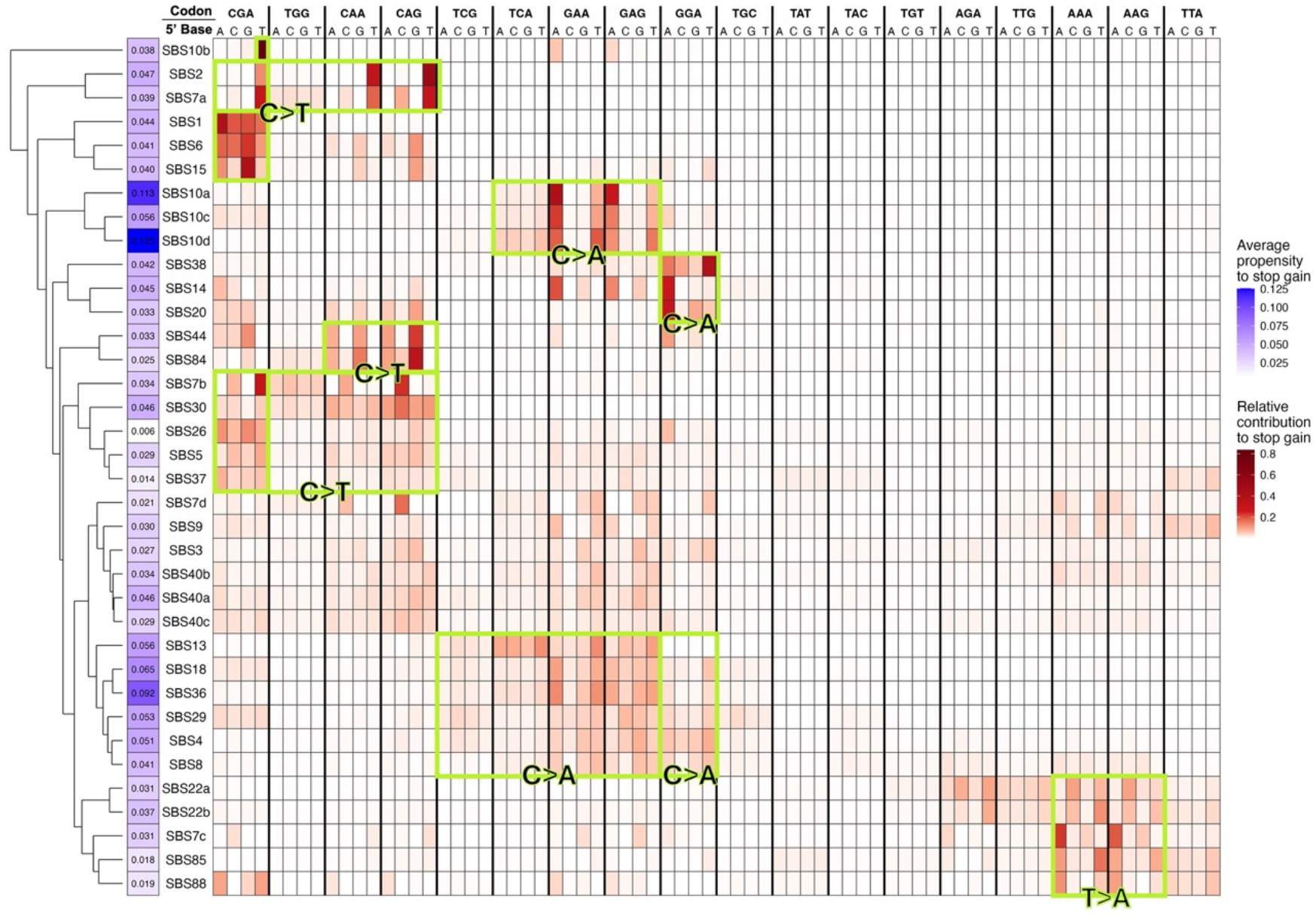
Mutational signatures differ in stop-gain propensity and in their dominant stopogenic sequence contexts. The leftmost column shows the average stop-gain propensity of selected COSMIC SBS mutational signatures across 84 tumor suppressor genes. Stop-gain propensity of a signature is defined as the probability that a mutation generated by the signature within a gene’s coding sequence is a stop-gain pLoF variant. The right heatmap shows the relative contribution of each stopogenic 4-mer context to each signature’s stop-gain propensity, with contributions summing to one per signature. Each 4-mer comprises one of the 18 stopogenic codons and its immediately upstream nucleotide in transcript orientation. Rows represent SBS signatures, hierarchically clustered by their contribution profiles across the 72 stopogenic 4-mers. Columns represent 72 stopogenic 4-mers, grouped by the corresponding codon, with the four possible 5′ flanking bases listed below each codon label. Green outlines highlight 4-mers that contribute strongly to groups of signatures, with labels indicating the stop-gain-generating substitution class.

To determine the sequence features underlying these differences, we partitioned the stop-gain propensity of each signature according to the 18 stopogenic codons (Fig 3, right). Based on their relative contributions to stop-gain propensity across mutational signatures, the 18 stopogenic codons could be broadly classified into four groups, characterized by their dominant stop-gain-generating substitutions. These are: (1) CpG>TpG mutations at CGA, (2) C>T mutations at TGG, CAA, and CAG, (3) C>A mutations at GAA, GAG, TCA, and TCG, and (4) predominantly T>A, with contributions from other substitution classes, at the remaining codons.

To further resolve the sequence contexts underlying these signature-specific differences in stop-gain propensity, we extended our analysis from stopogenic codons to stopogenic 4-mer contexts, defined as each stopogenic codon and its immediately upstream nucleotide. Because most possible stop-gain substitutions occur at the first codon position (S3 Fig), the upstream nucleotide often forms part of the trinucleotide context used to define mutational signature profiles.

We observed substantial variation among signatures in the stopogenic 4-mer contexts contributing to their overall stop-gain propensity. For example, the stop-gain propensity of SBS10a, SBS10c, and SBS10d was driven largely by C>A substitutions within the A-GAA, T-GAA, A-GAG, and T-GAG contexts (Fig 3). Hierarchical clustering of mutational signatures according to the relative contributions of individual stopogenic 4-mer contexts revealed several distinct groups (Fig 3, right). These groups were distinguished primarily by stopogenic 4-mer contexts in which C>A, C>T, or T>A substitutions can generate a stop codon. For example, one distinct cluster contained only SBS10b, a signature associated with mutations in the *POLE* exonuclease domain [6], and it was characterized by a strong contribution from C>T substitutions in the T-CGA stopogenic 4-mer context (Fig 3). Another cluster, comprising SBS1, SBS6, and SBS15, was characterized more broadly by C>T substitutions at CGA codons with any upstream nucleotide (Fig 3). A third cluster, comprising SBS20, SBS14, and SBS38, was distinguished by a high contribution from C>A substitutions at the GGA codon (Fig 3).

Overall, these results show that a signature’s tendency to generate stop-gain mutations depends on both its substitution spectrum and how that spectrum aligns with the specific stopogenic codon contexts. As a result, different mutational processes generate stop-gain mutations at different rates and through different sets of stopogenic codons.

### Mutational signatures differ in their propensity to generate splice-disrupting driver mutations

The propensity to generate splice-disrupting pLoF mutations also varied across mutational signatures, with SBS14 and SBS26 showing the highest splice-disrupting propensity overall (S5 Fig). For most SBS signatures, a random mutation was more likely to produce a stop-gain pLoF mutation than a splice-disrupting pLoF mutation (S6 Fig), except for SBS26, SBS37, and SBS85 showing the opposite pattern. This tendency of most SBS signatures to favor premature stop codon generation over splice disruption is likely attributable, in part, to the more restricted sequence space available for splice-site mutations, which account for the majority of splice-disrupting pLoF variants (Figs 1A and S2). More specifically, the canonical splice donor (GT) and acceptor (AG) dinucleotides [32] can be disrupted by a relatively limited set of single-nucleotide substitutions, compared with the 23 possible single-nucleotide substitutions that convert one of the 18 stopogenic codons into a stop codon (Fig 1B).

Interestingly, we noticed more inter-gene variation in splice-disrupting susceptibility than in stop-gain susceptibility (S5 and S6 Figs). Some genes, such as *STAG2* and *RB1*, showed consistently high splice-disrupting susceptibility across signatures, whereas other genes, such as *FAT4* and *FAT1,* showed consistently little to no susceptibility (S5 Fig). As expected, much of this variation is explained by exon density, defined as the ratio of exon count to CDS length (R^2^=0.82, p=1.1×10^-32^; S7 Fig). In other words, genes with more exons per unit of coding sequence contain more splice junctions and therefore more opportunities for a random coding mutation to generate a splice-disrupting pLoF variant.

To further investigate the splice-site sequence contexts underlying variation in splice-disrupting propensity across signatures, we stratified splice sites by their 4-mer context comprising the core splice-site dinucleotide and its immediately flanking nucleotides (see Methods). This 4-mer representation captures trinucleotide mutation contexts centered on either the first or second nucleotide of the core splice-site dinucleotide. We observed considerable variation across signatures; while the splice-site propensity of some signatures was driven entirely by splice donor sites (SBS1) or almost entirely by splice acceptor sites (SBS2, SBS13, and SBS10a), most signatures show more balanced contributions from donor and acceptor sites (S8 Fig). Overall, SBS signatures formed six major clusters upon hierarchal clustering based on the contributions of different splice-site 4-mer contexts. Individual clusters were distinguished by contributions from donor G<u>GT</u>A; donor C<u>GT</u>A and C<u>GT</u>G; acceptor A<u>AG</u>A, C<u>AG</u>A, and T<u>AG</u>A; or acceptor C<u>AG</u>G and T<u>AG</u>G (S8 Fig).

### *POLE*-mutant tumors are enriched for stop-gain mutations in tumor suppressor genes in sequence contexts favored by SBS10a and SBS10b

Within a given tumor suppressor gene and cancer type, stop-gain mutations that cause comparable loss of gene function are expected to confer similar selective advantages. Thus, enrichment of stop-gain mutations in the predicted preferred sequence contexts would support a role for signature-specific biases in mutation supply rather than differences in selection. To test this prediction using empirical cancer mutation data, we assessed whether, within tumor suppressor genes in a given cancer type, tumors with higher activity of a given signature exhibited greater enrichment of stop-gain pLoF mutations in sequence contexts preferred by that signature.

We first focused on SBS10a and SBS10b, two signatures associated with *POLE* exonuclease domain mutations [6] and highly concentrated activity for one trinucleotide mutation type (Figs 4A and 4C). Using backward elimination stepwise regression on the stopogenic 4-mer contexts implicated in Figure 3, we identified A-GAA and A-GAG as the primary contexts that explained variation in stop-gain susceptibility under SBS10a across the 84 tumor suppressor genes, and T-CGA for variation under SBS10b (see Methods). Genes with higher proportions of the identified stopogenic contexts were more susceptible to stop-gain pLoF mutations under the corresponding signature (S9 Fig). These results are consistent with the sequence preferences of the two signatures and the codon table. SBS10a is dominated by T[C>A]T mutations, which can convert GAA and GAG glutamic acid codons into the TAA and TAG stop codons, respectively (Fig 4A). Likewise, SBS10b is dominated by T[C>T]G mutations, which can convert the CGA arginine codon into the TGA stop codon (Fig 4C).

**Fig 4.**
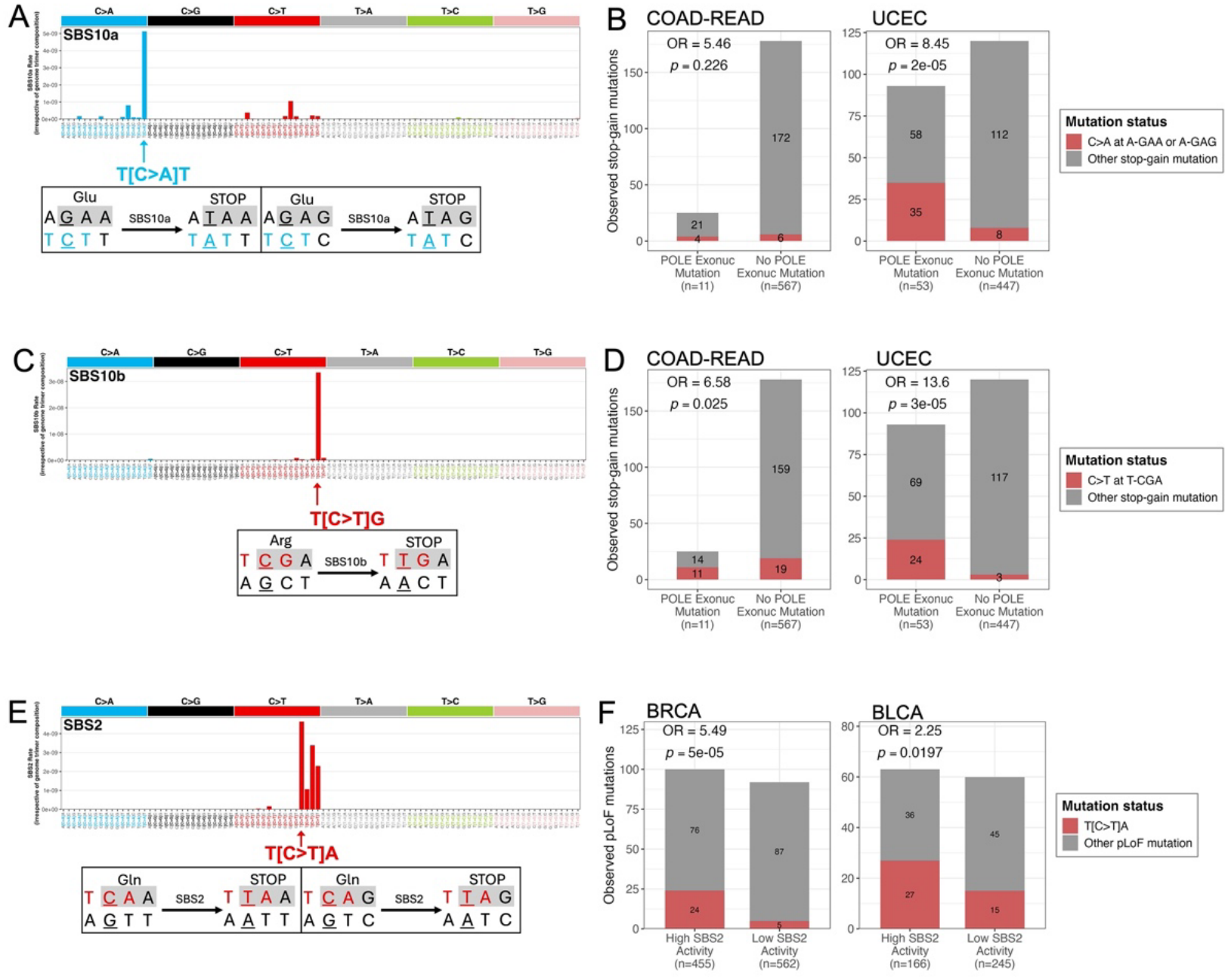
Loss-of-function mutations are enriched in sequence contexts favored by mutational signatures in tumors exhibiting the corresponding mutational processes. **A.** The context-adjusted mutation profile of SBS10a is dominated by T[C>A]T. On the coding strand (bottom), the corresponding G>T substitutions in A-GAA and A-GAG convert glutamic acid codons GAA and GAG to stop codons TAA and TAG, respectively. **B.** Observed stop-gain pLoF mutations in tumor suppressor genes in TCGA COAD-READ (left) and UCEC (right), stratified by *POLE* exonuclease-domain mutation status. Ten tumor suppressor genes were analyzed for COAD-READ (*ACVR2A*, *APC*, *BCL9L*, *EP300*, *FBXW7*, *PIK3R1*, *SMAD2*, *SMAD3*, *SMAD4*, *TP53*) and six for UCEC (*ARHGAP35*, *ATR*, *CTCF*, *CUX1*, *PTEN*, *ZFHX3*). **C.** As in panel A, but for SBS10b, whose stopogenic propensity is dominated by T[C>T]G mutations, which converts the arginine codon CGA to TGA. **D.** As in panel B, but highlighting SBS10b-preferred stop-gain mutations in the T-CGA context. **E.** As in panel A, but for SBS2, whose stopogenic propensity is dominated by C>T mutations in TCN contexts. The SBS2-specific hotspot mutation T[C>T]A converts glutamine codons CAA and CAG to TAA and TAG, respectively. **F.** Observed pLoF mutations in BRCA and BLCA, stratified by SBS2 activity, with the SBS2-specific hotspot T[C>T]A highlighted. Fifteen tumor suppressor genes were analyzed for BRCA (*ARID1A*, *BAP1*, *BRCA2*, *CASP8*, *CDH1*, *CDKN1B*, *CTCF*, *GATA3*, *MAP2K4*, *MAP3K1*, *NCOR1*, *NOTCH1*, *RB1*, *TBX3*, *TP53*) and six for BLCA (*KDM6A*, *LRP1B*, *NOTCH1*, *STAG2*, *TP53*, *TSC1*). Enrichment p-values in panels B, D, and F were assessed using one-sided sample-level permutation tests (see Methods).

We then used *POLE* exonuclease domain mutations as a proxy for SBS10a and SBS10b activity [6] in TCGA colorectal adenocarcinoma (COAD-READ) and uterine endometrial carcinoma (UCEC). *POLE* exonuclease domain mutations were present in 11 COAD-READ and 53 UCEC tumors. As expected [15, 16], these tumors had substantially higher mutation burdens than tumors lacking *POLE* exonuclease-domain mutations (S10 Fig). Among observed stop-gain mutations in the six high-confidence UCEC tumor suppressor genes, *POLE*-mutant tumors were significantly enriched for C>A mutations at the A-GAA and A-GAG stopogenic 4-mer contexts preferred by SBS10a (Fig 4B; OR=8.45, permutation *p*-value=2×10^−5^; see Methods). A similar trend was observed in COAD-READ, although the enrichment did not reach significance (OR=5.46, *p*=0.226), possibly due to the lower number of *POLE*-mutant samples in this cancer type. To assess whether the pooled tumor suppressor gene enrichment was recapitulated at the level of individual genes, we also performed gene-level tests. Although most gene-level analyses were limited by the small number of observed stop-gain mutations, significant enrichment was detected for *PTEN* and *ZFHX3* in UCEC (OR=15, *p*=3.0×10^−4^ and OR=26.1, *p*=2.4×10^−4^, respectively), and no individual gene-level analysis showed significant enrichment in the opposite direction (S11 and S12 Figs).

SBS10b showed an even more consistent pattern in the pooled analysis across all cancer-type-specific tumor suppressor genes. C>T stop-gain mutations in the T-CGA 4-mer context were significantly enriched in *POLE*-mutant tumors in both COAD-READ (OR=6.58, *p*=0.025) and UCEC (OR=13.6, *p*=3×10^−5^; Fig. 4F). To distinguish SBS10b-specific enrichment from a broader enrichment of C>T stop-gain mutations at CGA codons, which are also targeted by other signatures such as SBS1 [2, 3], we examined C>T mutations in the alternative CGA 4-mer contexts A-CGA, C-CGA, and G-CGA. None showed significant enrichment in *POLE*-mutant tumors in either cancer type (S13 and S14 Figs), supporting the specificity of the association to the T-CGA context favored by SBS10b. Echoing this observed enrichment across the pooled tumor suppressor genes, several gene-level tests showed the same SBS10b-specific enrichment, including *EP300*, *PIK3R1*, and *TP53* in COAD-READ (OR=21, *p*=0.018; OR=13, *p*=0.0013; and OR=9.3, *p*=0.011, respectively; S15 Fig), and *ARHGAP35* and *CUX1* in UCEC (OR=11.4, *p*=0.012 and OR=7, p=0.023, respectively; S16 Fig. No individual gene showed significant enrichment in the opposite direction.

Because *POLE* exonuclease domain mutation status is an imperfect proxy for SBS10a and SBS10b activity [33, 34], we repeated the enrichment analyses using mutational signature activities estimated by SigNet [35]. Within each cancer type, tumors were stratified into high- and low-SBS10a/SBS10b activity groups using a threshold of combined activity of 0.3 (S17A and S17D Figs). UCEC tumors with high combined activity were significantly enriched for C>A stop-gain mutations in the SBS10a-preferred A-GAA and A-GAG contexts (OR=10.8, *p*=1.1×10⁻⁴; S17E Fig) and C>T stop-gain mutations in the SBS10b-preferred T-CGA context (OR=5.41, *p*=0.0113; S17F Fig). Similar but non-significant enrichment trends were observed in COAD-READ (SBS10a: OR=7.22, *p*=0.104; SBS10b: OR=5.63, *p*=0.0718; S17B and 17BC Figs). These results further support the association between SBS10a and SBS10b activity and stop-gain mutations in their respective preferred sequence contexts, particularly in UCEC.

Together, these findings show that *POLE*-mutant tumors more frequently acquire stop-gains in tumor suppressor genes in the stopogenic codon contexts preferred by SBS10a and SBS10b. Although the order of mutation events is ambiguous, the most likely scenario is that early mutations impaired the error-correcting activity of DNA polymerase epsilon during replication, which in turn caused more mutations with particular enrichments at certain sequence contexts, some of which hit additional cancer driver genes, eventually leading to tumor. The specific enrichment of certain cancer driver mutations in *POLE*-mutant tumors exemplify the notion that mutational processes shape the supply of tumor driver mutations.

### Evidence for additional signature-specific pLoF mutation hotspots

We next identified candidate signature-specific pLoF mutation hotspots for additional gene-signature pairs across cancer types and sought for evidence in PCAWG and TCGA datasets. We defined these candidate hotspots as trinucleotide mutation types with disproportionately high pLoF mutational opportunities under a given SBS signature (or group of highly similar signatures) relative to other signatures active in the same cancer type (S18 Fig; S4 Table; see Methods).

This approach recovered the SBS10a- and SBS10b-associated patterns described above, identifying T[C>A]T and T[C>T]G as candidate SBS10a- and SBS10b-specific pLoF mutation hotspots, respectively, in most tumor suppressor genes in COAD-READ and UCEC (S19 and S20 Figs). Because SBS10a was grouped with SBS36 and SBS56 based on their similar mutational profiles (S18 Fig; S4 Table), we first tested whether pLoF mutations at the T[C>A]T hotspot were enriched in tumors with detectable combined SBS10a/SBS36/SBS56 activity. Pooling pLoF mutations across tumor suppressor genes, we observed significant enrichment in both COAD-READ (OR=5.44, permutation *p*=0.0377) and UCEC (OR=9.55, *p*=1×10^-5^; S21 and S22 Figs). Testing each signature individually revealed significant enrichment only for SBS10a in both COAD-READ (OR=6.03, *p*=0.0329) and UCEC (OR=9.76, *p* =1×10^-5^) with neither SBS36 nor SBS56 showing significant enrichment in either cancer type (S21 and S22 Figs). Similarly, pLoF mutations at the SBS10b-associated T[C>T]G hotspot were significantly enriched in tumors with detectable SBS10b activity in both COAD-READ (OR=4.40, *p*=0.00584) and UCEC (OR=9.76, *p*=4×10^-5^; S21 and S22 Figs).

In the PCAWG colorectal adenocarcinoma cohort, we similarly identified candidate SBS10a- and SBS10b-specific pLoF hotspots in most tumor suppressor genes (S23 Fig). Because most tumors of this type had no detectable activity of either signature (S24A Fig; see Methods), we pooled stop-gain mutations across tumor suppressor genes and compared their profiles between tumors with detectable activity of at least one of the two signatures versus those with neither. Stop-gain mutations at the SBS10a-associated T[C>A]T and SBS10b-associated T[C>T]G hotspots were significantly enriched in tumors with detectable signature activity (OR=5.25, *p*=0.048; S24B Fig). Neither signature was detected in the PCAWG uterine adenocarcinoma cohort, precluding the same comparison.

Beyond *POLE*-related mutational signatures, we also found evidence for T[C>T]A as a candidate SBS2-specific pLoF hotspot in tumor suppressor genes in TCGA breast invasive carcinoma (BRCA) and bladder urothelial carcinoma (BLCA) (Figs 4E, S25, and S26). Pooling pLoF mutations across tumor suppressor genes (S27 Fig; see Methods), we found significant enrichment of T[C>T]A pLoF mutations in tumors with high SBS2 activity in both BRCA (OR=5.49, *p*=5×10^-5^) and BLCA (OR=2.25, *p*=0.0197; Fig 4F). Previous studies have linked SBS2 to certain recurrent driver mutations in oncogenes *PIK3CA* and *ERBB2*, including T[C>T]A mutations in *PIK3CA* in both breast and bladder cancers [13, 14]. Our results extend these observations to pLoF mutations across multiple tumor suppressor genes.

In BRCA, we also found evidence supporting G[T>C]A as a candidate pLoF hotspot associated with SBS12, SBS26, and SBS37, which have similar mutation profiles (S25 Fig). Among pLoF mutations in tumor suppressor genes, G[T>C]A was significantly enriched in BRCA tumors with detectable combined activity of these signatures relative to tumors with no detectable activity (OR=59.7, *p*=1.4×10^-4^; S28 Fig). We detected no significant enrichment at other signature-specific pLoF hotspots, despite identifying numerous candidates (S5 and S6 Tables).

## Discussion

The sequence of a tumor suppressor gene determines which substitutions can cause loss-of-function (LoF), and the mutational processes active in a tumor influence how often those substitutions arise. Because of the structure of the genetic code, some substitutions, particularly C>A and C>T, are more likely than others to introduce premature stop codons. Weighting predicted LoF (pLoF) mutation opportunities by the sequence context preferences of mutational signatures reveals substantial differences among signatures in both their propensity to generate pLoF mutations and the specific mutation types they preferentially produce. We observed enrichment of stop-gain mutations in the predicted sequence contexts in *POLE*-mutant colorectal and endometrial tumors. Extending this approach to other mutational processes identified many additional candidate signature-specific pLoF hotspots, several of which were enriched in tumors with the corresponding signatures active. Together, these results support a role for biased mutation supply in shaping patterns of tumor suppressor inactivation.

Our framework for estimating the propensity of mutational signatures to generate pLoF mutations and identifying signature-specific pLoF hotspots has several limitations in both scope and accuracy. First, we considered only single-nucleotide substitutions predicted to cause LoF in canonical transcripts of tumor suppressor genes, leaving out other routes to gene inactivation, including indels, structural variants, and epigenetic silencing [36]. Even among single-nucleotide substitutions, identification of LoF mutations remains far from perfect. For most genes, computational LoF annotations lack experimental validation and may fail to capture all true LoF variants, fail to distinguish complete from partial LoF or misclassify variants that retain gene function [22, 37–39]. Annotation based on canonical transcripts can also miss LoF effects specific to alternative or tissue-specific transcripts [40]. A separate source of inaccuracy is how often each substitution arises. For a given mutational signature, the 96-channel mutation model assigns the same relative mutation rate to substitutions in the same trinucleotide context, overlooking variation due to longer sequence contexts, strand asymmetry, and other genomic features that influence mutation rate [41–45]. Nonetheless, our framework provides a first approximation of the LoF mutation supply expected under different mutational signatures.

This focus on baseline mutation supply complements previous work showing that mutational processes differ in their contributions to observed stop-gain mutations in cancer, partly because of their distinct sequence-context preferences. In over 12,000 cancer genomes, Adler et al. found that observed stop-gain mutations across all protein-coding genes, regardless of driver status, were strongly enriched for signatures associated with tobacco smoking (SBS4), APOBEC activity (SBS13), and reactive oxygen species (SBS18 and SBS36), consistent with these signatures’ preferences for sequence contexts in which substitutions can create stop codons [7]. Here, rather than asking which signatures contribute disproportionately to observed stop-gain mutations, we asked which signatures are the most likely to generate stop-gain mutations at equal mutation burden and whether these propensities vary across genes. We found that SBS10a, SBS10d, and SBS36 have the highest stop-gain propensities across most tumor suppressor genes, although these signatures are active in only a subset of tumors within particular cancer types. The limited prevalence of SBS10a and SBS10d may explain why they were not among the most prominent stop-gain-associated signatures highlighted by Adler et al. [7].

Intriguingly, SBS10a and SBS10d are associated with mutations in *POLE* and *POLD1*, respectively [6], and SBS36 is associated with biallelic mutations in *MUTYH* [46]. These results thus suggest that genetic defects in these DNA replication and repair genes can increase the supply of stop-gain mutations both by increasing the overall mutation rate and by shifting the mutation spectrum towards substitutions more likely to introduce premature stop codons. This predicted shift in mutation spectrum is consistent with previous findings in *POLE*-mutant tumors: Castro-Giner et al. reported elevated nonsynonymous-to-synonymous mutation ratios in *POLE*-mutant colorectal and endometrial tumors [47]. Also consistent with this prediction, Martincorena et al. showed that the excess of missense and nonsense substitutions in *POLE*-mutant hypermutated tumors can be largely explained by the sequence-context biases of *POLE*-associated mutagenesis under neutrality [48].

*POLE*-associated mutational signatures also illustrate how context-dependent mutagenesis can give rise to specific pLoF hotspots. We predicted that SBS10a preferentially generates stop-gain mutations in the 4-mer contexts A-GAA and A-GAG (Figs 3, 4A) and observed significant enrichment of these mutations in *POLE*-mutant endometrial tumors (Fig 4B). Similarly, for SBS10b, we predicted enrichment of stop-gains in T-CGA (Figs 3, 4C) and observed it in *POLE*-mutant endometrial and colorectal tumors (Fig 4D). Because stop-gain mutations causing comparable LoF effects within the same tumor suppressor gene and cancer type are expected to confer similar selective advantages, these enrichments support a role for biased mutation supply in shaping recurrent driver mutations. These observations align with previous studies showing that *POLE*-associated mutagenesis favors recurrent driver mutations in certain genes [14, 18, 49] and point to potential stop-gain hotspots in these sequence contexts in other tumor suppressor genes. Notably, a shared feature of the three 4-mer sequence contexts is that a premature stop codon is created by a substitution at the first base of a sense codon, with the likelihood of that substitution depending on the immediately upstream base. These examples illustrate why a gene’s 4-mer composition can be more informative than its codon composition for predicting susceptibility to stop-gain mutations under certain mutational processes (Fig 3).

The observed associations between *POLE* mutation status and enrichment of stop-gain mutations in specific sequence contexts support our mutation supply hypothesis, but several caveats leave room for alternative interpretations. First, *POLE* exonuclease-domain mutation status is an imperfect proxy for SBS10a and SBS10b activity, because some variants in the exonuclease domain do not produce the characteristic mutator phenotype [16]. In addition, the *POLE*-associated mutational spectra can vary depending on whether the mismatch repair pathway is also defective [33]. Our analyses using SigNet estimates of SBS10a and SBS10b activities [35] provided additional support for these associations, yet the activity estimates remain uncertain, particularly for tumors with low mutation burdens profiled only by whole-exome sequencing. Second, we could not determine whether *POLE*-associated mutagenesis was already active when the observed stop-gain mutations in other tumor suppressor genes arose, limiting our ability to attribute those pLoF mutations to *POLE*-associated mutagenesis. Reconstructing the timing of signature activity along tumor phylogenies could help test whether stop-gain mutations in the predicted contexts preferentially arise after *POLE-*associated mutagenesis begins.

Beyond *POLE*-associated mutagenesis, we used coding sequences and mutational signature profiles to predict signature-specific pLoF hotspots systematically, then tested those predictions in tumor sequencing data. Among the many candidate signatures-specific pLoF hotspots identified by our analysis (S5 and S6 Tables), only a few showed significant enrichments. This may reflect biological variation in mutability and somatic selection as well as limited statistical power. Site-specific mutation rates may deviate from predictions from the 96-channel mutation model because of longer sequence contexts or other local genomic features [41–44]. The selective advantage of a given LoF mutation may also depend on genetic background [50], sex [51], or environmental exposures [52]. The number of pLoF mutations in high-confidence tumor suppressor genes per cancer type is relatively low, ranging from 0 to 71 in PCAWG and from 0 to 259 in TCGA. The rarity of individual pLoF mutations, together with the limited number of tumors exhibiting activity of certain signatures, precluded robust enrichment testing for most of the remaining candidate hotspots. These hypothesis-generating hotspot predictions warrant further investigation in larger whole-genome sequencing cohorts, which could help detect enrichments missed in the current study and to distinguish true hotspots from false predictions. If validated, such signature-specific hotspots could help prioritize sites for targeted monitoring in individuals with inherited genetic defects or environmental exposures linked to specific mutational processes.

## Materials and Methods

### Curation of high confidence tumor suppressor genes

To curate putative tumor suppressor genes, we relied on four compendia of cancer driver genes. COSMIC’s Cancer Gene Census (CGC) was manually curated from the literature and includes genes with clear experimental evidence of promoting oncogenic hallmarks and elevated somatic mutation frequency in cancer [25]. Within the CGC, a tumor suppressor gene is defined as a gene that harbors loss-of-function (LoF) mutations in tumors and whose wild-type product has been experimentally demonstrated to have cancer-suppressive activity. The second compendium, reported by Bailey et al., includes 299 cancer driver genes identified from TCGA data using 26 computational tools followed by experimental validation [27]. These tools analyzed somatic mutation data and considered features including mutational clustering, mutation frequency, evolutionary conservation, predicted functional impact, mutational position within the protein’s 3D structure, and gene network membership. Similarly, Martinez-Jimenez et al. compiled 568 cancer driver genes using seven computational tools as part of the IntOGen pipeline, which was applied to somatic mutation data from 28,076 samples spanning 66 tumor types across 221 cohorts [26]. In this framework, driver genes were identified based on evidence of positive selection, as indicated by mutation frequencies higher than expected given the background rate, linear or 3D mutation clustering, and elevated frequencies of functionally impactful mutations. Finally, Kinnersley et al. analyzed whole-genome sequencing (WGS) data from 10,478 patients across 35 cancer types as part of the UK 100,000 Genomes Project [28]. Using the same IntOGen computational pipeline as Martinez-Jimenez et al. developed, they identified 330 candidate cancer driver genes. Cancer type nomenclature was standardized across the four compendia, as described in Supplementary File 1.

We integrated these four cancer driver gene compendia to identify high-confidence tumor suppressor genes for each tumor type by requiring concordant evidence across sources and excluding genes with contradicting classifications. Tier One putative cancer-type-specific tumor suppressor genes were defined as those classified as tumor suppressor genes in the CGC and supported by at least one of the other three compendia in the same cancer type, with no contradictory classification in any source. Because the four compendia used different classification schemes, we defined source-specific criteria for evidence supporting a tumor-suppressor role. In the CGC, a gene’s role in a cancer type was required to be listed as “TSG,” “TSG, fusion,” “oncogene, TSG, fusion,” or “oncogene, TSG”; in Bailey et al., the predicted role had to be “possible tsg” or “tsg”; and in Martinez-Jimenez et al. and Kinnersley et al, the classification had to be “LoF.” Genes classified as oncogenes or assigned ambiguous role in any compendium were excluded.

In the CGC compendium, TP53 and CDKN2A were annotated with a limited set of specific tumor types followed by the ambiguous designation “multiple other tumor types.” To address this, we manually added additional cancer types for these two genes to our working CGC dataset following a literature review. The additional cancer types in which TP53 was determined to act as a tumor suppressor gene were BLCA [53–56], STAD [57, 58], ESCA [59–61], HNSC [62, 63], LIHC [64–66], OVT [67, 68], PAAD [69–71], CHRCC [72, 73], and LMS [74, 75]. For CDKN2A, the added cancer types were LUSC [76–78], PAAD [69, 79], and ESCA [59, 61, 80–82]. The final Tier One set comprised 145 unique tumor suppressor gene-cancer type pairs, representing 85 tumor suppressor genes and 43 cancer types (S1 Table)

Tier Two putative cancer type-specific tumor suppressor genes were defined as genes with CGC data that exhibited classification discrepancies between compendia; that is, at least one source classified the gene as a tumor suppressor gene while at least one other source classified it as an oncogene or ambiguous. To qualify, at least half of the compendia with available data had to classify the gene as a tumor suppressor gene, ensuring that discrepant classifications still leaned toward a tumor suppressor gene role overall. The Tier Two set comprised 46 unique tumor suppressor gene-cancer type pairs, representing 39 tumor suppressor genes and 26 cancer types (S2 Table). Of these, 22 tumor suppressor genes in Tier Two were not present in Tier One.

Tier Three putative cancer type-specific tumor suppressor genes were defined similarly to Tier One, except that no classification data were available in the CGC. Instead, at least two of the non-CGC compendia classified the gene as a tumor suppressor gene. Tier Three comprised 235 unique tumor suppressor gene-cancer type pairs, representing 104 tumor suppressor genes and 34 cancer types (S3 Table). Of these, 53 genes were not present in Tier One or Tier Two.

All subsequent analyses focused on the 84 Tier One tumor suppressor genes for which pLoF variants were identified (see below), with cancer type-specific analyses restricted to the corresponding tumor suppressor gen-cancer type pairs identified in this tier.

### Identification of all possible high-confidence single-nucleotide substitution pLoF variants in tumor suppressor genes

For each tumor suppressor gene of interest, the Ensembl canonical transcript was identified using GENCODE v47 [83]. Every nucleotide within the coding sequence (CDS), as well as within 10-nucleotide regions flanking each CDS segment, was mutated *in silico* to each of the three possible alternative nucleotides. The 10-nucleotide flanking regions were included to capture substitutions near exon-intron boundaries that could disrupt canonical or nearby splice sites and therefore result in LoF. The resulting single-nucleotide variants were functionally annotated using Ensembl Variant Effect Predictor (VEP) v113.0 [29] with the LOFTEE v1.0.4 plugin [22].

Variants were retained in our predicted LoF (pLoF) variant list if they mapped to the Ensembl canonical transcript and met either of the following criteria: (1) they were classified as “HIGH” impact by VEP and “HC” (high confidence) by LOFTEE, or (2) they were classified as “OS” (other splice) by LOFTEE. The resulting variant set therefore included high confidence stop-gain variants and splice-disrupting variants, including variants affecting canonical splice donor or acceptor sites (i.e., splice site-disrupting) and variants classified as OS by LOFTEE.

Among the 85 genes analyzed, AMER1 was the only gene that yielded no high-confidence pLoF variants meeting these retention criteria. In the canonical AMER1 transcript used in this analysis, the gene contains only two exons, with the first exon lying entirely within the 5′ untranslated region and the complete CDS located in the second and terminal exon [84]. LOFTEE applies the 50-bp rule to identify variants predicted to escape nonsense-mediated decay, including stop-gain variants in the terminal exon or within 50 bp of the final exon-exon junction. Consequently, all possible stop-gain variants in the AMER1 CDS were classified as low confidence, and AMER1 was excluded from downstream analyses.

This filtering criterion can also substantially reduce the number of retained high-confidence stop-gain variants in genes with disproportionately large terminal exons. For example, APC contains 16 exons, with the first 15 ranging from 78 to 379 nucleotides and the terminal exon spanning 8,687 nucleotides [84]. Under the 50-bp rule, stop-gain variants occurring in the terminal exon, which comprises the majority of the APC CDS, are classified as low confidence.

Variants whose reference allele was not a pyrimidine were represented using their reverse-complement substitution (for example, TAC>TTC was represented as GTA>GAA). Finally, trinucleotide sequence contexts, consisting of the variant position and one flanking nucleotide on either side, were extracted using the getfasta function in BEDTools v2.30.0 for trinucleotide mutation type classification.

### Identification of top stop-gain and splice-disrupting mutation types

To identify the trinucleotide mutation types that contributed most to possible pLoF variants across the 84 analyzed tumor suppressor genes, we first normalized mutation counts within each gene and then averaged these proportions across genes, preventing genes with many possible pLoF variants from dominating the analysis. Stop-gain and splice-disrupting variants were analyzed separately. Specifically, for each gene, the number of stop-gain (or splice-disrupting) variants belonging to each trinucleotide mutation type was divided by the total number of stop-gain (or splice-disrupting) variants in that gene. The resulting proportions were then averaged across genes, and mutation types were ranked from highest to lowest according to their mean contributions. Cumulative proportions were calculated to identify the smallest set of trinucleotide mutation types accounting for at least 80% of the total.

### Quantification of gene-specific susceptibility to stop-gain and splice-disrupting pLoF mutations under each mutational signature

For each gene, we calculated susceptibility to each COSMIC v3.4 single-base substitution (SBS) mutational signature separately for stop-gain and splice-disrupting pLoF variants. Because COSMIC SBS profiles describe the relative frequencies of 96 mutation types in the human reference genome (hg38) expected under a mutational signature, which are influenced by the genomic abundance of their corresponding trinucleotide contexts, we first converted these frequencies to context-adjusted mutation rates. To do this, we divided the weight of each mutation type in a COSMIC mutational signature by the genomic frequency of its corresponding trinucleotide context in hg38. We then calculated the total stop-gain and splice-disrupting pLoF mutability of each gene under a given signature by separately summing the number of possible variants in each class across the 96 mutation types, weighted by their relative context-adjusted mutation rates.

We then calculated the equivalent weighted sum across all possible single-nucleotide variants within the CDS and the two nucleotides immediately flanking each CDS segment, regardless of their functional consequence, yielding the gene’s “total mutability” under the same signature. The 2nt CDS flanks were included to ensure complete representation of trinucleotide mutation contexts at CDS boundaries, including trinucleotide mutation contexts immediately outside the CDS that overlap its first or last one to two nucleotides.

We quantified a gene’s susceptibility to stop-gain or splice-disrupting pLoF mutations under a given signature as the ratio of its corresponding pLoF mutability to its total mutability. This ratio represents the probability that a mutation generated by the signature within the CDS or its 2-nt flanking regions would result in a pLoF variant of the corresponding class.

### Identification of stopogenic codons driving signature-specific stop-gain propensity

To determine which codons drive the stop-gain propensity of each mutational signature, every possible high-confidence stop-gain variant in the 84 tumor suppressor genes was assigned to a stopogenic 4-mer context, defined as the reference codon and the nucleotide immediately upstream in transcript orientation. Because each of the 18 stopogenic codons can be preceded by any of four nucleotides, this yielded 72 possible stopogenic 4-mer contexts. The reference codons were reconstructed from the GENCODE v47 canonical transcript CDS, including codons spanning exon junctions. The upstream nucleotide was extracted from hg38 in a strand-aware manner and could be intronic when the codon began at an exon boundary.

For each gene, stop-gain variant counts were grouped by 96-channel SBS mutation type and stopogenic 4-mer context, then multiplied by the corresponding context-adjusted mutation rates of each COSMIC signature. Therefore, for each gene-signature pair, the resulting weighted counts quantified the contribution of each stopogenic 4-mer context to the gene’s overall stop-gain propensity under that signature. These contributions were then averaged across the 84 tumor suppressor genes for each signature-4-mer combination and normalized within each signature so that the relative contributions across all stopogenic 4-mer contexts summed to one (Fig 3).

Mutational signatures were hierarchically clustered based on their relative contributions across the 72 stopogenic 4-mer contexts, using Euclidean distance and complete linkage. The 18 parent stopogenic codons were clustered separately based on their contribution profiles across signatures, using the same clustering parameters, with their corresponding 4-mer contexts nested beneath each codon in the visualization (Fig 3). We clustered the parent codons’s stop-gain contributions, rather than that of the 72 individual 4-mer contexts, to improve figure readability.

### Identification of splice acceptor and splice donor sites driving signature-specific splice-site-disrupting propensity

To determine which splice-site sequence contexts drive the splice site-disrupting propensity of each mutational signature, high-confidence pLoF splice donor and splice acceptor pLoF variants in the 84 tumor suppressor genes were assigned to transcript-oriented splice site 4-mer contexts defined from GENCODE v47 canonical transcript exon boundaries. Reference sequences were extracted from hg38 in a strand-aware manner such that all splice site 4-mers were in transcript orientation. Splice-site 4-mers consisted of the last exonic and first three intronic nucleotides for donor sites, and the last three intronic and first exonic nucleotides for acceptor sites. In both cases, the core splice-site dinucleotide occupied the central two positions of the 4-mer.

Very similarly to as described in the above section for stop-gain variants, splice acceptor and splice donor pLoF variant counts were grouped by SBS mutation type and splice-site 4-mer context, weighted by context-adjusted COSMIC signature mutation rates, averaged across the 84 tumor suppressor genes, and normalized within each signature to sum to one. Mutational signatures were then hierarchically clustered based on their relative contributions across splice site 4-mer contexts, using Euclidean distance and complete linkage. Splice-site 4-mer contexts were also clustered separately based on their relative splice site pLoF contribution profiles across the signatures, using Euclidean distance and complete linkage. In the visualization, splice donor and splice acceptor site 4-mers were distinguished by site type. Additionally, canonical splice sites, which contain GT donor and AG acceptor core dinucleotides [32], were distinguished from non-canonical splice sites. Lastly, total splice donor and splice acceptor contributions were shown separately summing the normalized contributions of their respective 4-mer contexts.

### Processing of TCGA mutation data and identification of POLE exonuclease domain mutant samples

Somatic mutation data for TCGA were obtained from cBioPortal [85, 86] using the GDC 2025 datasets [20] (accessed January 9, 2026). Duplicate mutation records were removed based on sample identifier, genomic coordinates, reference allele, and alternate allele, such that each unique somatic mutation was counted only once per sample. Colorectal adenocarcinoma (COAD) and rectal adenocarcinoma (READ) were combined for analysis to increase sample size and to match the tumor-type grouping used in our tumor suppressor gene curation pipeline (see “Curation of high confidence tumor suppressor genes” section above).

Samples were classified as POLE or POLD1 exonuclease domain mutant if they contained a variant within POLE amino acid residues 268-471 or POLD1 residues 304-517 [15]. This classification was restricted to missense mutations because the proofreading-deficiency signatures SBS10a/b/c/d are primarily associated with specific missense mutations in these exonuclease domains [6, 16]. Samples were categorized as POLE mutant, POLD1 mutant, mutant for both genes, or mutant for neither. Total mutation counts were compared across these groups to confirm the expected hypermutator phenotype of exonuclease domain mutant samples [15, 16] (S10 Fig).

Because subsequent analyses focused on the POLE-associated signatures SBS10a and SBS10b, samples containing POLD1 exonuclease domain mutations, including samples with mutations in both POLE and POLD1, were excluded to avoid potential confounding by the POLD1 signatures SBS10c and SBS10d. Downstream analyses therefore compared POLE-only mutant samples with samples containing neither POLE nor POLD1 exonuclease domain mutations.

### Sample-level permutation testing for enrichment of signature-specific stop-gain mutations

To assess the statistical significance of the observed enrichment of particular stopogenic codons or 4-mer contexts in POLE exonuclease domain mutant tumors, we used sample-level permutation tests. This approach accounted for the non-independence of multiple stop-gain mutations occurring within the same tumor, particularly in hypermutated POLE mutant samples.

For each cancer type, analyses were restricted to stop-gain mutations occurring in genes classified as Tier One tumor suppressor genes for that cancer type in our curated tumor suppressor gene set. For each codon context tested, all observed stop-gain mutations in these tumor suppressor genes were classified as either belonging to the codon context of interest or to any other context. All eligible tumors were included, with tumors lacking stop-gain mutations in any tumor suppressor genes contributing zero counts to both categories. POLE-status labels were randomly permuted among tumors 100,000 times; in each permutation, the numbers of POLE mutant and non-POLE tumors remained unchanged, and each tumor retained its original counts of stop-gain mutations in both categories. For both the observed and permuted data, an odds ratio comparing the relative frequency of the stopogenic context of interest versus all other stop-gain contexts between POLE mutant and non-POLE tumors was calculated. A pseudocount of 0.5 was added to each cell of the contingency table before calculating the odds ratio to accommodate zero-count cells. One-sided permutation p-values were calculated as 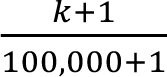, where k was the number of permutations producing an odds ratio greater than or equal to the observed odds ratio.

### Grouping of SBS signatures with highly similar mutational profiles

Because SBS signatures with highly similar mutational profiles can be difficult to distinguish reliably despite reflecting distinct mutational processes, we grouped such signatures rather than attempting to resolve their individual contributions. We identified groups of highly similar COSMICv3.4 SBS signatures by clustering their context-adjusted relative mutation rates across the 96 trinucleotide mutation types, restricting the analysis to signatures active in PCAWG [3]. (The calculation and rationale for context-adjusted mutation rates are described in Methods section “Quantification of gene-specific susceptibility to stop-gain and splice-disrupting pLoF mutations under each mutational signature.”)

Signature similarity was evaluated using both Euclidean distance and cosine similarity (S18 Fig). For each measure, signatures were hierarchically clustered using complete linkage. Candidate groups were identified by cutting the Euclidean-distance dendrogram at a height of 0.18 and the cosine-distance dendrogram, defined using 1-cosine similarity, at a height of 0.40. We then compared the groups identified by the two approaches with their corresponding heatmaps and dendrograms and manually defined nine groups of highly similar SBS signatures based on their concordance (S4 Table). When multiple members from the same signature group were active within a cancer type, we treated the group as a single signature in subsequent analyses by combining their activities and using the average mutational profile of the member signatures.

### Identification of candidate signature-specific pLoF mutation hotspots

To identify candidate SBS signature-specific pLoF mutation hotspots for each tumor suppressor gene-cancer type pair, we first quantified the pLoF opportunity associated with each of the 96 trinucleotide mutation types under each signature. For each mutation type, we counted all possible single-nucleotide substitutions in a tumor suppressor gene annotated as high-confidence pLoF variants, including both stop-gain and splice-disrupting variants, and multiplied this count by the corresponding context-adjusted relative mutation rate of the SBS signature. We refer to the resulting quantity as the “SBS-weighted pLoF opportunity” for that trinucleotide mutation type under the given signature. (The calculation and rationale of context-adjusted mutation rates for SBS signatures are described in methods section “Quantification of gene-specific susceptibility to stop-gain and splice-disrupting pLoF mutations under each mutational signature”). To quantify the relative contribution of each mutation type to the overall pLoF opportunity under a signature, we divided its SBS-weighted pLoF opportunity by the sum across all 96 mutation types within that gene. We refer to this normalized quantity as the “within-SBS contribution to pLoF opportunity”.

We next identified the set of SBS signatures active within each cancer type. Individual signatures or signature groups as defined above were retained if they had nonzero activity in at least 5% of PCAWG tumors of that cancer type (PCAWG signature activities as reported in Alexandrov et al. [3] after excluding tumors with fewer than 84 SNVs, or at least 5% of TCGA tumors of that cancer type (TCGA signature activities as reported by signet [35]). Among the signatures retained by these criteria, members belonging to the same predefined signature group were then combined by averaging their context-adjusted relative mutation rates and summing their activities within each tumor.

We then identified candidate hotspots based on the two measures defined above across retained signatures. For each tumor suppressor gene-cancer type pair, a mutation type was considered a candidate pLoF hotspot specific to signature X if (1) its “within-SBS contribution to pLoF opportunity” was at least 10% under signature X; and (2) both its “SBS-weighted pLoF opportunity” and “within-SBS contribution to pLoF opportunity” under signature X were at least threefold higher than the corresponding values under every other retained signature or signature group. The first criterion ensures that the mutation type contributes sufficiently to pLoF opportunity given signature X’s profile and the gene’s sequence, while the second criterion establishes its specificity relative to other retained signatures. The resulting qualifying candidate SBS signature-specific pLoF hotspots, along with their corresponding tumor suppressor gene, cancer type, and SBS signature are reported in Supplementary Tables 5 and 6.

### Testing enrichment of signature-specific pLoF mutation hotspots in tumors with high signature activity

To test whether candidate signature-specific pLoF mutation hotspots were enriched in tumors with high activity of their corresponding SBS signatures, we separately analyzed PCAWG and TCGA mutation data, comparing the observed counts of hotspot versus non-hotspot pLoF mutations between high and low signature activity tumors within each cancer type. For PCAWG, sample level SBS signature activities were obtained from Alexandrov et al. [3], which used COSMIC v2 SBS signatures for inference, and we normalized signature activities within each sample to sum to one. For TCGA, signature activities were obtained from the previously performed SigNet analysis [35], which used COSMIC v3.1 SBS signatures. SigNet is particularly well suited for mutational signature inference in samples with low mutation counts, such as TCGA whole-exome sequenced tumors.

For each combination of SBS signature and cancer type, we retained tumors with at least one pLoF mutation in Tier One tumor suppressor genes and classified them into high- and low-activity groups based on the median signature activity among the retained tumors. When the threshold was zero, all tumors with nonzero estimated activity were classified as high-activity and those with zero activity as low-activity. For analyses involving multiple SBS signatures, their activities were summed within each tumor sample before determining the threshold.

For each comparison, the observed pLoF mutations were classified as either belonging to the candidate hotspot mutation type(s) or to non-hotspot types. The statistical significance of hotspot pLoF mutation enrichment in high signature activity tumors was assessed using the sample-level permutation test described above. All eligible tumors were included in the permutation test, including those without relevant pLoF mutations.

## Acknowledgements

We thank Kara Maxwell, Iain Mathieson and members of the Gao and Mathieson laboratories for helpful discussions. This work was supported by a Sloan Research Fellowship FG-2021-15702 and NIH Grant R35GM146810 to Z.G.

## Usage of Generative AI

AI tools (OpenAI - ChatGPT with models in the GPT-4, GPT-5, and GPT-6 series) were used to assist with code generation, figure preparation, and to improve the spelling and grammar of the manuscript. All generated content was verified by the authors.

## Supporting Information

**S1 Fig. Functional annotation of all possible single-nucleotide variants across the 84 analyzed tumor suppressor genes.** Total counts (A) and within-gene proportions (B) of possible variants in each functional annotation class across genes. Only high-confidence pLoF variants were retained for subsequent analyses.

**S2 Fig. Within-gene proportions of different classes of high-confidence pLoF variants across 84 tumor suppressor genes.** The within-gene relative proportions of high-confidence stop-gain, splice-site, and other splice disrupting pLoF variants in each of the 84 tumor suppressor genes analyzed are shown.

**S3 Fig. Most of the top 22 stop-gain pLoF mutation types occur at the first nucleotide of the codon.** Distribution of potential stop-gain pLoF mutations across the 84 tumor suppressor genes according to codon position and trinucleotide mutation type. Heatmaps show mutations at the first (A), second (B), and third (C) codon positions. Columns represent genes, and rows represent the top 22 trinucleotide mutation types accounting for 80% of potential stop-gain mutations. The top teal row indicates the total number of potential stop-gain mutations at each codon position per gene. Orange shading indicates the fraction of each gene’s potential stop-gain mutations attributable to each trinucleotide mutation type.

**S4 Fig. Stop-gain susceptibility across tumor suppressor genes under COSMIC SBS mutational signatures.** For each gene-signature pair, stop-gain susceptibility (of the gene) or stop-gain propensity (of the signature) is defined as the probability that a random mutation in the gene’s CDS and plus 10bps flanking each exon, generated according to the signature’s trinucleotide mutation profile, produces a stop-gain pLoF variant.

**S5 Fig. Splice-disrupting pLoF susceptibility across tumor suppressor genes under COSMIC SBS mutational signatures.** For each gene–signature pair, splice-disrupting pLoF susceptibility (of the gene) or propensity (of the signature) is defined as the probability that a random mutation in the gene’s CDS and plus 10bps flanking each exon, generated according to the signature’s trinucleotide mutation profile, produces a splice-disrupting pLoF variant, encompassing both splice-site and other splice-disrupting pLoF variants. The leftmost column indicates each signature’s mean splice-disrupting pLoF propensity across the 84 tumor suppressor genes.

**S6 Fig. Contribution of stop-gain mutations to total pLoF susceptibility across tumor suppressor genes under COSMIC SBS mutational signatures.** Columns represent individual tumor suppressor genes, and rows represent mutational signatures. For each pair of gene and signature, the stop-gain contribution is defined as the fraction of total pLoF susceptibility (of the gene) or propensity (of the signature) attributable to stop-gain mutations, with total pLoF encompassing both stop-gain and splice-disrupting pLoF mutations. The leftmost column indicates the mean stop-gain contribution across the 84 tumor suppressor genes for each signature. For most signatures, stop-gain mutations account for the majority of total pLoF propensity, although their relative contribution varies among genes.

**S7 Fig. Exon density is strongly associated with variation in average splice-disrupting susceptibility across genes.** Each point represents a tumor suppressor gene, with its average splice-disrupting susceptibility across the mutational signatures plotted against with exon density (exon count/CDS length). The dashed line indicates the linear regression fit (R^2^ = 0.82, *p =* 1.1×10^-32^).

**S8 Fig. COSMIC SBS mutational signatures differ in splice-site propensity and the preferred splice-site sequence contexts.** The leftmost column shows the average splice-site propensity of selected COSMIC SBS signatures across 84 tumor suppressor genes (blue intensity), defined as the probability that a signature-generated mutation in a gene’s CDS causes splice-site pLoF. The two adjacent columns show the relative contributions of splice donor and acceptor sites, while the rightmost heatmap shows contributions of individual splice-site 4-mer contexts (red intensity). Each 4-mer comprises the core splice-site dinucleotide and its flanking nucleotides. Donor and acceptor 4-mers are labeled in green and orange, respectively; canonical contexts are bolded, non-canonical contexts italicized, and core dinucleotides underlined. Neon green outlines highlight 4-mer blocks distinguishing major signature clusters. Rows (SBS signatures) and columns (4-mer contexts) were independently hierarchically clustered by their relative contribution profiles.

**S9 Fig. Stop-gain susceptibility to SBS10a and SBS10b is associated with specific stopogenic 4-mer contexts. (A)** Each point represents one tumor suppressor gene, with the combined fraction of A-GAA and A-GAG 4-mer contexts on the x-axis and SBS10a stop-gain susceptibility on the y-axis. Stepwise multivariable linear regression identified A-GAA (β=4.1, p=1.8×10⁻¹⁴) and A-GAG (β=3.2, p=3.0×10⁻⁶) fractions as significant predictors of SBS10a stop-gain susceptibility. The combined fraction of these two 4-mer contexts is positively associated with SBS10a stop-gain susceptibility (R²=0.80). **(B)** As in (A), but for SBS10b and T-CGA. Stepwise multivariable linear regression identified T-CGA fraction as the strongest predictor of SBS10b stop-gain susceptibility (β = 15.4, *p* < 2.2 × 10^-16^, R^2^ = 0.77).

**S10 Fig. *POLE* and *POLD1* exonuclease domain-mutant TCGA COAD-READ and UCEC tumors are hypermutated.** Total somatic mutation counts in TCGA COAD-READ (A) and UCEC (B) tumors, stratified by exonuclease domain mutation status: neither *POLE* nor *POLD1* mutated, *POLE* only, *POLD1* only, or both mutated. Each point represents a tumor sample, with mutation counts plotted on a log10 scale. Tumors with *POLE* and/or *POLD1* exonuclease domain mutations exhibit substantially higher mutation burdens than those without.

**S11 Fig. SBS10a-preferred stop-gain pLoF mutations in individual tumor suppressor genes in TCGA COAD-READ tumors with or without *POLE* exonuclease domain mutations.** Observed stop-gain pLoF mutations in individual tumor suppressor genes in TCGA COAD-READ cohort, stratified by *POLE* exonuclease domain mutation status. Each panel corresponds to one of ten high-confidence tumor suppressor genes in COAD-READ: *ACVR2A*, *APC*, *BCL9L*, *EP300*, *FBXW7*, *PIK3R1*, *SMAD2*, *SMAD3*, *SMAD4*, and *TP53*. Enrichment in *POLE*-mutant tumors was assessed separately for each gene using a one-sided sample-level permutation test (same for Figs S12-S17, S21-22, S24, S28; see Methods for details). No individual gene showed significant enrichment.

**S12 Fig. SBS10a-preferred stop-gain pLoF mutations in individual tumor suppressor genes in TCGA UCEC tumors with or without *POLE* exonuclease domain mutations.** Same as S11 Fig., but for six high-confidence tumor suppressor genes in UCEC: *ARHGAP35*, *ATR*, *CTCF*, *CUX1*, *PTEN*, and *ZFHX3*. Only significant permutation p-values (*p* < 0.05) are shown, with significant enrichment observed for *PTEN* (OR = 15, *p* = 0.0003) and *ZFHX3* (OR = 26.7, *p* = 0.00024).

S13 Fig. C>T stop-gain pLoF mutations in non-SBS10b-preferred CGA 4-mer contexts are not enriched in *POLE*-mutant COAD-READ tumors. Stop-gain pLoF mutations observed in high-confidence tumor suppressor genes in TCGA COAD-READ, stratified by *POLE* status. Panels A–C show C>T stop-gain mutations in A-CGA, C-CGA, and G-CGA 4-mer contexts, respectively (red), with all other stop-gain pLoF mutations shown in gray. Enrichment in POLE-mutant tumors was assessed for each context using a one-sided sample-level permutation test. None showed significant enrichment.

**S14 Fig. C>T stop-gain pLoF mutations in non-SBS10b-preferred CGA 4-mer contexts are not enriched in *POLE*-mutant UCEC tumors.** Same as S13 Fig, but for TCGA UCEC tumors. None of the tested non-SBS10b-preferred 4-mer contexts showed significant enrichment.

**S15 Fig. SBS10b-preferred stop-gain mutations in individual tumor suppressor genes in TCGA COAD-READ tumors with or without *POLE* exonuclease domain mutations.** Same as S11 Fig, but for stop-gain mutations in SBS10b-preferred 4-mer stopogenic context T-CGA. Only significant permutation p-values (p < 0.05) are shown, with significant enrichment observed for *EP300* (OR = 21, *p* = 0.0178), *PIK3R1* (OR = 13, *p* = 0.00131), and *TP53* (OR = 9.95, *p* = 0.0112).

S16 Fig. SBS10b-preferred stop-gain pLoF mutations in individual tumor suppressor genes in TCGA UCEC tumors with or without *POLE* exonuclease domain mutations. Same as S11 Fig., but for stop-gain mutations in SBS10b-preferred 4-mer stopogenic context T-CGA in six tumor suppressor genes in UCEC. Only significant permutation p-values (*p* < 0.05) are shown, with significant enrichment observed for *ARHGAP35* (OR = 11.35, *p* = 0.0122) and *CUX1* (OR = 7, *p* = 0.0234).

**S17 Fig. Enrichments of SBS10a- and SBS10b-preferred stop-gain mutation hotspots in tumors with high SBS10a/b activity. (A)** SBS10a and SBS10b activities in individual TCGA COADREAD tumors, colored by *POLE* exonuclease domain mutation status. The dashed line indicates a combined SBS10a+SBS10b activity threshold of 0.3, and the circled point indicates a tumor exceeding this threshold that harbors POLE mutations outside the exonuclease domain. **(B)** Counts of stop-gain pLoF mutations observed in TCGA COADREAD tumors in cancer type-specific tier-one tumor suppressor genes, with SBS10a-preferred mutations in red and other stop-gain pLoF mutations in gray. The bars are stratified by combined SBS10a+SBS10b activity. **(C)** Counts of stop-gain pLoF mutations observed in TCGA COADREAD tumors in cancer type-specific tier-one tumor suppressor genes, with SBS10b-preferred mutations in red and other stop-gain pLoF = mutations in gray. The bars are stratified by combined SBS10a+SBS10b activity. **(D)-(F)** Same as (A)-(C), but for TCGA UCEC tumors.

**S18 Fig. Groups of highly similar SBS mutational signatures identified by cosine similarity and Euclidean distance.** Two complementary measures were used to identify groups of SBS signatures with highly similar mutational profiles for subsequent analyses. **(A)** Heatmap of pairwise cosine similarity between SBS signatures active in PCAWG and TCGA, calculated from their context-adjusted relative mutation rates across the 96 trinucleotide mutation types. **(B)** Complete-linkage hierarchical clustering dendrogram based on cosine distance, defined as 1 - cosine similarity. **(C)** Heatmap of pairwise Euclidean distances between SBS signatures active in PCAWG and TCGA, calculated from their context-adjusted relative mutation rates across the 96 trinucleotide mutation types. **(D)** Complete-linkage hierarchical clustering dendrogram based on Euclidean distance.

**S19 Fig. Candidate SBS signature-specific pLoF mutation hotspots in TCGA - COADREAD.** Only SBS signatures inferred to be active in TCGA-COADREAD by SigNet are shown, with the exception of SBS7a and SBS7b, which were excluded because their inferred activity likely reflects misattribution given their association with UV exposure. For each gene, columns represent the 96 trinucleotide mutation types, and rows represent SBS signatures or groups of similar signatures. The upper heatmap shows SBS-weighted pLoF opportunity, with the green row at its top indicating the number of possible pLoF mutations per mutation type. The lower heatmap shows each mutation type’s contribution to total pLoF opportunity within each signature. Yellow outlines mark candidate signature-specific LoF hotspots, defined as mutation types for which (1) both measures are at least threefold higher than under all other signatures or groups and (2) the within-SBS contribution to pLoF opportunity is at least 10%.

**S20 Fig. Candidate SBS signature-specific pLoF mutation hotspots in TCGA - UCEC tumor suppressor genes.** Same as S19 Fig., but for signature-specific pLoF mutation hotspots in TCGA - UCEC tumors.

**S21 Fig. TCGA COADREAD samples with SBS10a and SBS10b activity are enriched for pLoF mutations at SBS10a- and SBS10b-hotspot mutation contexts.** (A) Empirical cumulative distribution of combined SBS10a, SBS56, and SBS36 activity among TCGA COAD-READ tumors with at least one pLoF mutation in high-confidence tumor suppressor genes (n= 191). The dashed vertical line indicates the median activity (0), used to stratify tumors into high-(> 0) and low-(= 0) activity groups. (B)-(E) Observed pLoF mutations in Tier One tumor suppressor genes in tumors stratified by combined SBS10a, SBS56, and SBS36 activity (B) or individual SBS10a (C), SBS56 (D), and SBS36 (E) activities. Signature-specific T[C>A]T pLoF mutations (red) were significantly enriched in tumors with high combined signature activity and high SBS10a activity, but not high SBS56 or SBS36 activity. (F) Empirical cumulative distribution of SBS10b activity among TCGA COAD-READ tumors with at least one pLoF mutation in a Tier One tumor suppressor gene. (G) T[C>T]G pLoF mutations (red) were significantly enriched in tumors with high SBS10b activity.

**S22 Fig. TCGA UCEC samples with SBS10a and SBS10b activity are enriched for pLoF mutations at SBS10a- and SBS10b-hotspot mutation contexts.** Same as S21 Fig, but for TCGA UCEC tumors.

**S23 Fig. Candidate SBS signature-specific pLoF mutation hotspots in PCAWG Colorectal-AdenoCA tumor suppressor genes.** Only SBS signatures active in PCAWG Colorectal-AdenoCA are shown. For each gene, columns represent the 96 trinucleotide mutation types, and rows represent SBS signatures or groups of similar signatures. The upper heatmap shows SBS-weighted pLoF opportunity, with the green row at its top indicating the number of possible pLoF mutations per mutation type. The lower heatmap shows each mutation type’s contribution to total pLoF opportunity within each signature. Yellow outlines mark candidate signature-specific pLoF hotspots, defined as mutation types for which (1) both measures are at least threefold higher than under all other signatures or groups and (2) the within-SBS contribution to pLoF opportunity is at least 10%.

**S24 Fig. PCAWG colorectal adenocarcinoma samples with SBS10a and SBS10b activity are enriched for pLoF mutations at SBS10a- and SBS10b-hotspot mutation contexts. (A)** Empirical cumulative distribution of combined SBS10a and SBS10b activity among PCAWG colorectal adenocarcinoma tumors with at least one tier one tumor suppressor gene pLoF mutation (n = 22). The dashed vertical line marks the activity cutoff (0), defined as the median combined signature activity among these tumors and used to distinguish tumors with detectable POLE-associated mutational signature activity (activity > 0) from those without (activity = 0). **(B)** Observed pLoF mutations across the PCAWG ColoRect-AdenoCA tumor suppressor genes *ACVR2A*, *APC*, *BCL9L*, *EP300*, *FBXW7*, *PIK3R1*, *SMAD2*, *SMAD3*, *SMAD4*, and *TP53*. Samples with non-zero SBS10a and SBS10b activity are compared with those with no detectable SBS10a and SBS10b activity. pLoF mutations occurring at SBS10a hotspot mutation context T[C>A]T and at SBS10b hotspot mutation context T[C>T]G are shown in red, and all other pLoF mutations are shown in gray. Enrichment of pLoF mutations at SBS10a/SBS10b hotspot contexts was assessed using a one-sided sample-level permutation test (OR= 5.25*, p* = 0.048).

**S25 Fig. Candidate SBS signature-specific pLoF mutation hotspots in TCGA - BRCA tumor suppressor genes.** Only SBS signatures active in TCGA-BRCA are shown. For each gene, columns represent the 96 trinucleotide mutation types, and rows represent SBS signatures or groups of similar signatures. The upper heatmap shows SBS-weighted pLoF opportunity, with the green row at its top indicating the number of possible pLoF mutations per mutation type. The lower heatmap shows each mutation type’s contribution to total pLoF opportunity within each signature. Yellow outlines mark candidate signature-specific pLoF hotspots.

**S26 Fig. Candidate SBS signature-specific pLoF mutation hotspots in TCGA - BLCA tumor suppressor genes.** Same as S25 Fig., but for signature-specific pLoF mutation hotspots in TCGA - BLCA tumors.

**S27 Fig. Distribution of SBS2 activity in TCGA bladder urothelial carcinoma (BLCA) and breast invasive carcinoma (BRCA) tumors with at least one pLoF mutation in tumor suppressor genes. (A)** Empirical cumulative distribution of SBS2 activity among TCGA BLCA tumors with at least one tier one tumor suppressor gene pLoF mutation (n = 107). The dashed vertical line marks the activity cutoff (0.324), which is defined as the median SBS2 activity among pLoF-containing BLCA tumors and used to classify tumors into high (activity >= 0.324) and low-activity (activity < 0.324) groups. **(B)** Empirical cumulative distribution of SBS2 activity among BRCA tumors with at least one Tier 1 tumor suppressor gene pLoF mutation (n = 176). The dashed vertical line marks the activity cutoff (0.0282) used to classify tumors into high (activity >= 0.0282) and low-activity (activity < 0.0282) groups.

**S28 Fig. Cumulative SBS12, SBS26, and SBS37 activity is associated with enrichment of signature-specific pLoF mutations in TCGA BRCA. (A)** Empirical cumulative distribution of combined SBS12, SBS26, and SBS37 activity among BRCA tumors with at least one tumor suppressor gene pLoF mutation (n = 176). The dashed vertical line marks the activity cutoff (0), which is defined as the median activity among pLoF-containing BRCA tumors and was used to classify tumors into high- (activity > 0) and low-activity (activity = 0) groups. **(B)** Observed pLoF mutations in tier one tumor suppressor genes in TCGA BRCA, stratified by high (n = 79) or low (n = 938) combined SBS12, SBS26, and SBS37 activity. SBS-specific hotspot pLoF mutations are shown in red, and other pLoF mutations in gray. Enrichment high activity tumors was assessed using a one-sided sample-level permutation test (*p* = 0.00014). The fifteen tier one tumor suppressor genes included for BRCA are *ARID1A*, *BAP1*, *BRCA2*, *CASP8*, *CDH1*, *CDKN1B*, *CTCF*, *GATA3*, *MAP2K4*, *MAP3K1*, *NCOR1*, *NOTCH1*, *RB1*, *TBX3*, and *TP53*.

**S1 File. Standardization of cancer type names across cancer driver gene compendiums.**

**S1 Table. Tier one tumor suppressor gene-cancer type pairs.**

**S2 Table. Tier two tumor suppressor gene-cancer type pairs.**

**S3 Table. Tier three tumor suppressor gene-cancer type pairs.**

**S4 Table. Groups of highly similar SBS mutational signatures active in PCAWG and TCGA.**

**S5 Table. Candidate signature-specific loss-of-function mutation hotspots in tumor suppressor genes across PCAWG cancer types.**

**S6 Table. Candidate signature-specific loss-of-function mutation hotspots in tumor suppressor genes across TCGA cancer types.**

## References

1. Vogelstein B, Papadopoulos N, Velculescu VE, Zhou S, Diaz LA, Jr., Kinzler KW. Cancer Genome Landscapes. Science. 2013;339(6127):1546–58. doi: 10.1126/science.1235122.

2. Alexandrov LB, Nik-Zainal S, Wedge DC, Aparicio SA, Behjati S, Biankin AV, et al. Signatures of mutational processes in human cancer. Nature. 2013;500(7463):415–21. Epub 20130814. doi: 10.1038/nature12477. PubMed PMID: 23945592; PubMed Central PMCID: PMCPMC3776390.

3. Alexandrov LB, Kim J, Haradhvala NJ, Huang MN, Tian Ng AW, Wu Y, et al. The repertoire of mutational signatures in human cancer. Nature. 2020;578(7793):94–101. Epub 20200205. doi: 10.1038/s41586-020-1943-3. PubMed PMID: 32025018; PubMed Central PMCID: PMCPMC7054213.

4. Alexandrov LB, Ju YS, Haase K, Van Loo P, Martincorena I, Nik-Zainal S, et al. Mutational signatures associated withtobacco smoking in human cancer. Science. 2016;354(6312):618–22. doi: 10.1126/science.aag0299.

5. Zou X, Koh GCC, Nanda AS, Degasperi A, Urgo K, Roumeliotis TI, et al. A systematic CRISPR screen defines mutational mechanisms underpinning signatures caused by replication errors and endogenous DNA damage. Nat Cancer. 2021;2(6):643–57. Epub 20210426. doi: 10.1038/s43018-021-00200-0. PubMed PMID: 34164627; PubMed Central PMCID: PMCPMC7611045.

6. Robinson PS, Coorens THH, Palles C, Mitchell E, Abascal F, Olafsson S, et al. Increased somatic mutation burdens in normal human cells due to defective DNA polymerases. Nat Genet. 2021;53(10):1434–42. Epub 20210930. doi: 10.1038/s41588-021-00930-y. PubMed PMID: 34594041; PubMed Central PMCID: PMCPMC8492474.

7. Adler N, Bahcheli AT, Cheng KCL, Al-Zahrani KN, Slobodyanyuk M, Pellegrina D, et al. Mutational processes of tobacco smoking and APOBECactivity generate protein-truncating mutations incancer genomes. Science Advances. 2013;0(4):eadh3083. doi: 10.1126/sciadv.adh3083.

8. Mishra J, Bayati M, Klein ZP, Cheng KCL, Wagih O, Adler N, et al. Mutational signatures in cancer genomes alter protein sequence motifs in cellular signaling networks bioRxiv. 2026. doi: 10.64898/2026.02.03.703397.

9. Diaz-Gay M, Vangara R, Barnes M, Wang X, Islam SMA, Vermes I, et al. Assigning mutational signatures to individual samples and individual somatic mutations with SigProfilerAssignment. Bioinformatics. 2023;39(12). doi: 10.1093/bioinformatics/btad756. PubMed PMID: 38096571; PubMed Central PMCID: PMCPMC10746860.

10. Hsu IC, Metcalf RA, Sun T, Welsh JA, Wang NJ, Harris CC. Mutational hot spot in the p53 gene in human hepatocellular carcinomas. Nature. 1991;350(6317):427–8. doi: 10.1038/350427a0.

11. Henderson S, Chakravarthy A, Su X, Boshoff C, Fenton TR. APOBEC-mediated cytosine deamination links PIK3CA helical domain mutations to human papillomavirus-driven tumor development. Cell Rep. 2014;7(6):1833–41. Epub 20140605. doi: 10.1016/j.celrep.2014.05.012. PubMed PMID: 24910434.

12. Giacomelli AO, Yang X, Lintner RE, McFarland JM, Duby M, Kim J, et al. Mutational processes shape the landscape of TP53 mutations in human cancer. Nat Genet. 2018;50(10):1381–7. Epub 20180917. doi: 10.1038/s41588-018-0204-y. PubMed PMID: 30224644; PubMed Central PMCID: PMCPMC6168352.

13. Temko D, Tomlinson IPM, Severini S, Schuster-Böckler B, Graham TA. The effects of mutational processes and selection on driver mutations across cancer types. Nature Communications. 2018;9(1). doi: 10.1038/s41467-018-04208-6.

14. Poulos RC, Wong YT, Ryan R, Pang H, Wong JWH. Analysis of 7,815 cancer exomes reveals associations between mutational processes and somatic driver mutations. PLoS Genet. 2018;14(11):e1007779. Epub 20181109. doi: 10.1371/journal.pgen.1007779. PubMed PMID: 30412573; PubMed Central PMCID: PMCPMC6249022.

15. Church DN, Briggs SE, Palles C, Domingo E, Kearsey SJ, Grimes JM, et al. DNA polymerase epsilon and delta exonuclease domain mutations in endometrial cancer. Hum Mol Genet. 2013;22(14):2820–8. Epub 20130324. doi: 10.1093/hmg/ddt131. PubMed PMID: 23528559; PubMed Central PMCID: PMCPMC3690967.

16. Shinbrot E, Henninger EE, Weinhold N, Covington KR, Goksenin AY, Schultz N, et al. Exonuclease mutations in DNA polymerase epsilon reveal replication strand specific mutation patterns and human origins of replication. Genome Res. 2014;24(11):1740–50. Epub 20140916. doi: 10.1101/gr.174789.114. PubMed PMID: 25228659; PubMed Central PMCID: PMCPMC4216916.

17. Rayner E, van Gool IC, Palles C, Kearsey SE, Bosse T, Tomlinson I, et al. A panoply of errors: polymerase proofreading domain mutations in cancer. Nat Rev Cancer. 2016;16(2):71–81. doi: 10.1038/nrc.2015.12. PubMed PMID: 26822575.

18. Temko D, Van Gool IC, Rayner E, Glaire M, Makino S, Brown M, et al. Somatic POLE exonuclease domain mutations are early events in sporadic endometrial and colorectal carcinogenesis, determining driver mutational landscape, clonal neoantigen burden and immune response. J Pathol. 2018;245(3):283–96. Epub 20180430. doi: 10.1002/path.5081. PubMed PMID: 29604063; PubMed Central PMCID: PMCPMC6032922.

19. Hoadley KA, Yau C, Hinoue T, Wolf DM, Lazar AJ, Drill E, et al. Cell-of-Origin Patterns Dominate the Molecular Classification of 10,000 Tumors from 33 Types of Cancer. Cell. 2018;173(2):291–304 e6. doi: 10.1016/j.cell.2018.03.022. PubMed PMID: 29625048; PubMed Central PMCID: PMCPMC5957518.

20. Heath AP, Ferretti V, Agrawal S, An M, Angelakos JC, Arya R, et al. The NCI Genomic Data Commons. Nat Genet. 2021;53(3):257–62. doi: 10.1038/s41588-021-00791-5. PubMed PMID: 33619384.

21. Consortium ITP-CAoWG. Pan-cancer analysis of whole genomes. Nature. 2020;578(7793):82–93. Epub 20200205. doi: 10.1038/s41586-020-1969-6. PubMed PMID: 32025007; PubMed Central PMCID: PMCPMC7025898.

22. Karczewski KJ, Francioli LC, Tiao G, Cummings BB, Alfoldi J, Wang Q, et al. The mutational constraint spectrum quantified from variation in 141,456 humans. Nature. 2020;581(7809):434–43. Epub 20200527. doi: 10.1038/s41586-020-2308-7. PubMed PMID: 32461654; PubMed Central PMCID: PMCPMC7334197.

23. Li MM, Datto M, Duncavage EJ, Kulkarni S, Lindeman NI, Roy S, et al. Standards and Guidelines for the Interpretation and Reporting of Sequence Variants in Cancer: A Joint Consensus Recommendation of the Association for Molecular Pathology, American Society of Clinical Oncology, and College of American Pathologists. J Mol Diagn. 2017;19(1):4–23. doi: 10.1016/j.jmoldx.2016.10.002. PubMed PMID: 27993330; PubMed Central PMCID: PMCPMC5707196.

24. Chandrashekar P, Ahmadinejad N, Wang J, Sekulic A, Egan JB, Asmann YW, et al. Somatic selection distinguishes oncogenes and tumor suppressor genes. Bioinformatics. 2020;36(6):1712–7. doi: 10.1093/bioinformatics/btz851. PubMed PMID: 32176769; PubMed Central PMCID: PMCPMC7703750.

25. Sondka Z, Bamford S, Cole CG, Ward SA, Dunham I, Forbes SA. The COSMIC Cancer Gene Census: describing genetic dysfunction across all human cancers. Nat Rev Cancer. 2018;18(11):696–705. doi: 10.1038/s41568-018-0060-1. PubMed PMID: 30293088; PubMed Central PMCID: PMCPMC6450507.

26. Martinez-Jimenez F, Muinos F, Sentis I, Deu-Pons J, Reyes-Salazar I, Arnedo-Pac C, et al. A compendium of mutational cancer driver genes. Nat Rev Cancer. 2020;20(10):555–72. Epub 20200810. doi: 10.1038/s41568-020-0290-x. PubMed PMID: 32778778.

27. Bailey MH, Tokheim C, Porta-Pardo E, Sengupta S, Bertrand D, Weerasinghe A, et al. Comprehensive Characterization of Cancer Driver Genes and Mutations. Cell. 2018;174(4):1034–5. doi: 10.1016/j.cell.2018.07.034. PubMed PMID: 30096302; PubMed Central PMCID: PMCPMC8045146.

28. Kinnersley B, Sud A, Everall A, Cornish AJ, Chubb D, Culliford R, et al. Analysis of 10,478 cancer genomes identifies candidate driver genes and opportunities for precision oncology. Nat Genet. 2024;56(9):1868–77. Epub 20240618. doi: 10.1038/s41588-024-01785-9. PubMed PMID: 38890488; PubMed Central PMCID: PMCPMC11387197.

29. McLaren W, Gil L, Hunt SE, Riat HS, Ritchie GR, Thormann A, et al. The Ensembl Variant Effect Predictor. Genome Biol. 2016;17(1):122. Epub 20160606. doi: 10.1186/s13059-016-0974-4. PubMed PMID: 27268795; PubMed Central PMCID: PMCPMC4893825.

30. Trexler M, Banyai L, Kerekes K, Patthy L. Evolution of termination codons of proteins and the TAG-TGA paradox. Sci Rep. 2023;13(1):14294. Epub 20230831. doi: 10.1038/s41598-023-41410-z. PubMed PMID: 37653005; PubMed Central PMCID: PMCPMC10471768.

31. Saier MH, Jr. Understanding the Genetic Code. J Bacteriol. 2019;201(15). Epub 20190710. doi: 10.1128/JB.00091-19. PubMed PMID: 31010904; PubMed Central PMCID: PMCPMC6620406.

32. Burset M, Seledtsov IA, Solovyev VV. Analysis of canonical and non-canonical splice sites in mammalian genomes. Nucleic Acids Research. 2000;28(21):4364–75. doi: 10.1093/nar/28.21.4364.

33. Hodel KP, Sun MJS, Ungerleider N, Park VS, Williams LG, Bauer DL, et al. POLE Mutation Spectra Are Shaped by the Mutant Allele Identity, Its Abundance, and Mismatch Repair Status. Mol Cell. 2020;78(6):1166–77 e6. Epub 20200603. doi: 10.1016/j.molcel.2020.05.012. PubMed PMID: 32497495; PubMed Central PMCID: PMCPMC8177757.

34. Leon-Castillo A, Gilvazquez E, Nout R, Smit VT, McAlpine JN, McConechy M, et al. Clinicopathological and molecular characterisation of ’multiple-classifier’ endometrial carcinomas. J Pathol. 2020;250(3):312–22. Epub 20200112. doi: 10.1002/path.5373. PubMed PMID: 31829447; PubMed Central PMCID: PMCPMC7065184.

35. Serrano Colome C, Canal Anton O, Seplyarskiy V, Weghorn D. Mutational signature decomposition with deep neural networks reveals origins of clock-like processes and hypoxia dependencies. bioRxiv. 2023. doi: 10.1101/2023.12.06.570467.

36. Jia P, Zhao Z. Characterization of Tumor-Suppressor Gene Inactivation Events in 33 Cancer Types. Cell Rep. 2019;26(2):496–506 e3. doi: 10.1016/j.celrep.2018.12.066. PubMed PMID: 30625331; PubMed Central PMCID: PMCPMC7375892.

37. Singer-Berk M, Gudmundsson S, Baxter S, Seaby EG, England E, Wood JC, et al. Advanced variant classification framework reduces the false positive rate of predicted loss-of-function variants in population sequencing data. Am J Hum Genet. 2023;110(9):1496–508. Epub 20230825. doi: 10.1016/j.ajhg.2023.08.005. PubMed PMID: 37633279; PubMed Central PMCID: PMCPMC10502856.

38. MacArthur DG, Balasubramanian S, Frankish A, Huang N, Morris J, Walter K, et al. A Systematic Survey of Loss-of-Function Variants in Human Protein-Coding Genes. Science. 2012;335(335):823–8. doi: 10.1126/science.1215040.

39. Guez J, Goodrich JK, Moldovan MA, Chao KR, Kar P, Panchal R, et al. Integrating 730,947 exome sequences with clinical literature improves gene discovery. medRxiv. 2026. Epub 20260325. doi: 10.64898/2026.03.23.26349081. PubMed PMID: 41929314; PubMed Central PMCID: PMCPMC13042128.

40. Cummings BB, Karczewski KJ, Kosmicki JA, Seaby EG, Watts NA, Singer-Berk M, et al. Transcript expression-aware annotation improves rare variant interpretation. Nature. 2020;581(7809):452–8. Epub 20200527. doi: 10.1038/s41586-020-2329-2. PubMed PMID: 32461655; PubMed Central PMCID: PMCPMC7334198.

41. Aggarwala V, Voight BF. An expanded sequence context model broadly explains variability in polymorphism levels across the human genome. Nat Genet. 2016;48(4):349–55. Epub 20160215. doi: 10.1038/ng.3511. PubMed PMID: 26878723; PubMed Central PMCID: PMCPMC4811712.

42. Polak P, Karlic R, Koren A, Thurman R, Sandstrom R, Lawrence M, et al. Cell-of-origin chromatin organization shapes the mutational landscape of cancer. Nature. 2015;518(7539):360–4. doi: 10.1038/nature14221. PubMed PMID: 25693567; PubMed Central PMCID: PMCPMC4405175.

43. Tomkova M, Tomek J, Kriaucionis S, Schuster-Bockler B. Mutational signature distribution varies with DNA replication timing and strand asymmetry. Genome Biol. 2018;19(1):129. Epub 20180910. doi: 10.1186/s13059-018-1509-y. PubMed PMID: 30201020; PubMed Central PMCID: PMCPMC6130095.

44. Poulsgaard GA, Sorensen SG, Juul RI, Nielsen MM, Pedersen JS. Sequence dependencies and mutation rates of localized mutational processes in cancer. Genome Med. 2023;15(1):63. Epub 20230817. doi: 10.1186/s13073-023-01217-z. PubMed PMID: 37592287; PubMed Central PMCID: PMCPMC10436389.

45. Haradhvala NJ, Polak P, Stojanov P, Covington KR, Shinbrot E, Hess JM, et al. Mutational Strand Asymmetries in Cancer Genomes Reveal Mechanisms of DNA Damage and Repair. Cell. 2016;164(3):538–49. Epub 20160121. doi: 10.1016/j.cell.2015.12.050. PubMed PMID: 26806129; PubMed Central PMCID: PMCPMC4753048.

46. Viel A, Bruselles A, Meccia E, Fornasarig M, Quaia M, Canzonieri V, et al. A Specific Mutational Signature Associated with DNA 8-Oxoguanine Persistence in MUTYH-defective Colorectal Cancer. EBioMedicine. 2017;20:39–49. Epub 20170413. doi: 10.1016/j.ebiom.2017.04.022. PubMed PMID: 28551381; PubMed Central PMCID: PMCPMC5478212.

47. Castro-Giner F, Ratcliffe P, Tomlinson I. The mini-driver model of polygenic cancer evolution. Nat Rev Cancer. 2015;15(11):680–5. Epub 20151012. doi: 10.1038/nrc3999. PubMed PMID: 26456849.

48. Martincorena I, Raine KM, Gerstung M, Dawson KJ, Haase K, Van Loo P, et al. Universal Patterns of Selection in Cancer and Somatic Tissues. Cell. 2017;171(5):1029–41 e21. Epub 20171019. doi: 10.1016/j.cell.2017.09.042. PubMed PMID: 29056346; PubMed Central PMCID: PMCPMC5720395.

49. Fang H, Barbour JA, Poulos RC, Katainen R, Aaltonen LA, Wong JWH. Mutational processes of distinct POLE exonuclease domain mutants drive an enrichment of a specific TP53 mutation in colorectal cancer. PLoS Genet. 2020;16(2):e1008572. Epub 20200203. doi: 10.1371/journal.pgen.1008572. PubMed PMID: 32012149; PubMed Central PMCID: PMCPMC7018097.

50. Blair LM, Juan JM, Sebastian L, Tran VB, Nie W, Wall GD, et al. Oncogenic context shapes the fitness landscape of tumor suppression. Nat Commun. 2023;14(1):6422. Epub 20231012. doi: 10.1038/s41467-023-42156-y. PubMed PMID: 37828026; PubMed Central PMCID: PMCPMC10570323.

51. Calvet F, Blanco Martinez-Illescas R, Muinos F, Tretiakova M, Latorre-Esteves ES, Fredrickson J, et al. Sex and smoking bias in the selection of somatic mutations in human bladder. Nature. 2025;647(8089):436–44. Epub 20251008. doi: 10.1038/s41586-025-09521-x. PubMed PMID: 41062697; PubMed Central PMCID: PMCPMC12611770.

52. Bolton KL, Ptashkin RN, Gao T, Braunstein L, Devlin SM, Kelly D, et al. Cancer therapy shapes the fitness landscape of clonal hematopoiesis. Nat Genet. 2020;52(11):1219–26. Epub 20201026. doi: 10.1038/s41588-020-00710-0. PubMed PMID: 33106634; PubMed Central PMCID: PMCPMC7891089.

53. Sidransky D, von Eschenbach A, Tsai YC, Jones P, Summerhayes I, Marshall F, et al. Identification of p53 gene mutations in bladder cancers and urine samples. Science. 1991;252(5006):706–9. doi: 10.1126/science.2024123.

54. Chatterjee D, Heeamoni SA, Sultana T, Mou SI, Mostofa MA, Hossain MA, et al. Delineating the mechanistic relevance of the TP53 gene and its mutational impact on gene expression and patients’ survival in bladder cancer. Heliyon. 2024;10(10):e31286. Epub 20240515. doi: 10.1016/j.heliyon.2024.e31286. PubMed PMID: 38803860; PubMed Central PMCID: PMCPMC11129003.

55. Wang C, Ge Q, Zhang Q, Chen Z, Hu J, Li F, et al. Targeted p53 activation by saRNA suppresses human bladder cancer cells growth and metastasis. J Exp Clin Cancer Res. 2016;35:53. Epub 20160325. doi: 10.1186/s13046-016-0329-8. PubMed PMID: 27012825; PubMed Central PMCID: PMCPMC4807596.

56. Jung J, Liao H, Coker SA, Liang H, Hancock JF, Denicourt C, et al. p53 mitigates the effects of oncogenic HRAS in urothelial cells via the repression of MCOLN1. iScience. 2021;24(7):102701. Epub 20210609. doi: 10.1016/j.isci.2021.102701. PubMed PMID: 34222845; PubMed Central PMCID: PMCPMC8243020.

57. Karlsson K, Przybilla MJ, Kotler E, Khan A, Xu H, Karagyozova K, et al. Deterministic evolution and stringent selection during preneoplasia. Nature. 2023;618(7964):383–93. Epub 20230531. doi: 10.1038/s41586-023-06102-8. PubMed PMID: 37258665; PubMed Central PMCID: PMCPMC10247377.

58. Ohtsuka J, Oshima H, Ezawa I, Abe R, Oshima M, Ohki R. Functional loss of p53 cooperates with the in vivo microenvironment to promote malignant progression of gastric cancers. Sci Rep. 2018;8(1):2291. Epub 20180202. doi: 10.1038/s41598-018-20572-1. PubMed PMID: 29396430; PubMed Central PMCID: PMCPMC5797237.

59. Gao YB, Chen ZL, Li JG, Hu XD, Shi XJ, Sun ZM, et al. Genetic landscape of esophageal squamous cell carcinoma. Nat Genet. 2014;46(10):1097–102. Epub 20140824. doi: 10.1038/ng.3076. PubMed PMID: 25151357.

60. North S, Pluquet O, Maurici D, El Ghissassi F, Hainaut P. Restoration of wild-type conformation and activity of a temperature-sensitive mutant of p53 (p53V272M) by the cytoprotective aminothiol WR1065 in the esophageal cancer cell line TE-1. Molecular Carcinogenesis. 2002;33(3):181–8. doi: 10.1002/mc.10038.

61. Wang J, Du J, Luo X, Guo L, Liu Y, Zhou J, et al. A platform of functional studies of ESCC-associated gene mutations identifies the roles of TGFBR2 in ESCC progression and metastasis. Cell Rep. 2024;43(11):114952. Epub 20241110. doi: 10.1016/j.celrep.2024.114952. PubMed PMID: 39527477.

62. Cancer Genome Atlas N. Comprehensive genomic characterization of head and neck squamous cell carcinomas. Nature. 2015;517(7536):576–82. doi: 10.1038/nature14129. PubMed PMID: 25631445; PubMed Central PMCID: PMCPMC4311405.

63. de Bakker T, Journe F, Descamps G, Saussez S, Dragan T, Ghanem G, et al. Restoring p53 Function in Head and Neck Squamous Cell Carcinoma to Improve Treatments. Front Oncol. 2021;11:799993. Epub 20220106. doi: 10.3389/fonc.2021.799993. PubMed PMID: 35071005; PubMed Central PMCID: PMCPMC8770810.

64. Cancer Genome Atlas Research Network. Electronic address wbe, Cancer Genome Atlas Research N. Comprehensive and Integrative Genomic Characterization of Hepatocellular Carcinoma. Cell. 2017;169(7):1327–41 e23. doi: 10.1016/j.cell.2017.05.046. PubMed PMID: 28622513; PubMed Central PMCID: PMCPMC5680778.

65. Xue W, Zender L, Miething C, Dickins RA, Hernando E, Krizhanovsky V, et al. Senescence and tumour clearance is triggered by p53 restoration in murine liver carcinomas. Nature. 2007;445(7128):656–60. Epub 20070124. doi: 10.1038/nature05529. PubMed PMID: 17251933; PubMed Central PMCID: PMCPMC4601097.

66. Kato T, Murata D, Anders RA, Sesaki H, Iijima M. Nuclear PTEN and p53 suppress stress-induced liver cancer through distinct mechanisms. Biochem Biophys Res Commun. 2021;549:83–90. Epub 20210302. doi: 10.1016/j.bbrc.2021.02.093. PubMed PMID: 33667713; PubMed Central PMCID: PMCPMC7995232.

67. Cancer Genome Atlas Research N. Integrated genomic analyses of ovarian carcinoma. Nature. 2011;474(7353):609–15. Epub 20110629. doi: 10.1038/nature10166. PubMed PMID: 21720365; PubMed Central PMCID: PMCPMC3163504.

68. Perets R, Wyant GA, Muto KW, Bijron JG, Poole BB, Chin KT, et al. Transformation of the fallopian tube secretory epithelium leads to high-grade serous ovarian cancer in Brca;Tp53;Pten models. Cancer Cell. 2013;24(6):751–65. doi: 10.1016/j.ccr.2013.10.013. PubMed PMID: 24332043; PubMed Central PMCID: PMCPMC3917315.

69. Cancer Genome Atlas Research Network. Electronic address aadhe, Cancer Genome Atlas Research N. Integrated Genomic Characterization of Pancreatic Ductal Adenocarcinoma. Cancer Cell. 2017;32(2):185–203 e13. doi: 10.1016/j.ccell.2017.07.007. PubMed PMID: 28810144; PubMed Central PMCID: PMCPMC5964983.

70. Bouvet M, Bold RJ, Lee J, Evans DB, Abbruzzese JL, Chiao PJ, et al. Adenovirus-mediated wild-typep53 tumor suppressor gene therapy induces apoptosis and suppresses growth of human pancreatic cancer. Annals of Surgical Oncology. 1998;5(8):681–8.

71. Mello SS, Flowers BM, Mazur PK, Lee JJ, Muller F, Denny SK, et al. Multifaceted role for p53 in pancreatic cancer suppression. Proc Natl Acad Sci U S A. 2023;120(10):e2211937120. Epub 20230227. doi: 10.1073/pnas.2211937120. PubMed PMID: 36848578; PubMed Central PMCID: PMCPMC10013849.

72. Davis CF, Ricketts CJ, Wang M, Yang L, Cherniack AD, Shen H, et al. The somatic genomic landscape of chromophobe renal cell carcinoma. Cancer Cell. 2014;26(3):319–30. Epub 20140821. doi: 10.1016/j.ccr.2014.07.014. PubMed PMID: 25155756; PubMed Central PMCID: PMCPMC4160352.

73. Yang Y, Vocke CD, Ricketts CJ, Wei D, Padilla-Nash HM, Lang M, et al. Genomic and metabolic characterization of a chromophobe renal cell carcinoma cell line model (UOK276). Genes Chromosomes Cancer. 2017;56(10):719–29. Epub 20170724. doi: 10.1002/gcc.22476. PubMed PMID: 28736828; PubMed Central PMCID: PMCPMC5561006.

74. Cancer Genome Atlas Research Network. Electronic address edsc, Cancer Genome Atlas Research N. Comprehensive and Integrated Genomic Characterization of Adult Soft Tissue Sarcomas. Cell. 2017;171(4):950–65 e28. doi: 10.1016/j.cell.2017.10.014. PubMed PMID: 29100075; PubMed Central PMCID: PMCPMC5693358.

75. Zhang L, Yu D, Hu M, Xiong S, Lang A, Ellis LM, et al. Wild-type p53 suppresses angiogenesis in human leiomyosarcoma and synovial sarcoma by transcriptional suppression of vascular endothelial growth factor expression. Cancer Research. 2000;60(13).

76. Cancer Genome Atlas Research N. Comprehensive genomic characterization of squamous cell lung cancers. Nature. 2012;489(7417):519–25. Epub 20120909. doi: 10.1038/nature11404. PubMed PMID: 22960745; PubMed Central PMCID: PMCPMC3466113.

77. Ogden J, Sellers R, Sahoo S, Oojageer A, Chaturvedi A, Dive C, et al. A human model to deconvolve genotype-phenotype causations in lung squamous cell carcinoma. Nat Commun. 2025;16(1):3215. Epub 20250404. doi: 10.1038/s41467-025-58343-y. PubMed PMID: 40185723; PubMed Central PMCID: PMCPMC11971459.

78. Multiple mechanisms of p16INK4A inactivation in non-small cell lung cancer cell lines, 55 (1995).

79. Calbó J, Marotta M, Cascalló M, Roig JM, Gelpí JL, Fueyo J, et al. Adenovirus-mediated wt-p16 reintroduction induces cell cycle arrest or apoptosis in pancreatic cancer. Cancer Gene Therapy. 2001;8(10):740–50. doi: 10.1038/sj.cgt.7700374.

80. Cancer Genome Atlas Research N, Analysis Working Group: Asan U, Agency BCC, Brigham, Women’s H, Broad I, et al. Integrated genomic characterization of oesophageal carcinoma. Nature. 2017;541(7636):169–75. Epub 20170104. doi: 10.1038/nature20805. PubMed PMID: 28052061; PubMed Central PMCID: PMCPMC5651175.

81. Zhou X, Suzuki H, Lei J, Cole K, Yin J, Suzuki V, et al. Growth suppression of esophageal cancer cells by p16INK4 and p15INK4B in vitro. The Cancer Journal from Scientific American. 1996;2(4):221–4.

82. Schrump DS, Chen GA, Consuli U, Jin X, Roth JA. Inhibition of esophageal cancer proliferation by adenovirally mediated delivery of p16INK4. Cancer Gene Therapy. 1996;3(6):357–64.

83. Mudge JM, Carbonell-Sala S, Diekhans M, Martinez JG, Hunt T, Jungreis I, et al. GENCODE 2025: reference gene annotation for human and mouse. Nucleic Acids Res. 2025;53(D1):D966–D75. doi: 10.1093/nar/gkae1078. PubMed PMID: 39565199; PubMed Central PMCID: PMCPMC11701607.

84. Casper J, Speir ML, Raney BJ, Perez G, Nassar LR, Lee CM, et al. The UCSC Genome Browser database: 2026 update. Nucleic Acids Res. 2026;54(D1):D1331–D5. doi: 10.1093/nar/gkaf1250. PubMed PMID: 41251146; PubMed Central PMCID: PMCPMC12807699.

85. Cerami E, Gao J, Dogrusoz U, Gross BE, Sumer SO, Aksoy BA, et al. The cBio cancer genomics portal: an open platform for exploring multidimensional cancer genomics data. Cancer Discov. 2012;2(5):401–4. doi: 10.1158/2159-8290.CD-12-0095. PubMed PMID: 22588877; PubMed Central PMCID: PMCPMC3956037.

86. Gao J, Aksoy BA, Dogrusoz U, Dresdner G, Gross B, Sumer SO, et al. Integrative analysis of complex cancer genomics and clinical profiles using the cBioPortal. Science Signaling. 2013;6(269):pl1. doi: 10.1126/scisignal.2004088.

