## Supporting Figures for "Interaction between mutational processes and coding sequences drive enrichments of specific loss-of-function mutations in tumor suppressor genes"

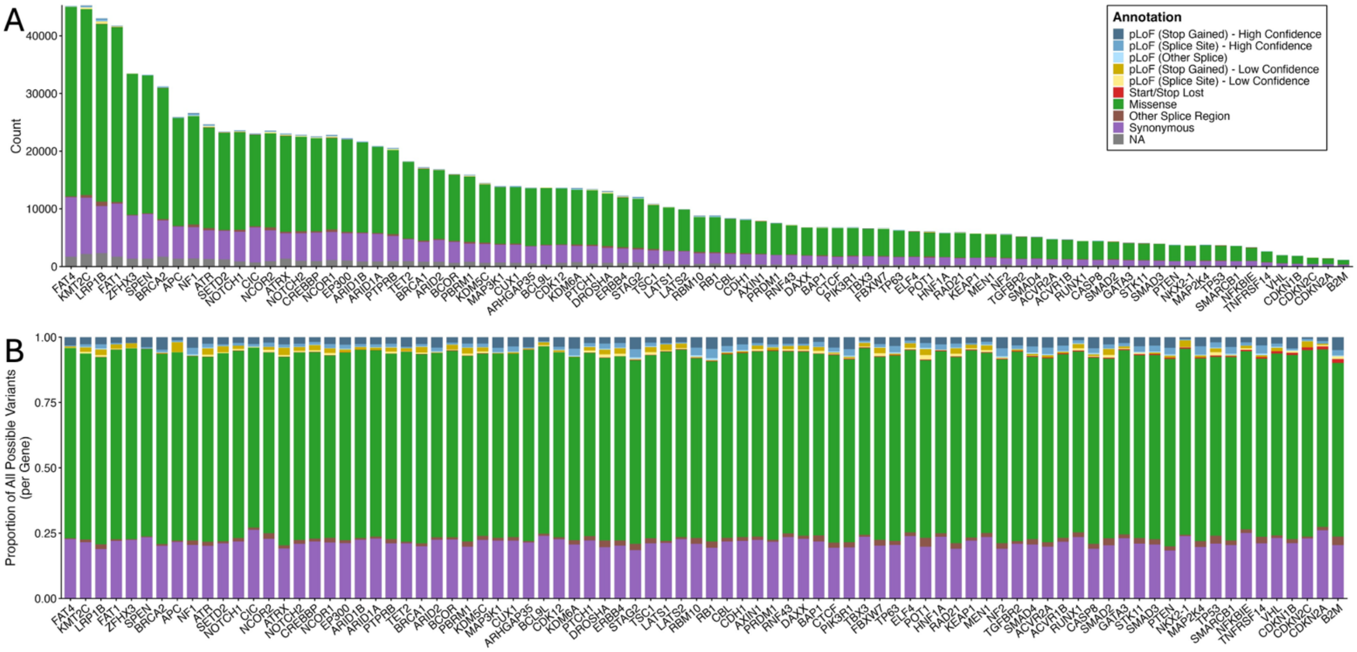


**S1 Fig. Functional annotation of all possible single-nucleotide variants across the 84 analyzed tumor suppressor genes.**
Total counts (A) and within-gene proportions (B) of possible variants in each functional annotation class across genes. Only high-confidence pLoF variants were retained for subsequent analyses.

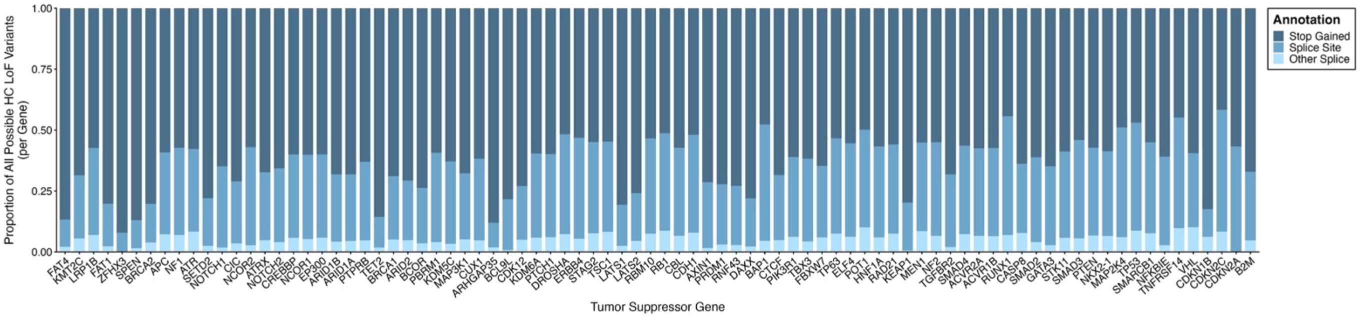



**S2 Fig. Within-gene proportions of different classes of high-confidence pLoF variants across 84 tumor suppressor genes.**
The within-gene relative proportions of high-confidence stop-gain, splice-site, and other splice disrupting pLoF variants in each of the 84 tumor suppressor genes analyzed are shown.

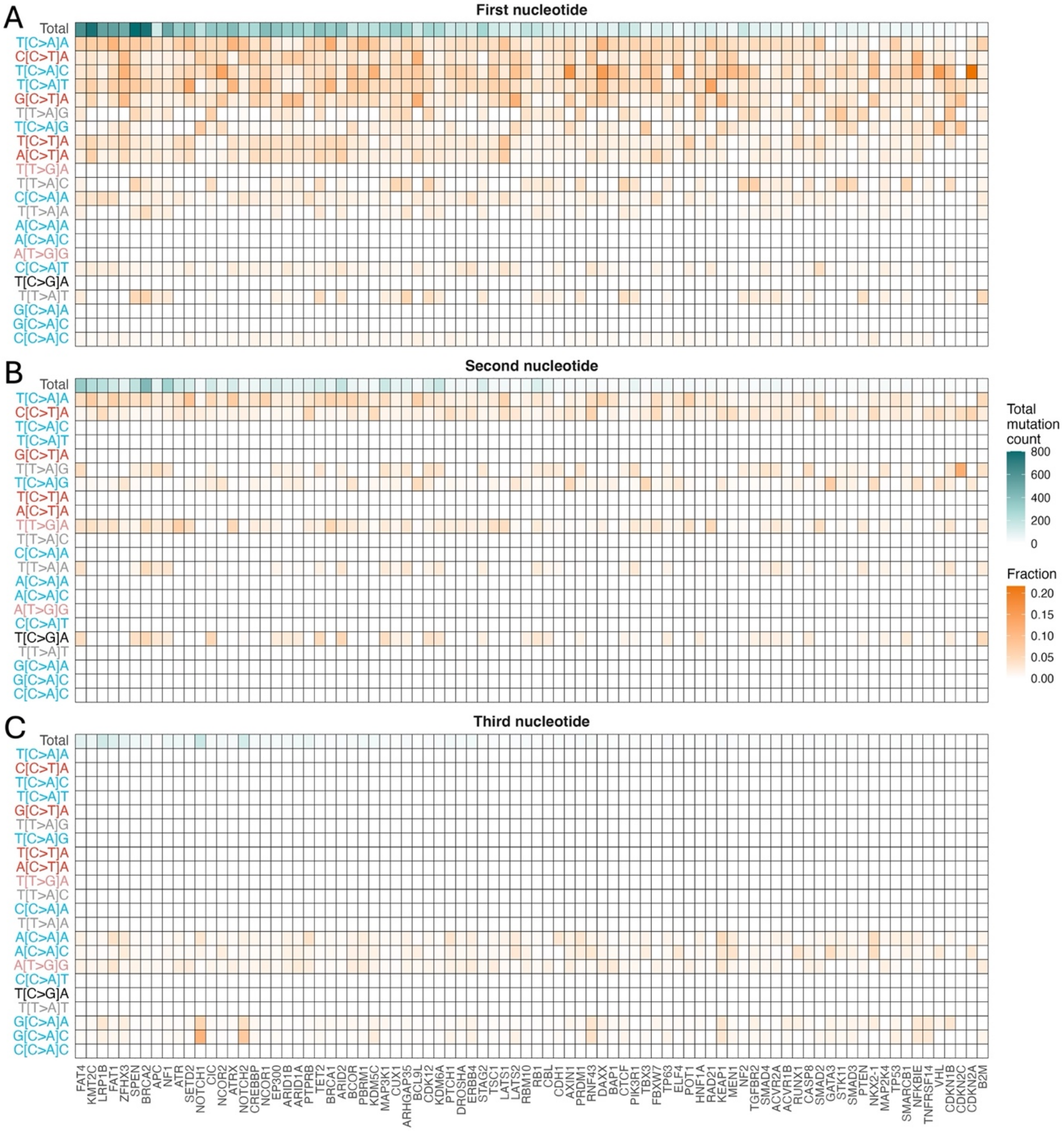


**S3 Fig. Most of the top 22 stop-gain pLoF mutation types occur at the first nucleotide of the codon.**

Distribution of potential stop-gain pLoF mutations across the 84 tumor suppressor genes according to codon position and trinucleotide mutation type. Heatmaps show mutations at the first (A), second (B), and third (C) codon positions. Columns represent genes, and rows represent the top 22 trinucleotide mutation types accounting for 80% of potential stop-gain mutations. The top teal row indicates the total number of potential stop-gain mutations at each codon position per gene. Orange shading indicates the fraction of each gene’s potential stop-gain mutations attributable to each trinucleotide mutation type.

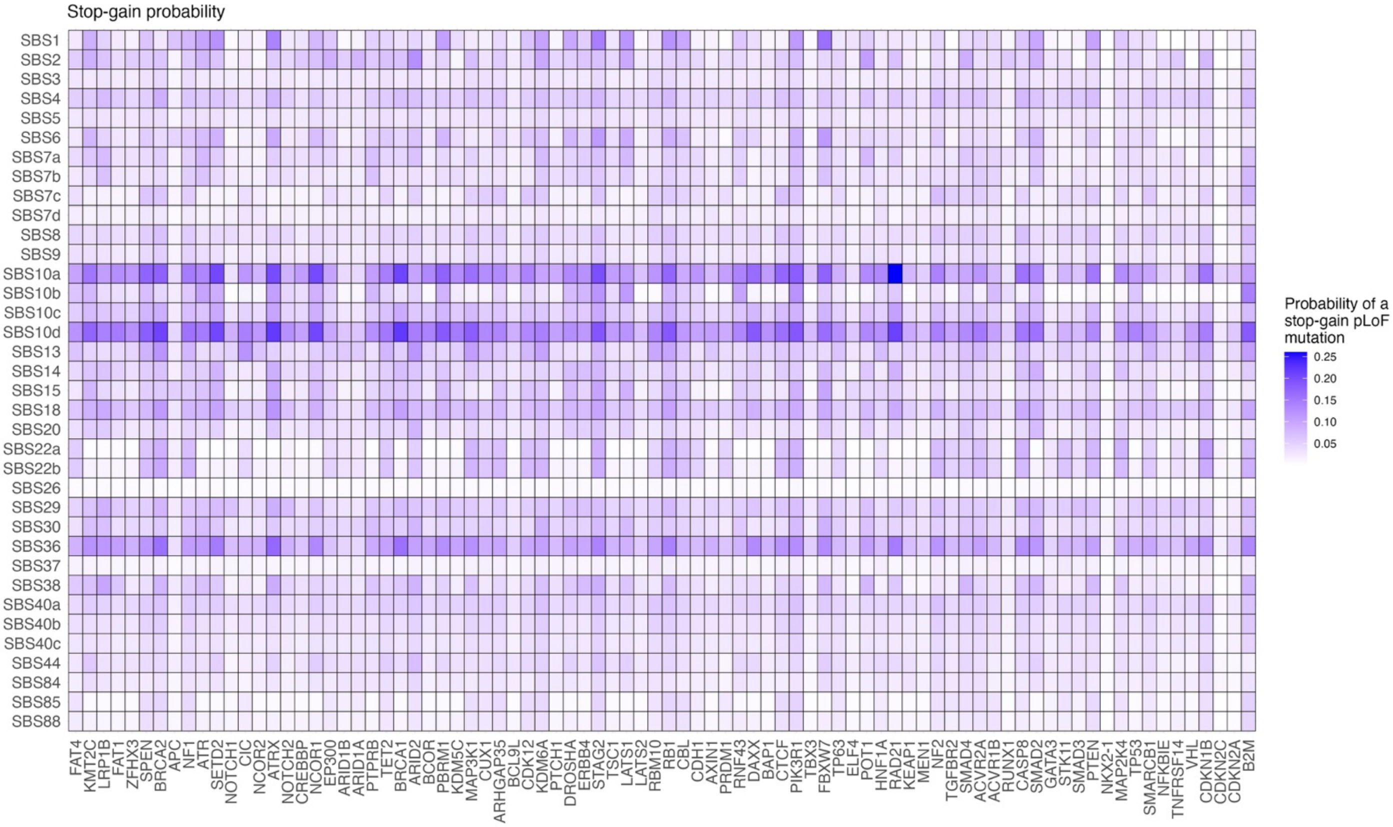


**S4 Fig. Stop-gain susceptibility across tumor suppressor genes under COSMIC SBS mutational signatures.**
For each gene-signature pair, stop-gain susceptibility (of the gene) or stop-gain propensity (of the signature) is defined as the probability that a random mutation in the gene’s CDS and plus 10bps flanking each exon, generated according to the signature’s trinucleotide mutation profile, produces a stop-gain pLoF variant.

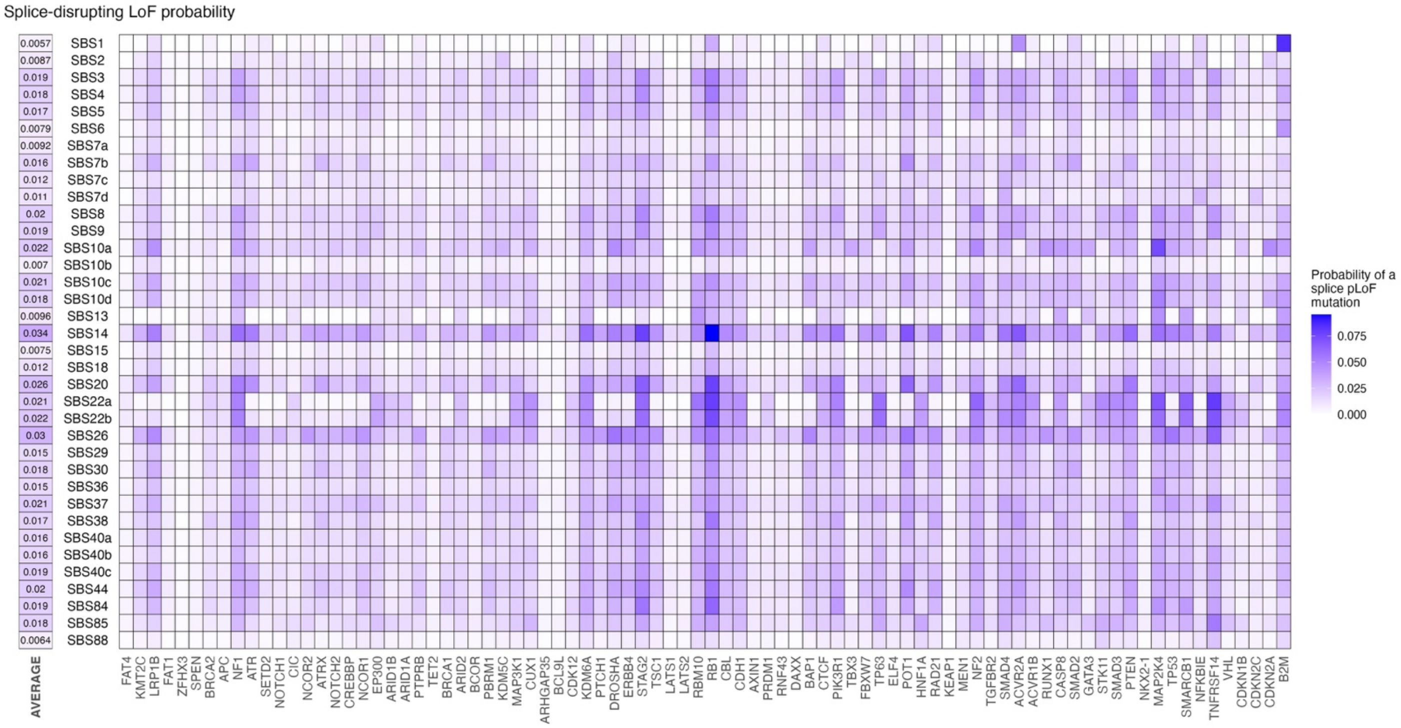


**S5 Fig. Splice-disrupting pLoF susceptibility across tumor suppressor genes under COSMIC SBS mutational signatures.**
For each gene–signature pair, splice-disrupting pLoF susceptibility (of the gene) or propensity (of the signature) is defined as the probability that a random mutation in the gene’s CDS and plus 10bps flanking each exon, generated according to the signature’s trinucleotide mutation profile, produces a splice-disrupting pLoF variant, encompassing both splice-site and other splice-disrupting pLoF variants. The leftmost column indicates each signature’s mean splice-disrupting pLoF propensity across the 84 tumor suppressor genes.

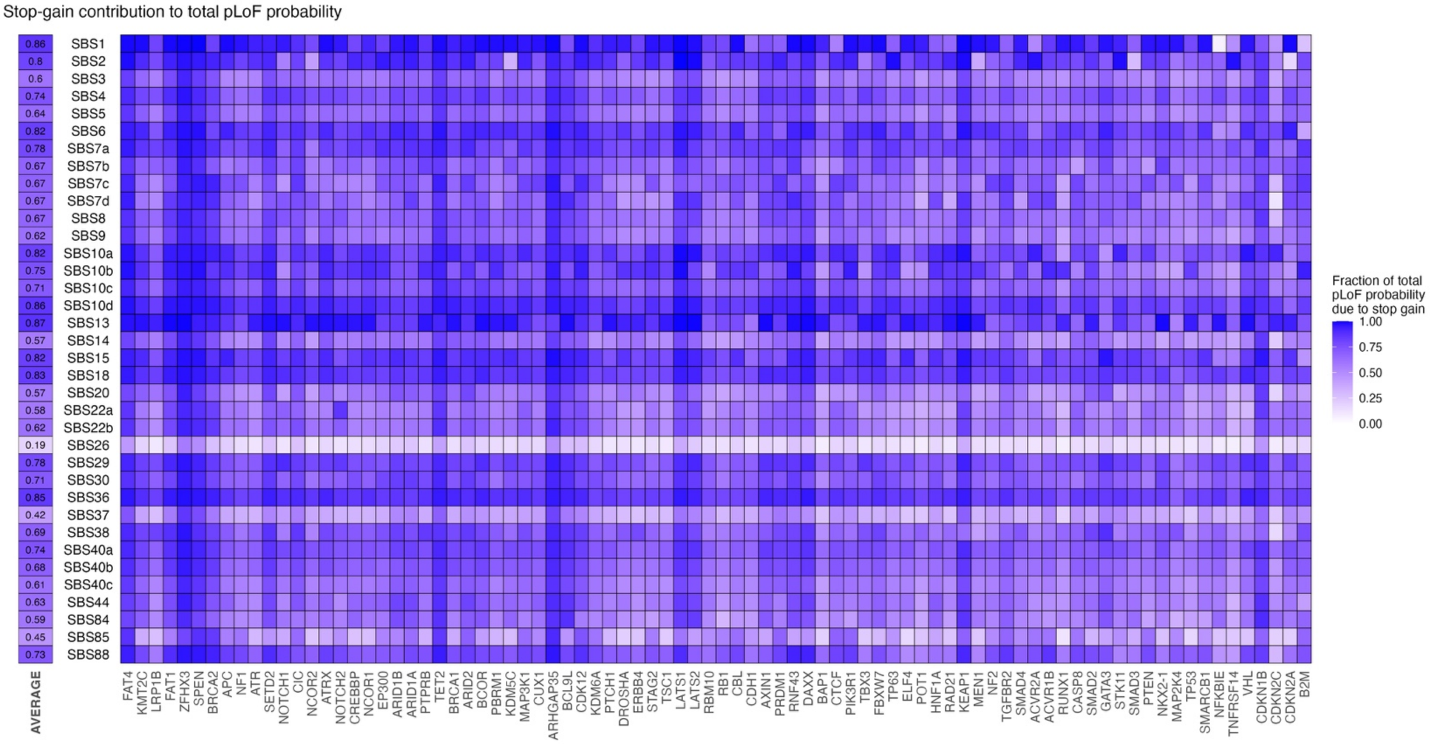


**S6 Fig. Contribution of stop-gain mutations to total pLoF susceptibility across tumor suppressor genes under COSMIC SBS mutational signatures.**
Columns represent individual tumor suppressor genes, and rows represent mutational signatures. For each pair of gene and signature, the stop-gain contribution is defined as the fraction of total pLoF susceptibility (of the gene) or propensity (of the signature) attributable to stop-gain mutations, with total pLoF encompassing both stop-gain and splice-disrupting pLoF mutations. The leftmost column indicates the mean stop-gain contribution across the 84 tumor suppressor genes for each signature. For most signatures, stop-gain mutations account for the majority of total pLoF propensity, although their relative contribution varies among genes.

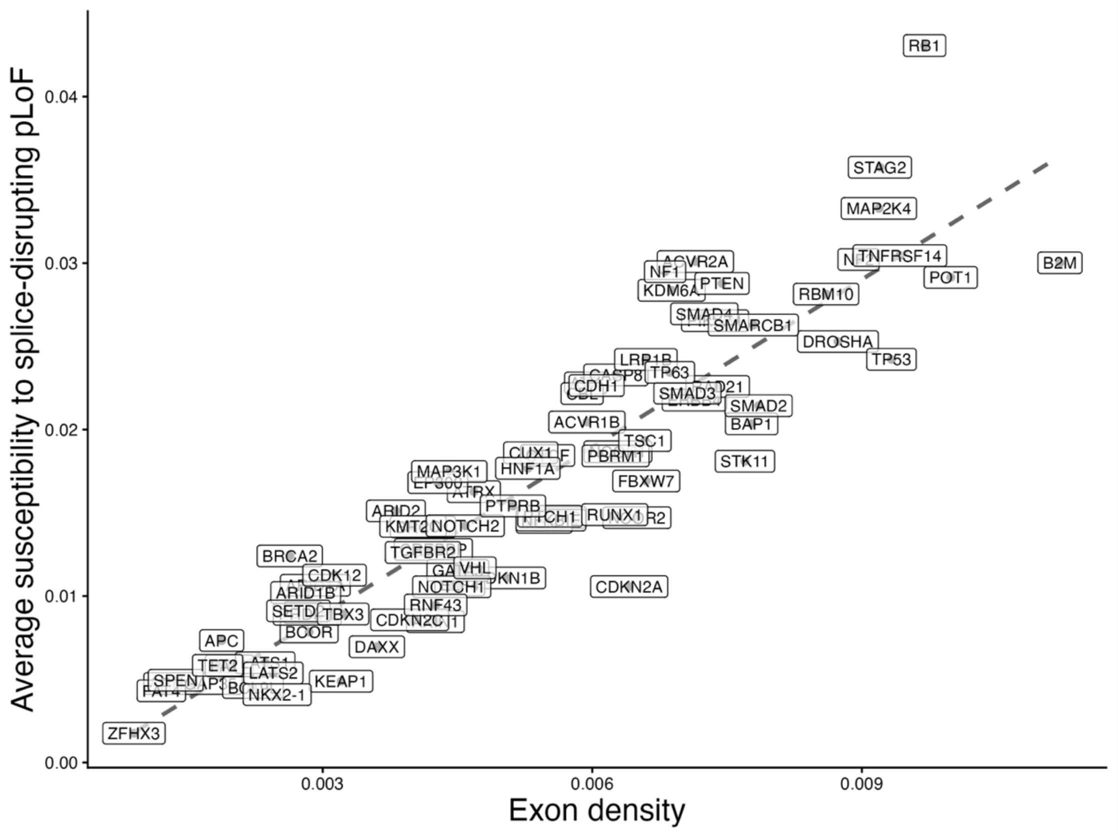


**S7 Fig. Exon density is strongly associated with variation in average splice-disrupting susceptibility across genes.**
Each point represents a tumor suppressor gene, with its average splice-disrupting susceptibility across the mutational signatures plotted against with exon density (exon count/CDS length). The dashed line indicates the linear regression fit ($R^2 = 0.82$, $p = 1.1 \times 10^{-32}$).

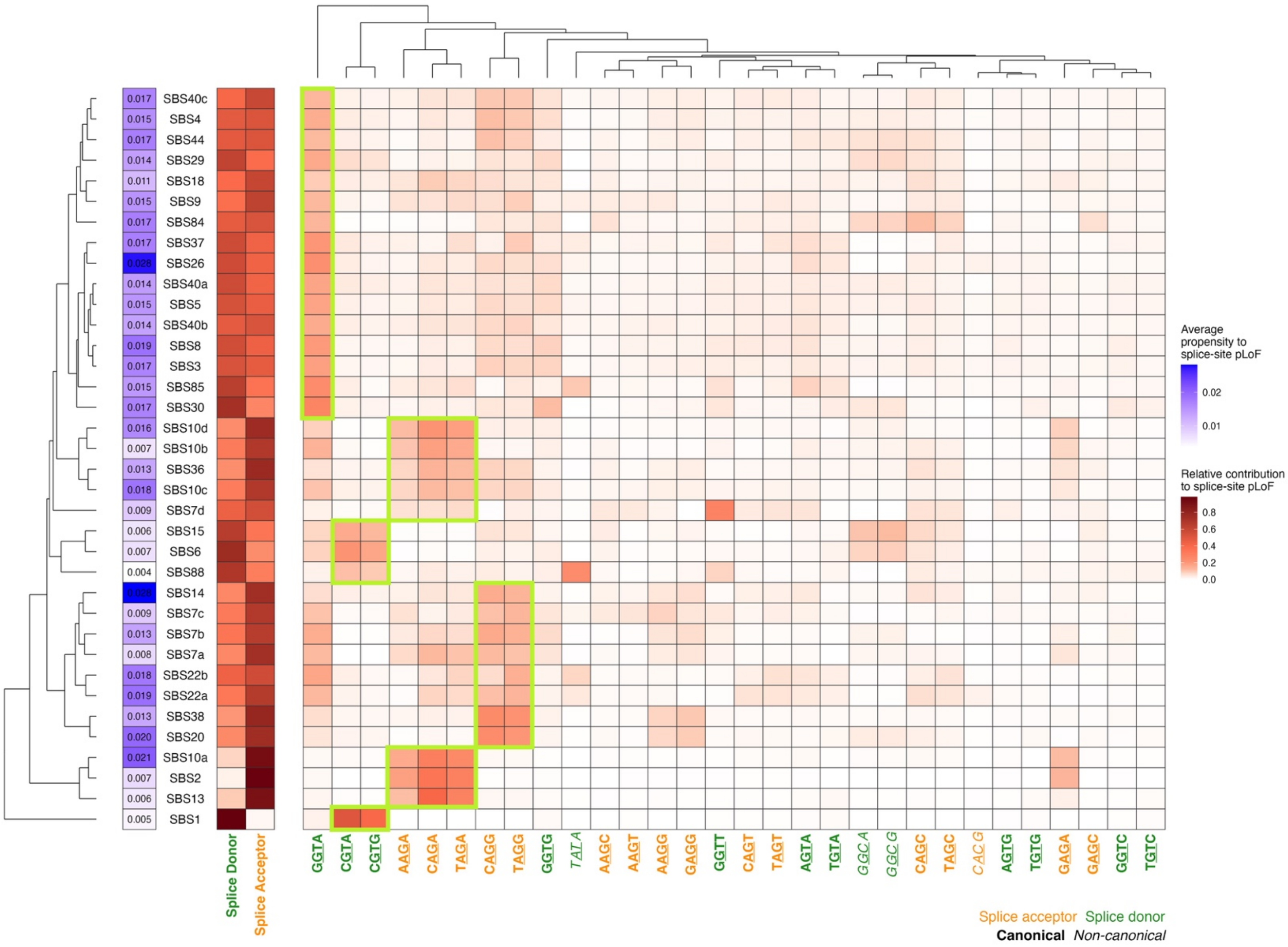


**S8 Fig. COSMIC SBS mutational signatures differ in splice-site propensity and the preferred splice-site sequence contexts.**
The leftmost column shows the average splice-site propensity of selected COSMIC SBS signatures across 84 tumor suppressor genes (blue intensity), defined as the probability that a signature-generated mutation in a gene’s CDS causes splice-site pLoF. The two adjacent columns show the relative contributions of splice donor and acceptor sites, while the rightmost heatmap shows contributions of individual splice-site 4-mer contexts (red intensity). Each 4-mer comprises the core splice-site dinucleotide and its flanking nucleotides. Donor and acceptor 4-mers are labeled in green and orange, respectively; canonical contexts are bolded, non-canonical contexts italicized, and core dinucleotides underlined. Neon green outlines highlight 4-mer blocks distinguishing major signature clusters. Rows (SBS signatures) and columns (4-mer contexts) were independently hierarchically clustered by their relative contribution profiles.

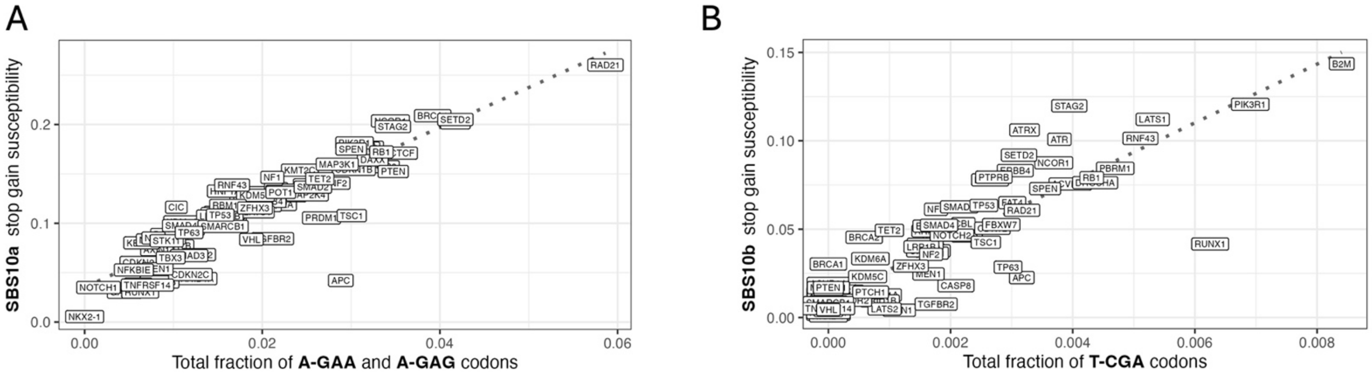


**S9 Fig. Stop-gain susceptibility to SBS10a and SBS10b is associated with specific stopogenic 4-mer contexts.**

**(A)** Each point represents one tumor suppressor gene, with the combined fraction of A-GAA and A-GAG 4-mer contexts on the x-axis and SBS10a stop-gain susceptibility on the y-axis. Stepwise multivariable linear regression identified A-GAA ($\beta=4.1$, $p=1.8x10^{-14}$) and A-GAG ($\beta=3.2$, $p=3.0x10^{-6}$) fractions as significant predictors of SBS10a stop-gain susceptibility. The combined fraction of these two 4-mer contexts is positively associated with SBS10a stop-gain susceptibility ($R^2=0.80$).

**(B)** As in (A), but for SBS10b and T-CGA. Stepwise multivariable linear regression identified T-CGA fraction as the strongest predictor of SBS10b stop-gain susceptibility ($\beta = 15.4$, $p < 2.2 \times 10^{-16}$, $R^2 = 0.77$).

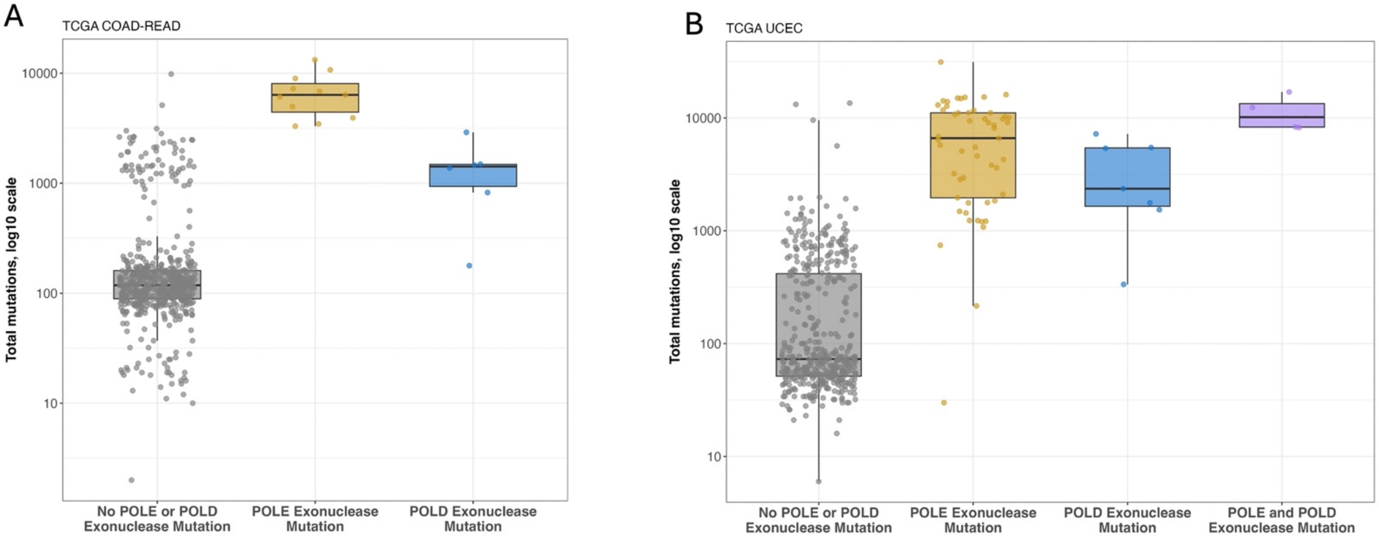


**S10 Fig. *POLE* and *POLD1* exonuclease domain-mutant TCGA COAD-READ and UCEC tumors are hypermutated.**

Total somatic mutation counts in TCGA COAD-READ (A) and UCEC (B) tumors, stratified by exonuclease domain mutation status: neither *POLE* nor *POLD1* mutated, *POLE* only, *POLD1* only, or both mutated. Each point represents a tumor sample, with mutation counts plotted on a log10 scale. Tumors with *POLE* and/or *POLD1* exonuclease domain mutations exhibit substantially higher mutation burdens than those without.

### COAD-READ

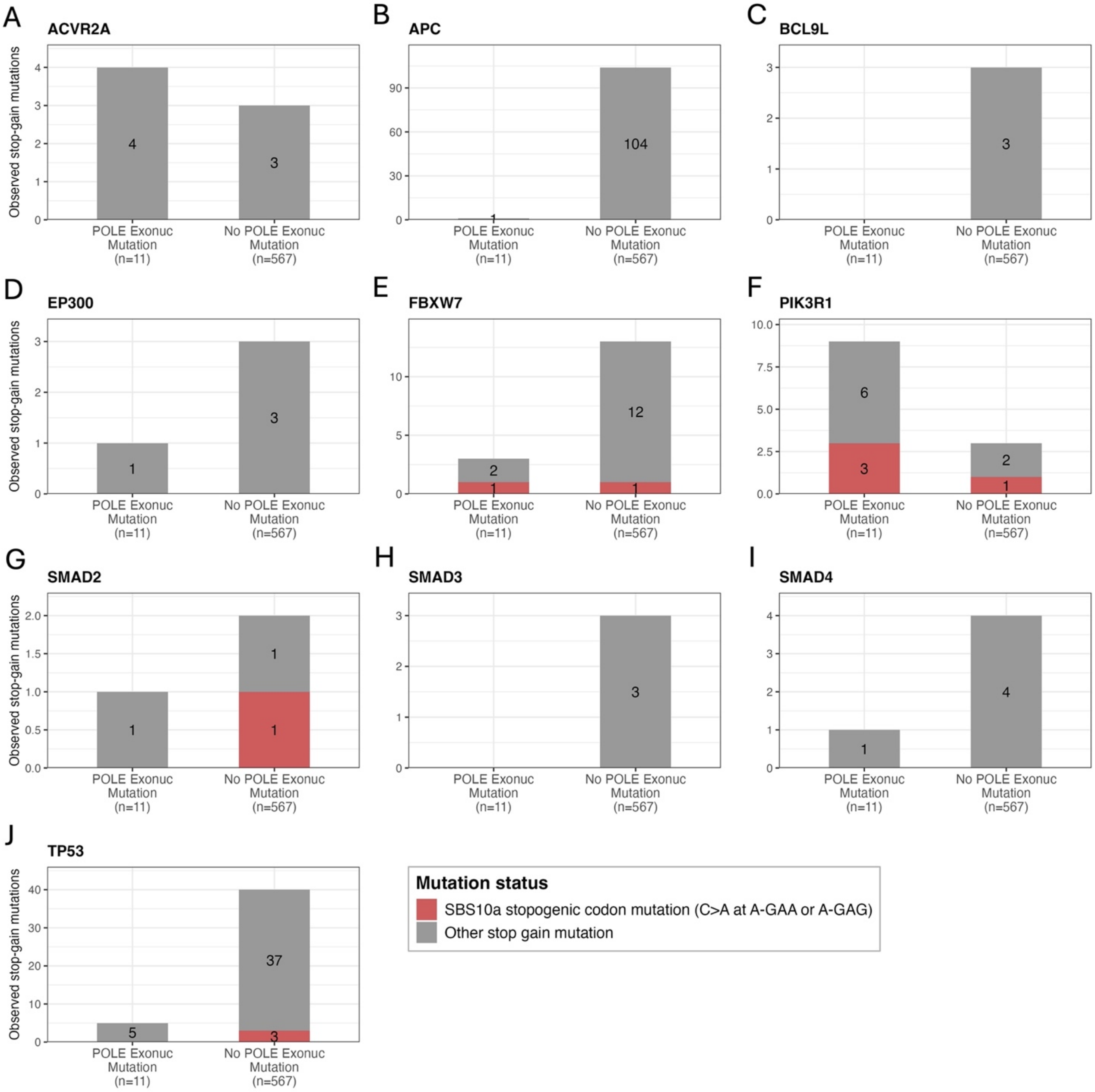


**S11 Fig. SBS10a-preferred stop-gain pLoF mutations in individual tumor suppressor genes in TCGA COAD-READ tumors with or without *POLE* exonuclease domain mutations.**

Observed stop-gain pLoF mutations in individual tumor suppressor genes in TCGA COAD-READ cohort, stratified by *POLE* exonuclease domain mutation status. Each panel corresponds to one of ten high-confidence tumor suppressor genes in COAD-READ: *ACVR2A*, *APC*, *BCL9L*, *EP300*, *FBXW7*, *PIK3R1*, *SMAD2*, *SMAD3*, *SMAD4*, and *TP53*. Enrichment in *POLE*-mutant tumors was assessed separately for each gene using a one-sided sample-level permutation test (same for Figs S12-S17, S21-22, S24, S28; see Methods for details). No individual gene showed significant enrichment.

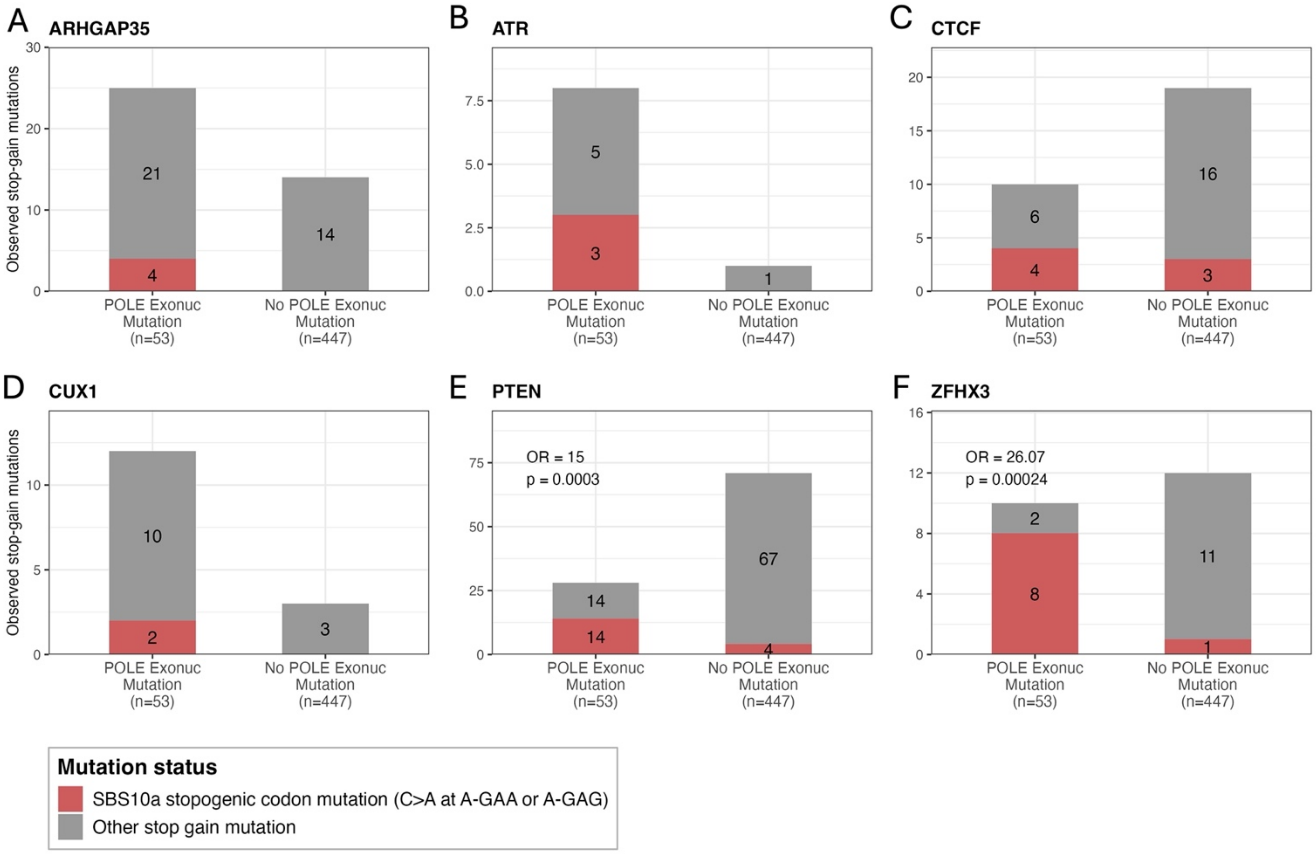


**S12 Fig. SBS10a-preferred stop-gain pLoF mutations in individual tumor suppressor genes in TCGA UCEC tumors with or without *POLE* exonuclease domain mutations.** Same as S11 Fig., but for six high-confidence tumor suppressor genes in UCEC: *ARHGAP35*, *ATR*, *CTCF*, *CUX1*, *PTEN*, and *ZFHX3*. Only significant permutation p-values ($p < 0.05$) are shown, with significant enrichment observed for *PTEN* (OR = 15, $p = 0.0003$) and *ZFHX3* (OR = 26.7, $p = 0.00024$).

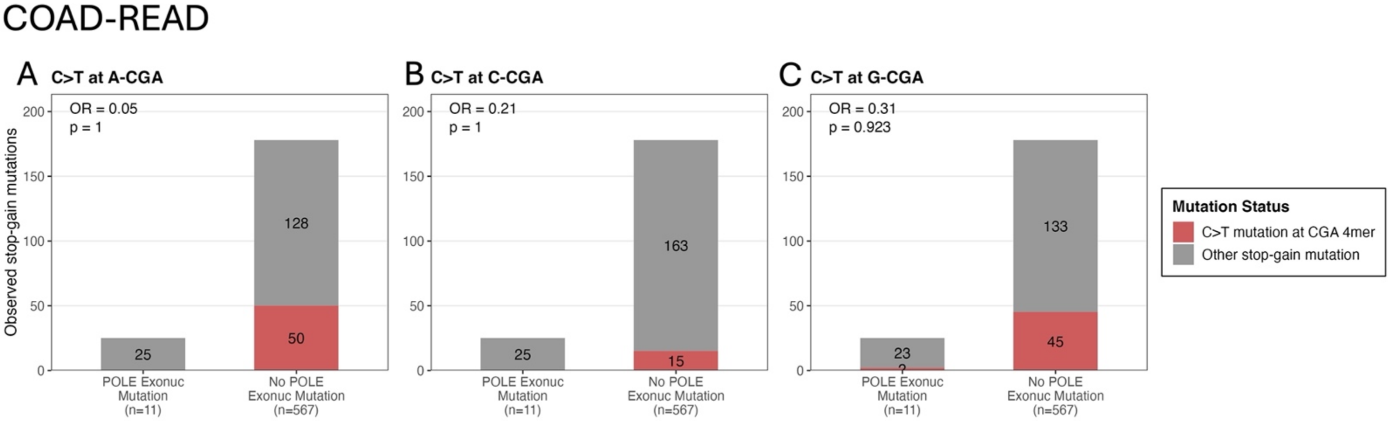


**S13 Fig. C>T stop-gain pLoF mutations in non-SBS10b-preferred CGA 4-mer contexts are not enriched in *POLE*-mutant COAD-READ tumors.**

Stop-gain pLoF mutations observed in high-confidence tumor suppressor genes in TCGA COAD-READ, stratified by *POLE* status. Panels A–C show C>T stop-gain mutations in A-CGA, C-CGA, and G-CGA 4-mer contexts, respectively (red), with all other stop-gain pLoF mutations shown in gray. Enrichment in POLE-mutant tumors was assessed for each context using a one-sided sample-level permutation test. None showed significant enrichment.

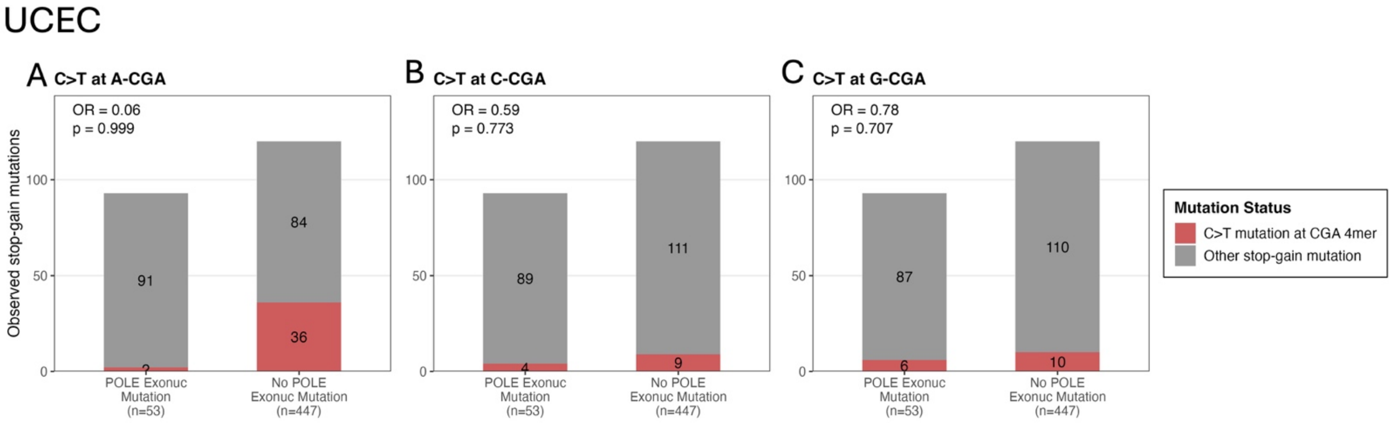


**S14 Fig. C>T stop-gain pLoF mutations in non-SBS10b-preferred CGA 4-mer contexts are not enriched in *POLE*-mutant UCEC tumors.**
Same as S13 Fig., but for TCGA UCEC tumors. None of the tested non-SBS10b-preferred 4-mer contexts showed significant enrichment.

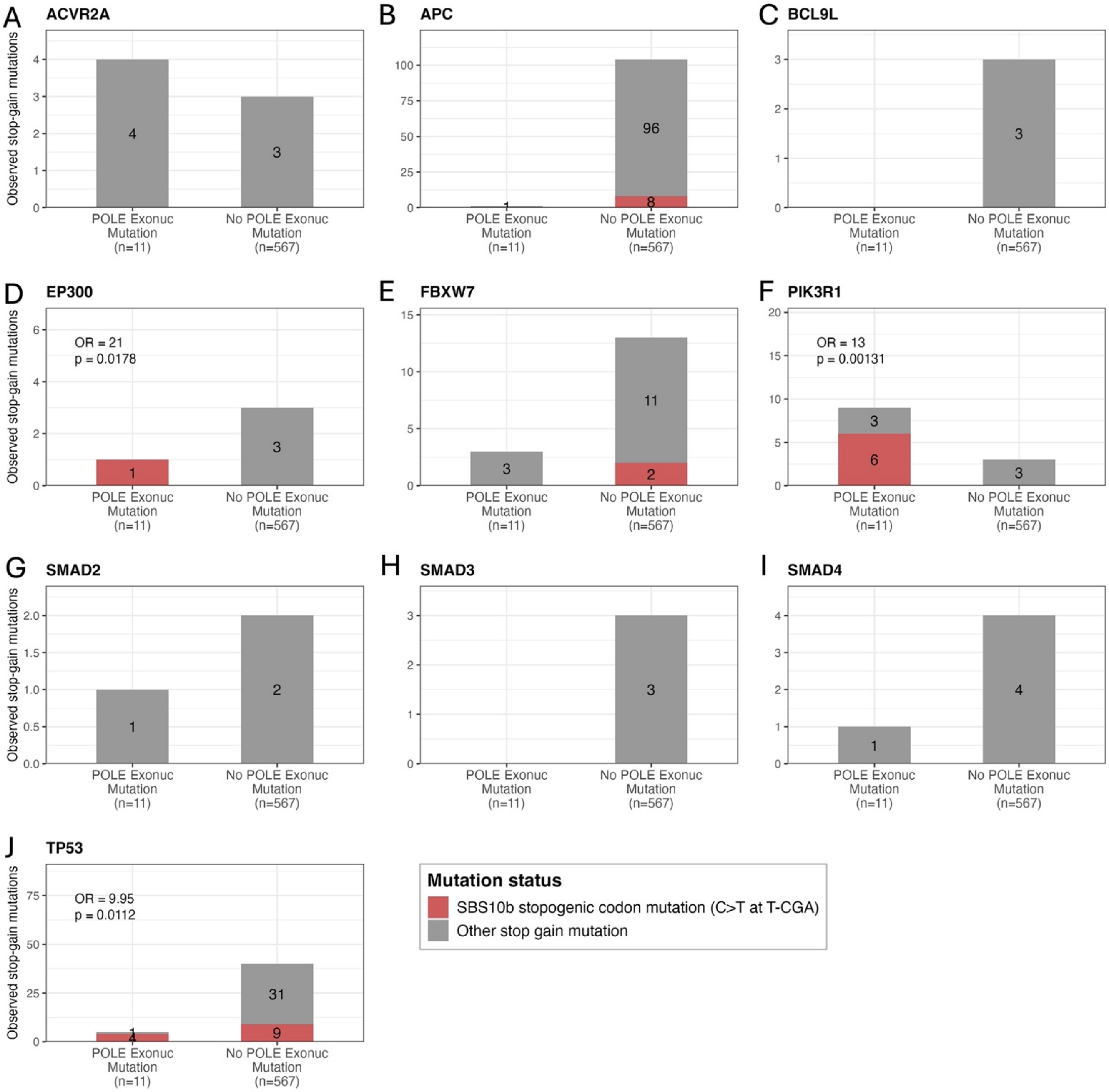


**S15 Fig. SBS10b-preferred stop-gain mutations in individual tumor suppressor genes in TCGA COAD-READ tumors with or without *POLE* exonuclease domain mutations.**
Same as S11 Fig., but for stop-gain mutations in SBS10b-preferred 4-mer stopogenic context T-CGA. Only significant permutation p-values ($p < 0.05$) are shown, with significant enrichment observed for *EP300* (OR= 21, $p=0.0178$), *PIK3R1* (OR = 13, $p = 0.00131$), and *TP53* (OR = 9.95, $p = 0.0112$).

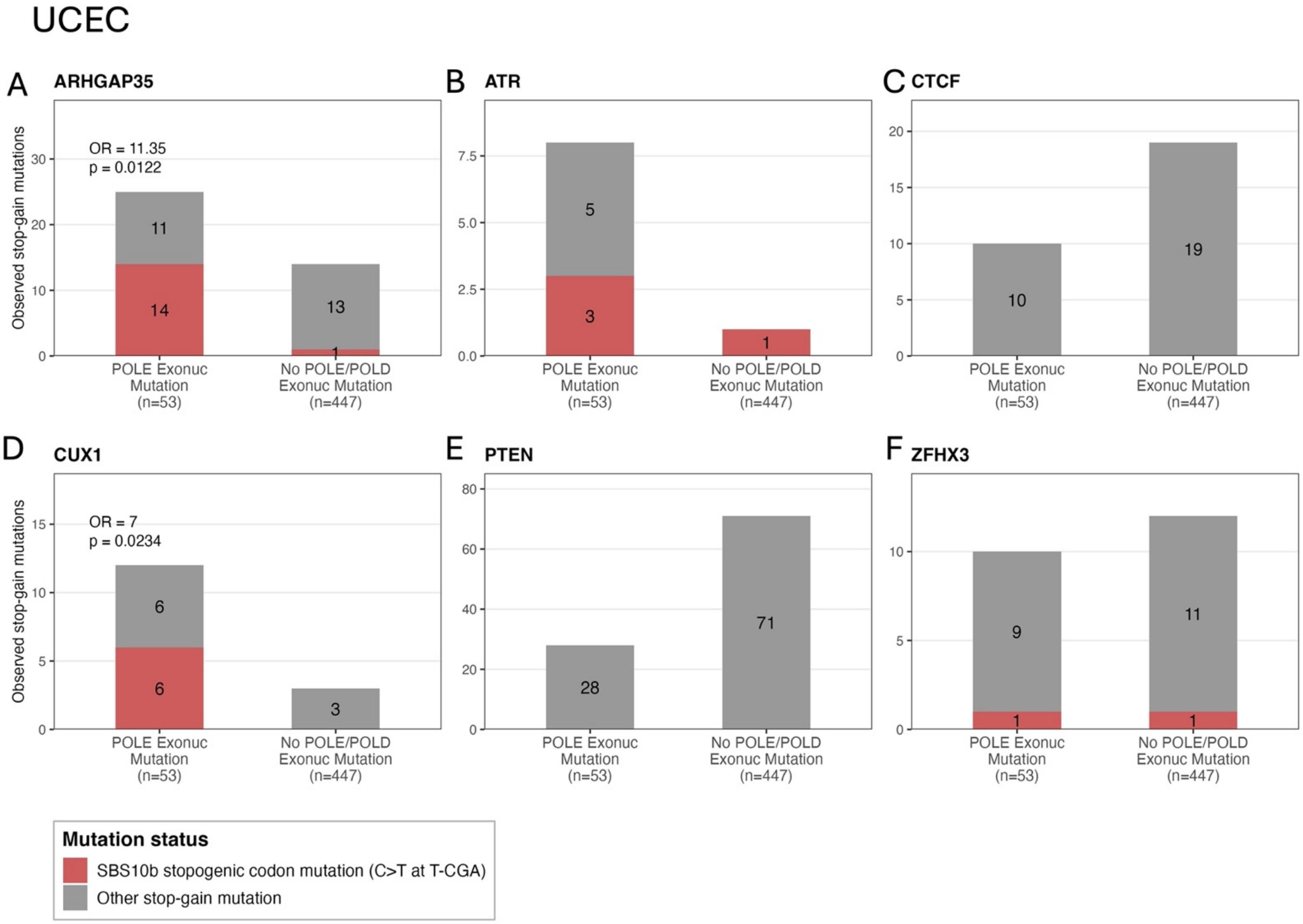


**S16 Fig. SBS10b-preferred stop-gain pLoF mutations in individual tumor suppressor genes in TCGA UCEC tumors with or without *POLE* exonuclease domain mutations.** Same as S11 Fig., but for stop-gain mutations in SBS10b-preferred 4-mer stopogenic context T-CGA in six tumor suppressor genes in UCEC. Only significant permutation p-values ($p < 0.05$) are shown, with significant enrichment observed for *ARHGAP35* (OR = 11.35, $p = 0.0122$) and *CUX1* (OR = 7, $p = 0.0234$).

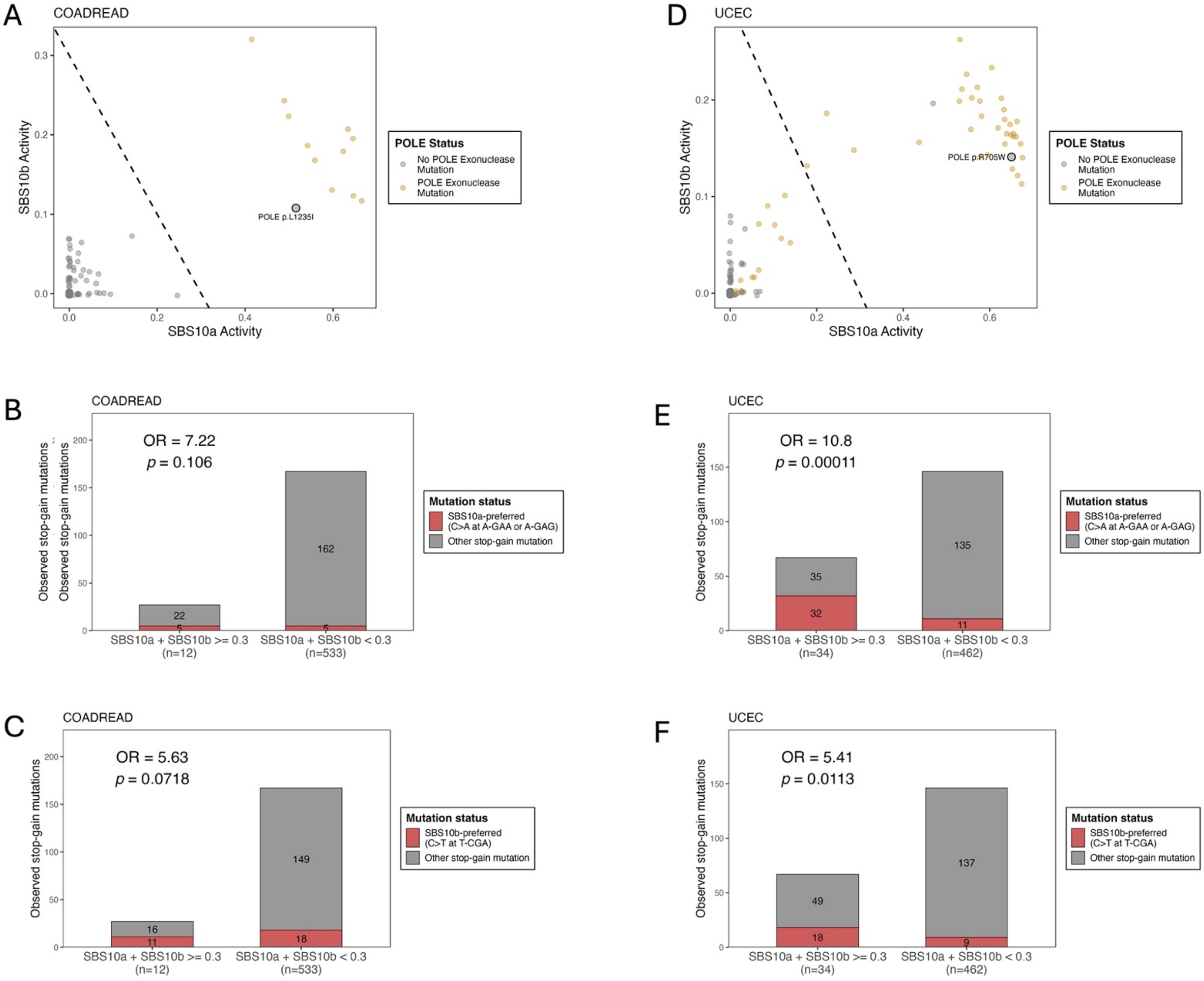



**S17 Fig. Enrichments of SBS10a- and SBS10b-preferred stop-gain mutation hotspots in tumors with high SBS10a/b activity.**

**(A)** SBS10a and SBS10b activities in individual TCGA COADREAD tumors, colored by *POLE* exonuclease domain mutation status. The dashed line indicates a combined SBS10a+SBS10b activity threshold of 0.3, and the circled point indicates a tumor exceeding this threshold that harbors POLE mutations outside the exonuclease domain.

**(B)** Counts of stop-gain pLoF mutations observed in TCGA COADREAD tumors in cancer type-specific tier-one tumor suppressor genes, with SBS10a-preferred mutations in red and other stop-gain pLoF mutations in gray. The bars are stratified by combined SBS10a+SBS10b activity.

**(C)** Counts of stop-gain pLoF mutations observed in TCGA COADREAD tumors in cancer type-specific tier-one tumor suppressor genes, with SBS10b-preferred mutations in red and other stop-gain pLoF = mutations in gray. The bars are stratified by combined SBS10a+SBS10b activity.

**(D)-(F)** Same as (A)-(C), but for TCGA UCEC tumors.

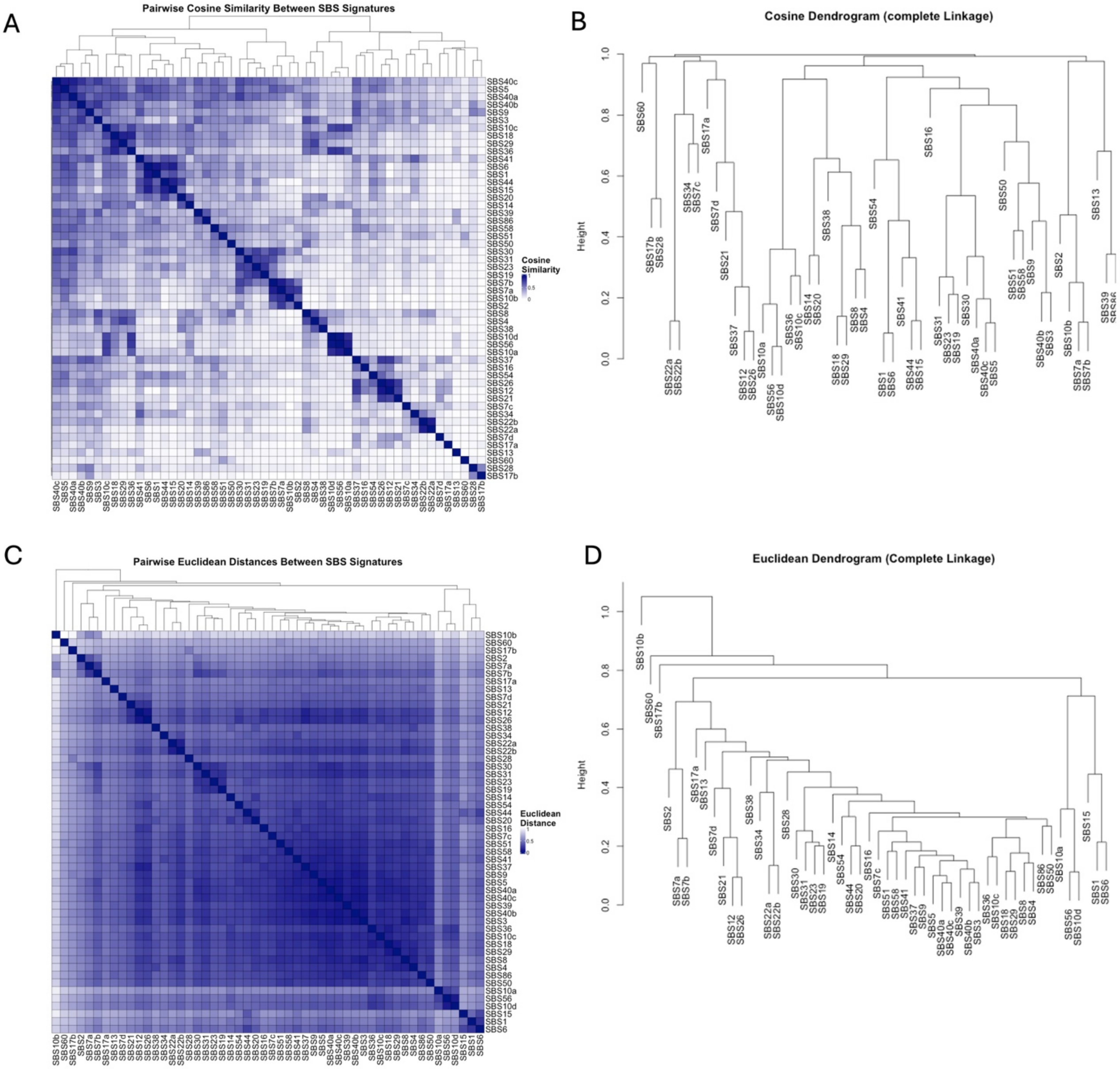



**S18 Fig. Groups of highly similar SBS mutational signatures identified by cosine similarity and Euclidean distance.**

Two complementary measures were used to identify groups of SBS signatures with highly similar mutational profiles for subsequent analyses.

**(A)** Heatmap of pairwise cosine similarity between SBS signatures active in PCAWG and TCGA, calculated from their context-adjusted relative mutation rates across the 96 trinucleotide mutation types.

**(B)** Complete-linkage hierarchical clustering dendrogram based on cosine distance, defined as 1 - cosine similarity.

**(C)** Heatmap of pairwise Euclidean distances between SBS signatures active in PCAWG and TCGA, calculated from their context-adjusted relative mutation rates across the 96 trinucleotide mutation types.

**(D)** Complete-linkage hierarchical clustering dendrogram based on Euclidean distance.

TCGA – COADREAD

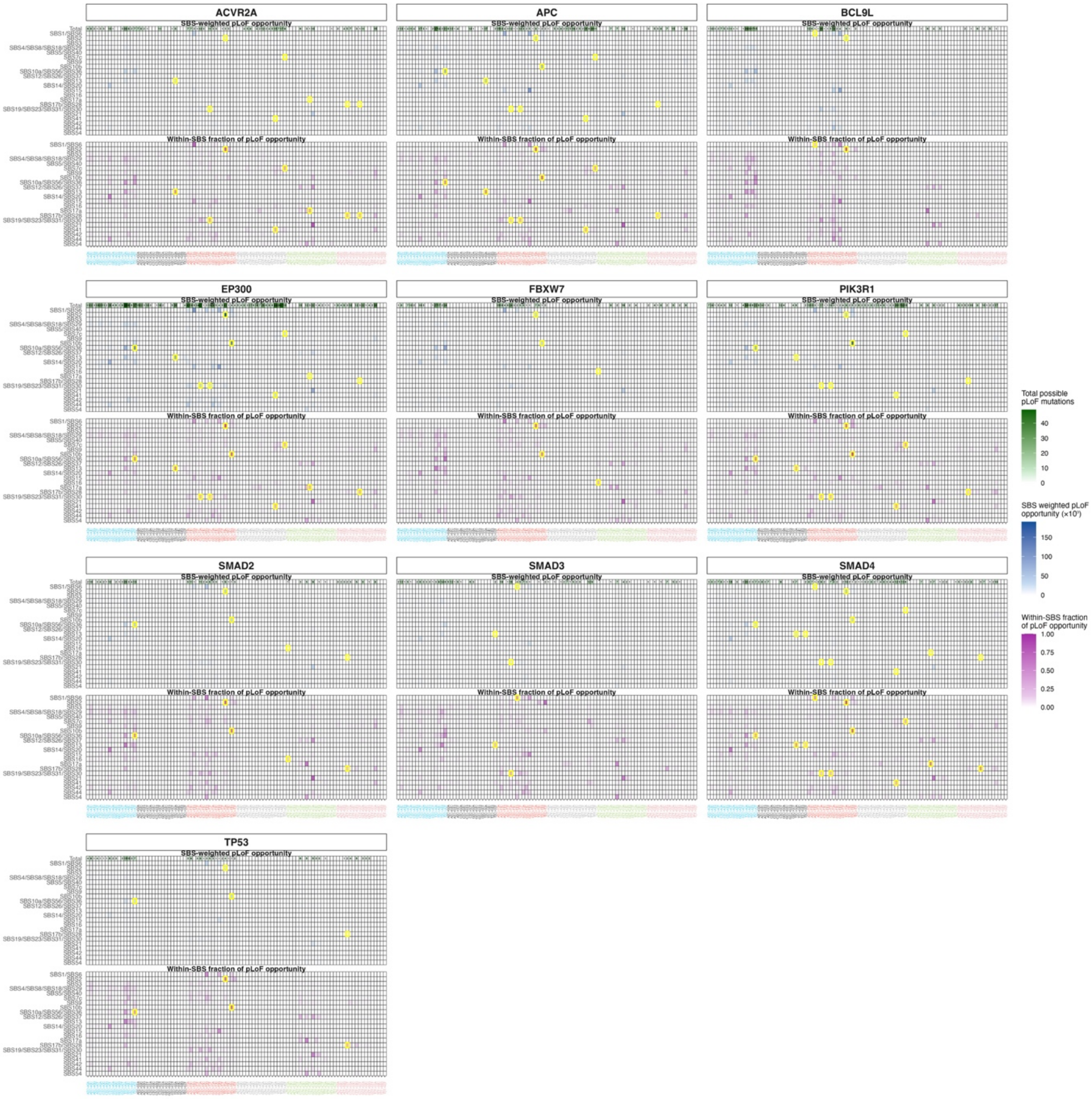


**S19 Fig. Candidate SBS signature-specific pLoF mutation hotspots in TCGA - COADREAD.**

Only SBS signatures inferred to be active in TCGA-COADREAD by SigNet are shown, with the exception of SBS7a and SBS7b, which were excluded because their inferred activity likely reflects misattribution given their association with UV exposure. For each gene, columns represent the 96 trinucleotide mutation types, and rows represent SBS signatures or groups of similar signatures. The upper heatmap shows SBS-weighted pLoF opportunity, with the green row at its top indicating the number of possible pLoF mutations per mutation type. The lower heatmap shows each mutation type’s contribution to total pLoF opportunity within each signature. Yellow outlines mark candidate signature-specific LoF hotspots, defined as mutation types for which (1) both measures are at least threefold higher than under all other signatures or groups and (2) the within-SBS contribution to pLoF opportunity is at least 10%.

### TCGA – UCEC

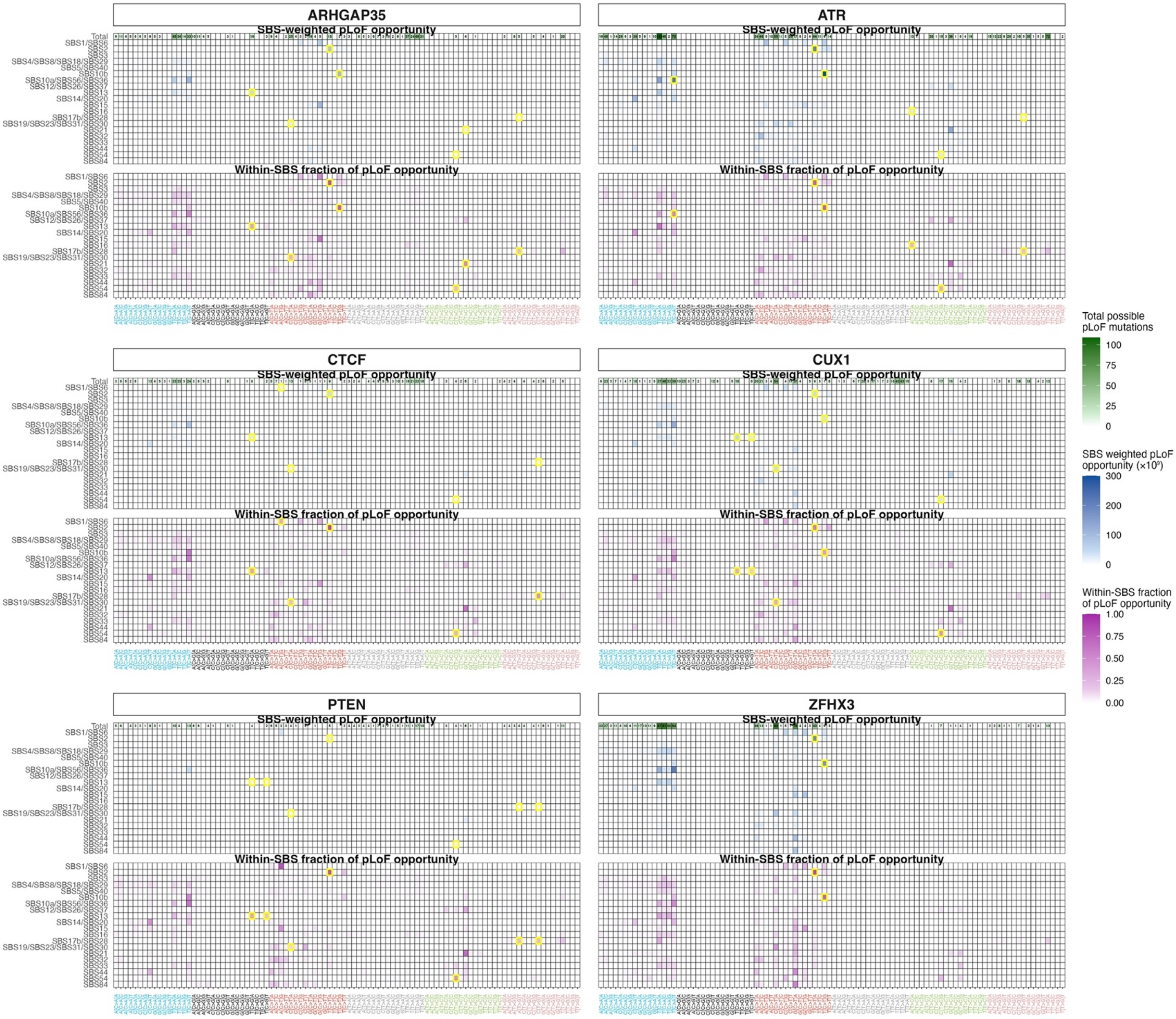


**S20 Fig. Candidate SBS signature-specific pLoF mutation hotspots in TCGA - UCEC tumor suppressor genes.**
Same as S19 Fig., but for signature-specific pLoF mutation hotspots in TCGA - UCEC tumors.

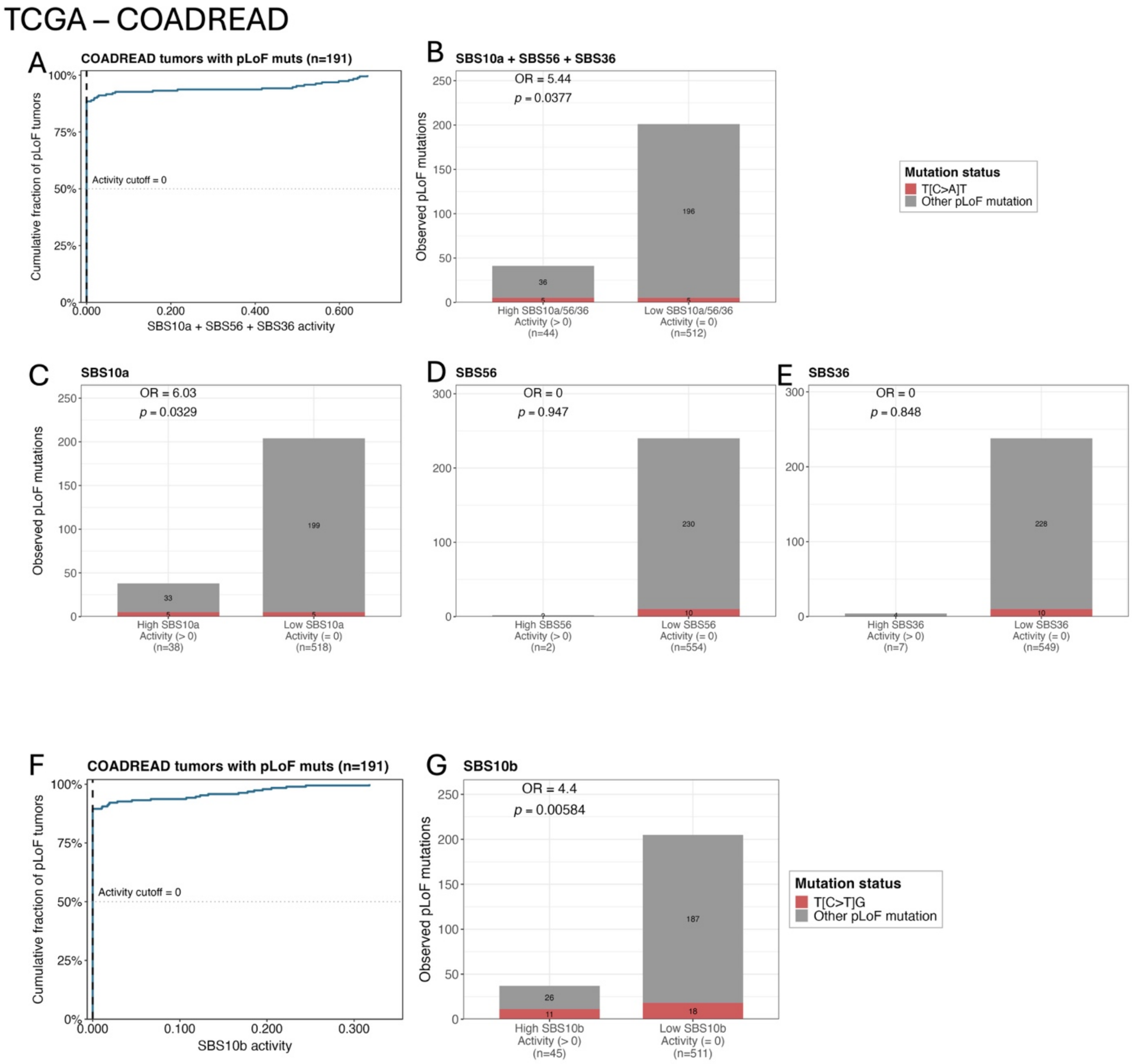


**S21 Fig. TCGA COADREAD samples with SBS10a and SBS10b activity are enriched for pLoF mutations at SBS10a- and SBS10b-hotspot mutation contexts.**

**(A)** Empirical cumulative distribution of combined SBS10a, SBS56, and SBS36 activity among TCGA COAD-READ tumors with at least one pLoF mutation in high-confidence tumor suppressor genes (n= 191). The dashed vertical line indicates the median activity (0), used to stratify tumors into high- (> 0) and low- (= 0) activity groups.

**(B)-(E)** Observed pLoF mutations in Tier One tumor suppressor genes in tumors stratified by combined SBS10a, SBS56, and SBS36 activity (B) or individual SBS10a (C), SBS56 (D), and SBS36 (E) activities. Signature-specific T[C>A]T pLoF mutations (red) were significantly enriched in tumors with high combined signature activity and high SBS10a activity, but not high SBS56 or SBS36 activity.

**(F)** Empirical cumulative distribution of SBS10b activity among TCGA COAD-READ tumors with at least one pLoF mutation in a Tier One tumor suppressor gene. (G) T[C>T]G pLoF mutations (red) were significantly enriched in tumors with high SBS10b activity.

### TCGA – UCEC

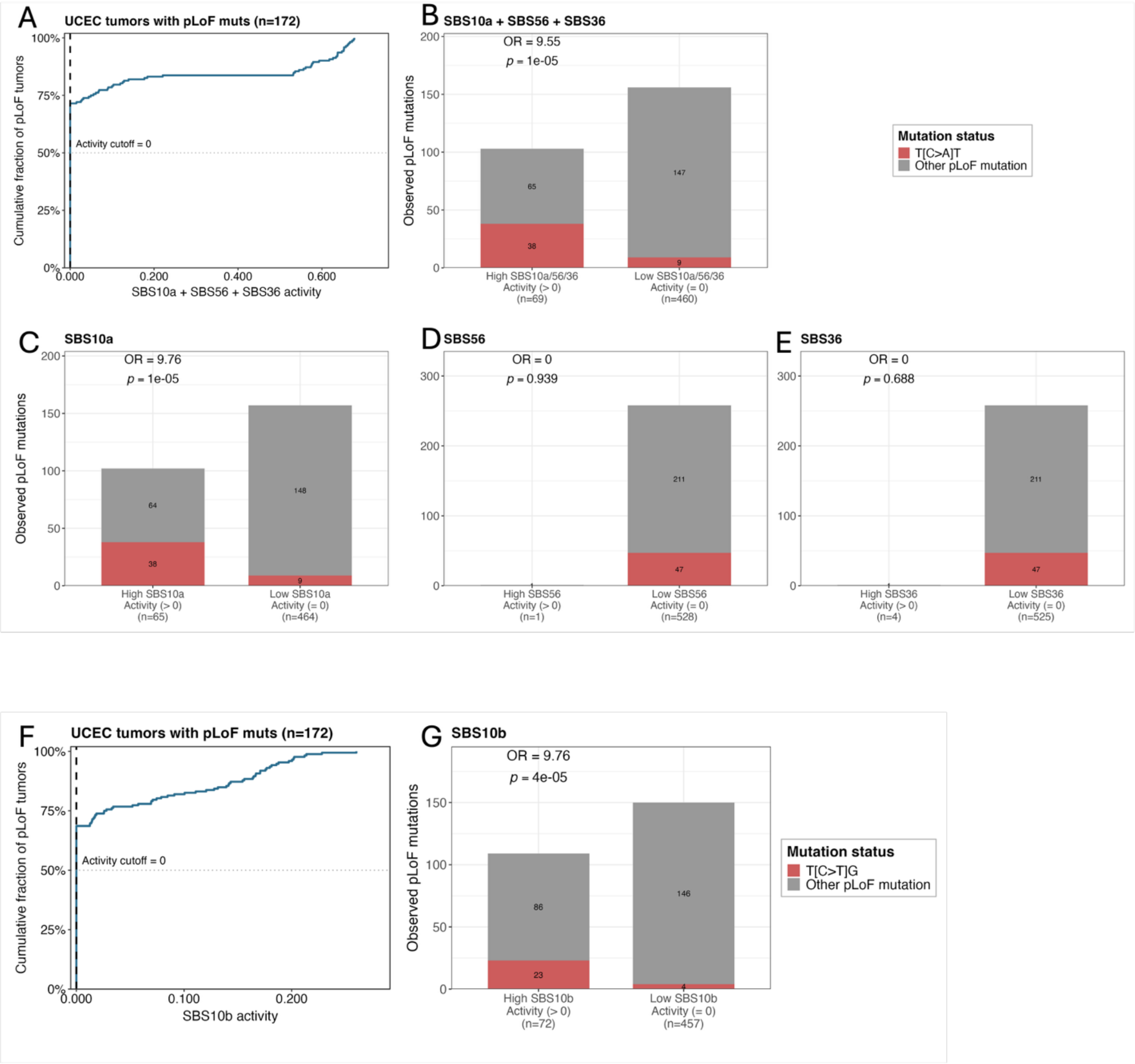



**S22 Fig. TCGA UCEC samples with SBS10a and SBS10b activity are enriched for pLoF mutations at SBS10a- and SBS10b-hotspot mutation contexts.**
Same as S21 Fig, but for TCGA UCEC tumors.

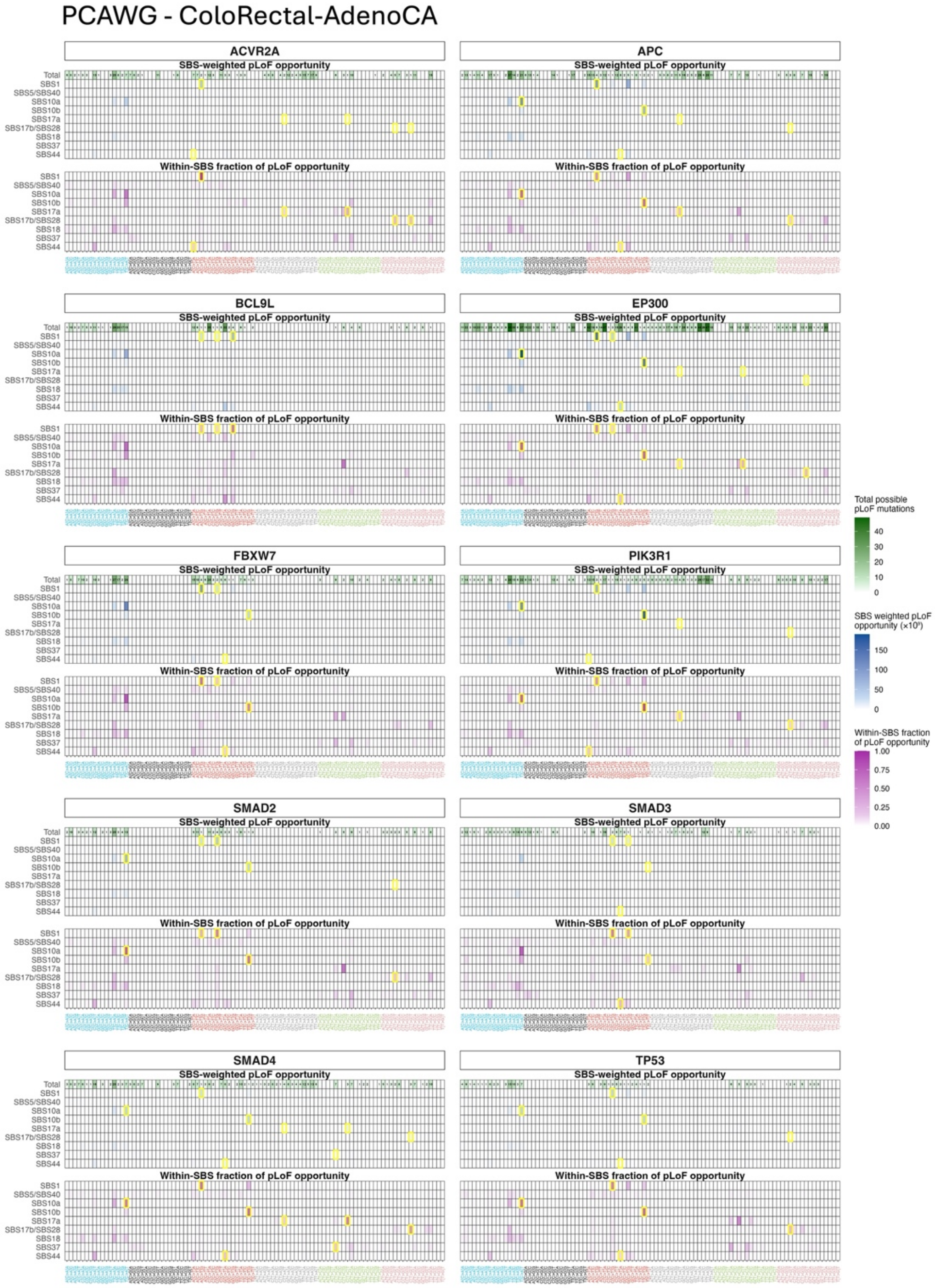



**S23 Fig. Candidate SBS signature-specific pLoF mutation hotspots in PCAWG Colorectal-AdenoCA tumor suppressor genes.**
Only SBS signatures active in PCAWG Colorectal-AdenoCA are shown. For each gene, columns represent the 96 trinucleotide mutation types, and rows represent SBS signatures or groups of similar signatures. The upper heatmap shows SBS-weighted pLoF opportunity, with the green row at its top indicating the number of possible pLoF mutations per mutation type. The lower heatmap shows each mutation type’s contribution to total pLoF opportunity within each signature. Yellow outlines mark candidate signature-specific pLoF hotspots, defined as mutation types for which (1) both measures are at least threefold higher than under all other signatures or groups and (2) the within-SBS contribution to pLoF opportunity is at least 10%.

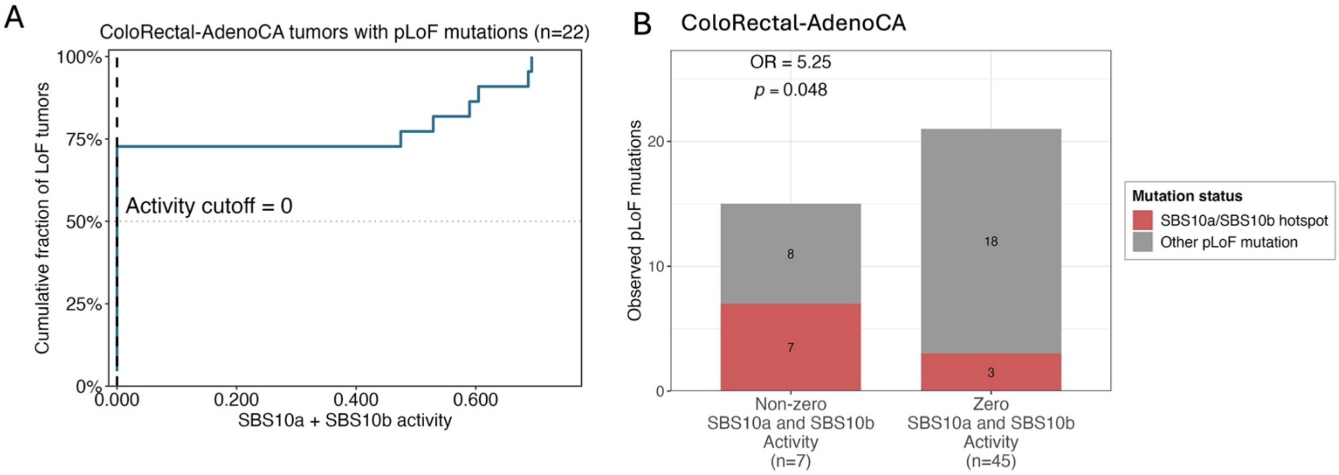



**S24 Fig. PCAWG colorectal adenocarcinoma samples with SBS10a and SBS10b activity are enriched for pLoF mutations at SBS10a- and SBS10b-hotspot mutation contexts.**

**(A)** Empirical cumulative distribution of combined SBS10a and SBS10b activity among PCAWG colorectal adenocarcinoma tumors with at least one tier one tumor suppressor gene pLoF mutation (n = 22). The dashed vertical line marks the activity cutoff (0), defined as the median combined signature activity among these tumors and used to distinguish tumors with detectable POLE-associated mutational signature activity (activity > 0) from those without (activity = 0).

**(B)** Observed pLoF mutations across the PCAWG ColoRect-AdenoCA tumor suppressor genes *ACVR2A*, *APC*, *BCL9L*, *EP300*, *FBXW7*, *PIK3R1*, *SMAD2*, *SMAD3*, *SMAD4*, and *TP53*. Samples with non-zero SBS10a and SBS10b activity are compared with those with no detectable SBS10a and SBS10b activity. pLoF mutations occurring at SBS10a hotspot mutation context T[C>A]T and at SBS10b hotspot mutation context T[C>T]G are shown in red, and all other pLoF mutations are shown in gray. Enrichment of pLoF mutations at SBS10a/SBS10b hotspot contexts was assessed using a one-sided sample-level permutation test (OR= 5.25, $p$ = 0.048).

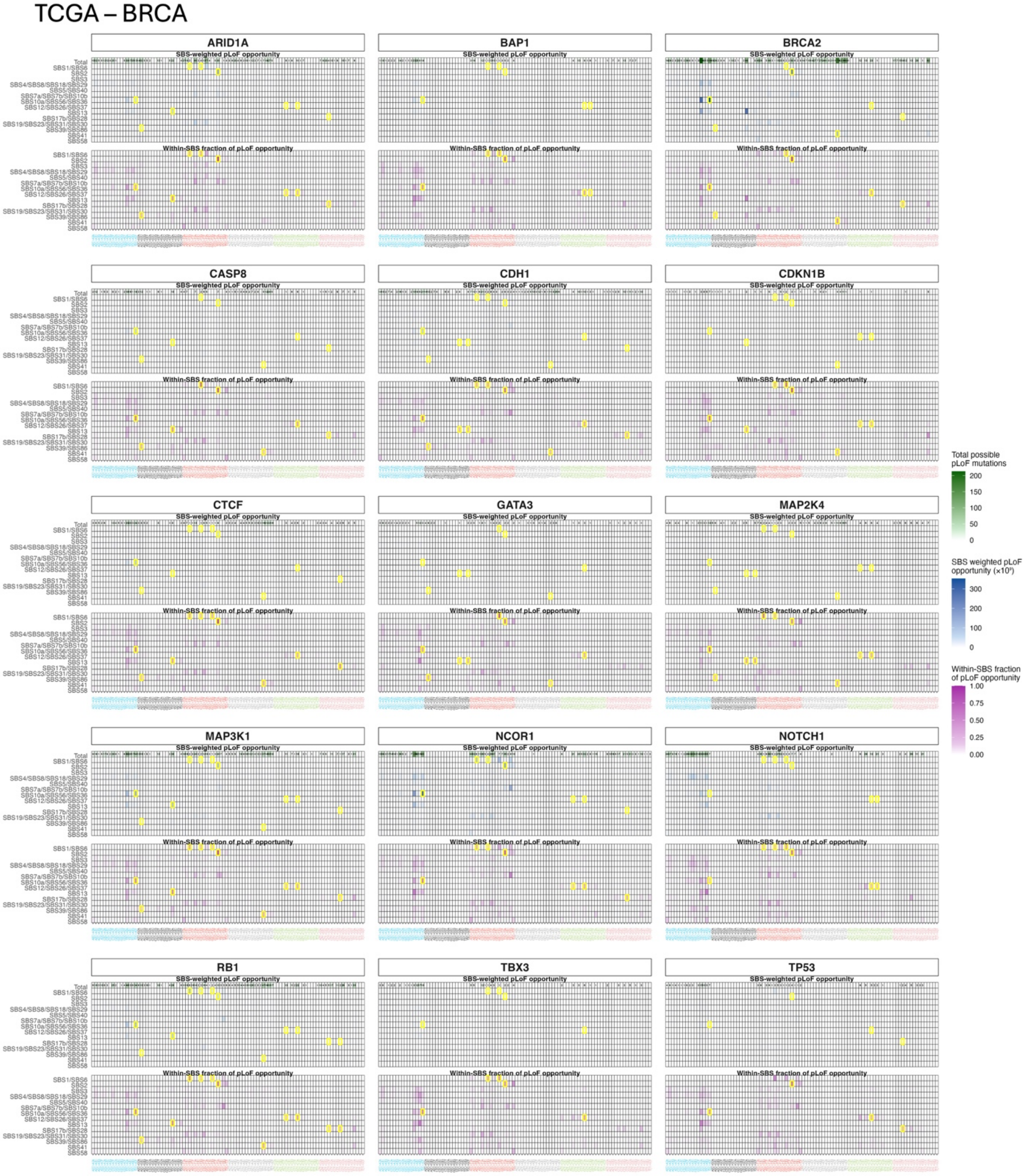


**S25 Fig. Candidate SBS signature-specific pLoF mutation hotspots in TCGA - BRCA tumor suppressor genes.**
Only SBS signatures active in TCGA-BRCA are shown. For each gene, columns represent the 96 trinucleotide mutation types, and rows represent SBS signatures or groups of similar signatures. The upper heatmap shows SBS-weighted pLoF opportunity, with the green row at its top indicating the number of possible pLoF mutations per mutation type. The lower heatmap shows each mutation type’s contribution to total pLoF opportunity within each signature. Yellow outlines mark candidate signature-specific pLoF hotspots.

### TCGA – BLCA

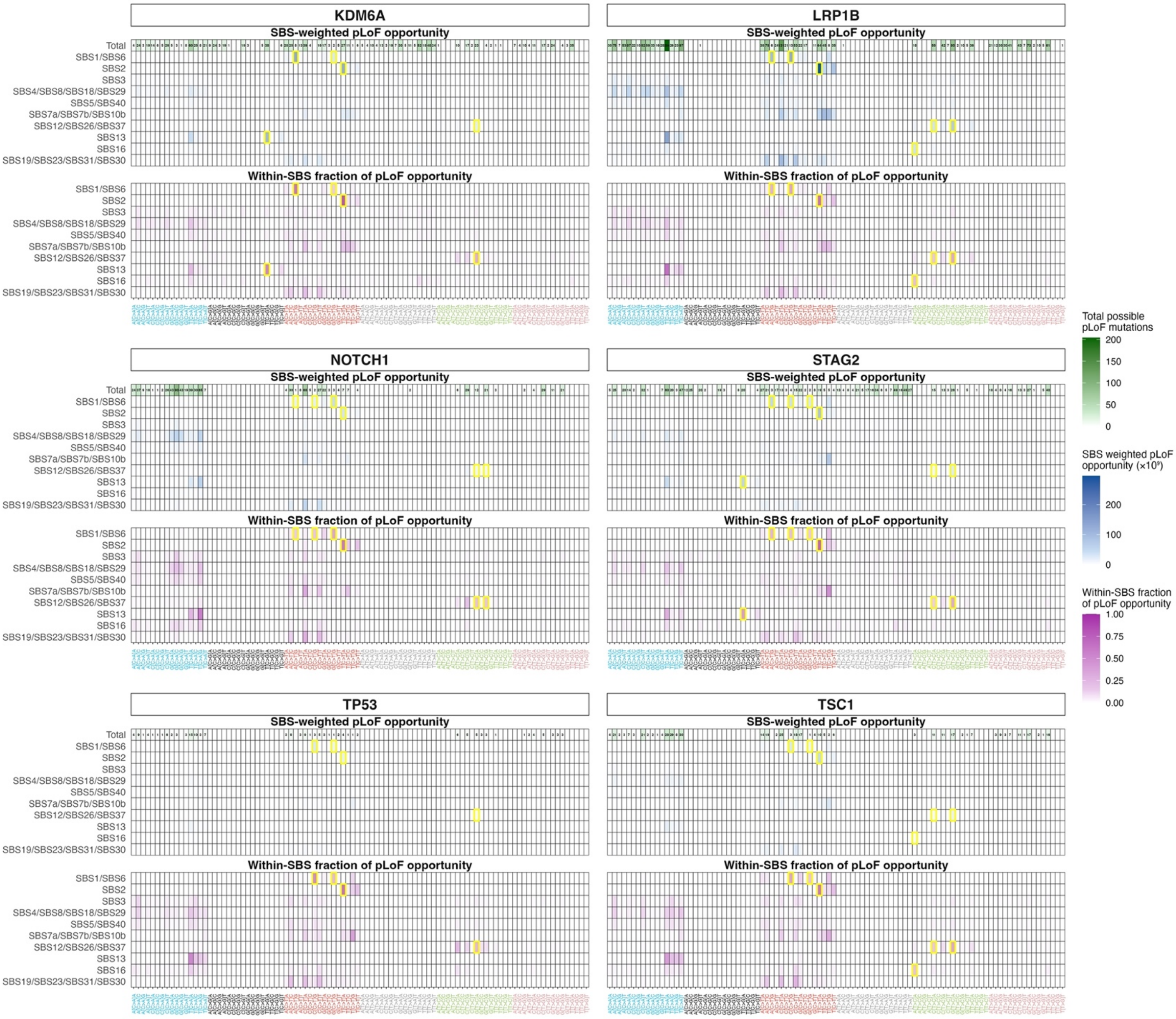



**S26 Fig. Candidate SBS signature-specific pLoF mutation hotspots in TCGA - BLCA tumor suppressor genes.**
Same as S25 Fig., but for signature-specific pLoF mutation hotspots in TCGA - BLCA tumors.

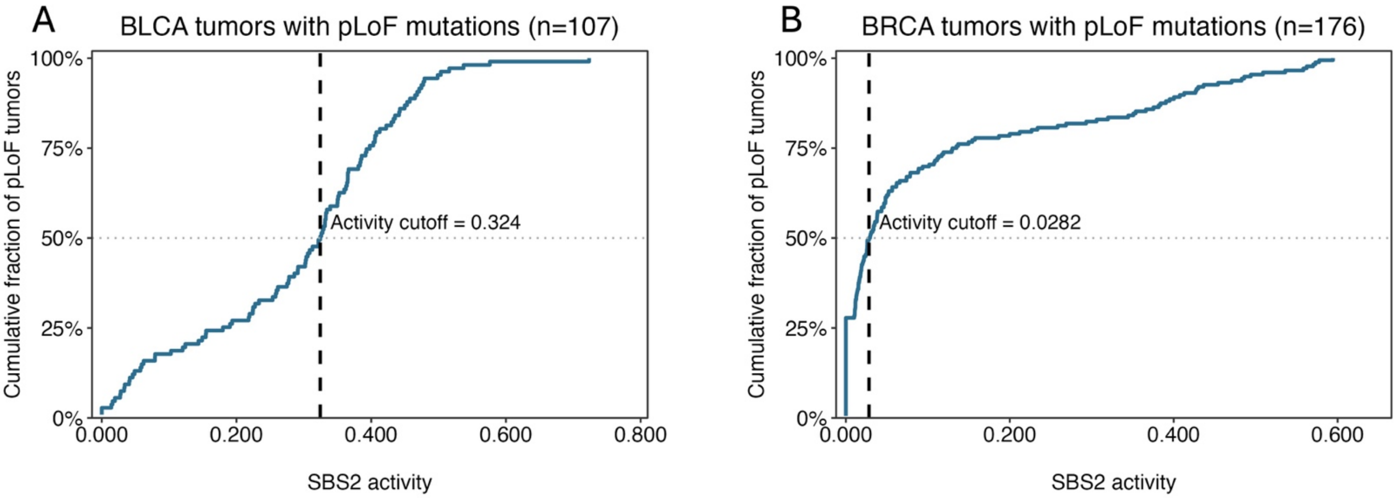



**S27 Fig. Distribution of SBS2 activity in TCGA bladder urothelial carcinoma (BLCA) and breast invasive carcinoma (BRCA) tumors with at least one pLoF mutation in tumor suppressor genes.**

**(A)** Empirical cumulative distribution of SBS2 activity among TCGA BLCA tumors with at least one tier one tumor suppressor gene pLoF mutation (n = 107). The dashed vertical line marks the activity cutoff (0.324), which is defined as the median SBS2 activity among pLoF-containing BLCA tumors and used to classify tumors into high (activity >= 0.324) and low-activity (activity < 0.324) groups.

**(B)** Empirical cumulative distribution of SBS2 activity among BRCA tumors with at least one Tier 1 tumor suppressor gene pLoF mutation (n = 176). The dashed vertical line marks the activity cutoff (0.0282) used to classify tumors into high (activity >= 0.0282) and low-activity (activity < 0.0282) groups.

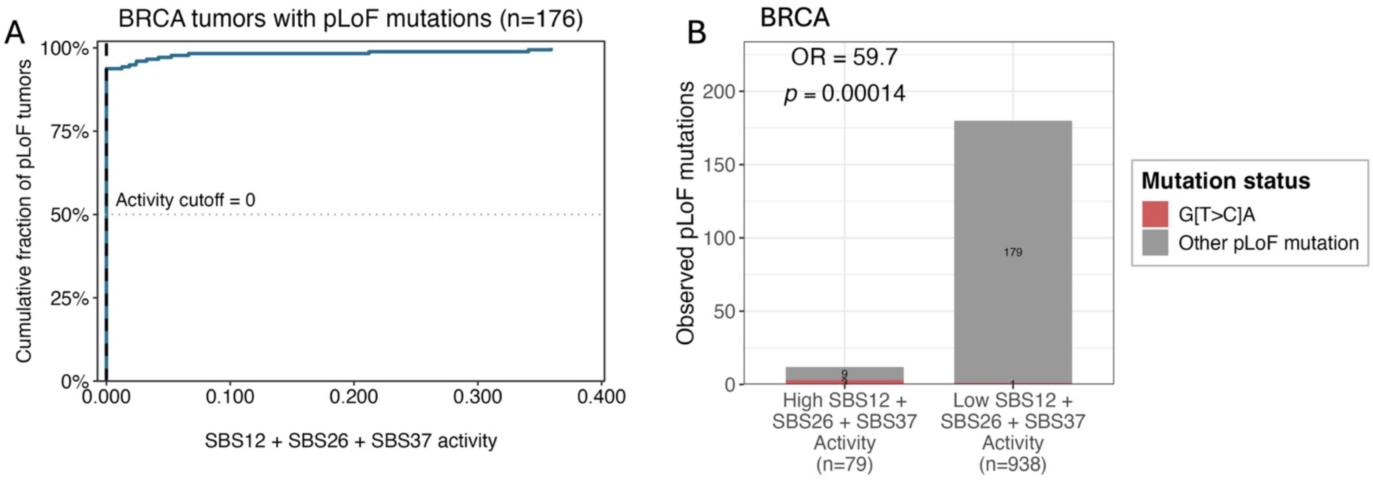


**S28 Fig. Cumulative SBS12, SBS26, and SBS37 activity is associated with enrichment of signature-specific pLoF mutations in TCGA BRCA.**

**(A)** Empirical cumulative distribution of combined SBS12, SBS26, and SBS37 activity among BRCA tumors with at least one tumor suppressor gene pLoF mutation (n = 176). The dashed vertical line marks the activity cutoff (0), which is defined as the median activity among pLoF-containing BRCA tumors and was used to classify tumors into high- (activity > 0) and low-activity (activity = 0) groups.

**(B)** Observed pLoF mutations in tier one tumor suppressor genes in TCGA BRCA, stratified by high (n = 79) or low (n = 938) combined SBS12, SBS26, and SBS37 activity. SBS-specific hotspot pLoF mutations are shown in red, and other pLoF mutations in gray. Enrichment high activity tumors was assessed using a one-sided sample-level permutation test ($p = 0.00014$). The fifteen tier one tumor suppressor genes included for BRCA are *ARID1A*, *BAP1*, *BRCA2*, *CASP8*, *CDH1*, *CDKN1B*, *CTCF*, *GATA3*, *MAP2K4*, *MAP3K1*, *NCOR1*, *NOTCH1*, *RB1*, *TBX3*, and *TP53*.
