## Supporting File 1 for "Interaction between mutational processes and coding sequences drive enrichments of specific loss-of-function mutations in tumor suppressor genes"

### Supplementary File 1: Standardization of Cancer Type Names Across Cancer Driver Gene Compendiums

Cancer type names across the four compendiums were standardized by mapping all alternative names and subtypes to a single unified term. Each unified term and its corresponding mapped names are listed below.

- ACC
  - “adrenal cortical” - CGC
  - “adrenocortical” - CGC
  - “ACC” - MartinezJimenez
  - “ACC” - Bailey
- ACYC
  - “adenoid cystic carcinoma” - CGC
  - “ACYC” - MartinezJimenez
- ALL
  - “ALL” - CGC
  - “B-ALL” - CGC
  - “Down syndrome associated ALL” - CGC
  - “Downs associated ALL” - CGC
  - “Downs syndrome associated ALL” - CGC
  - “ETP ALL” - CGC
  - “ETP-ALL” - CGC
  - “T-ALL” - CGC
  - “multiple different leukaemia and lymphoma tumour types including ALL” - CGC
  - “pre B-ALL” - CGC
  - “relapse ALL” - CGC
  - “AL” - CGC
  - “ALL” - MartinezJimenez
- AML
  - “AML” - CGC
  - “AML (CML blast transformation)” - CGC
  - “AML*” - CGC
  - “APL” - CGC
  - “APL (translocation)” - CGC
  - “acute megakaryocytic leukaemia” - CGC
  - “de novo AML” - CGC
  - “megakaryoblastic leukaemia of Downs syndrome” - CGC
  - “sAML” - CGC
  - “AL” - CGC
  - "myeloid neoplasms" - CGC
  - “AML” - MartinezJimenez
  - “LAML” - Bailey
- ANGS
  - “angiosarcoma” - CGC
  - “ANGS” - MartinezJimenez
- ATRT
  - “malignant rhabdoid” - CGC
  - “ATRT” - CGC
- BCC
  - “skin basal cell” - CGC

    - “skin basal cell carcinoma” - CGC
    - “skin” - CGC
    - “skin cancer” - CGC
    - “BCC” - MartinezJimenez
- BL
    - “Burkitt lymphoma” - CGC
    - "paediatric Burkitt lymphoma" - CGC
    - “BL” - MartinezJimenez
- BLCA
    - “bladder” - CGC
    - “bladder carcinoma” - CGC
    - “urothelial cancer” - CGC
    - “urothelial cell carcinoma” - CGC
    - “BLCA” - MartinezJimenez
    - “BLCA” - Bailey
    - “Bladder_TCC” - Kinnersley
- BRCA
    - “breast” - CGC
    - “breast cancer” - CGC
    - “breast carcinoma” - CGC
    - “lobular breast” - CGC
    - “luminal A breast” - CGC
    - “secretory breast” - CGC
    - “BRCA” - MartinezJimenez
    - “BRCA” - Bailey
    - “Breast_DuctalCA” - Kinnersley
    - “Breast_LobularCA” - Kinnersley
- CESC
    - “cervical carcinoma” - CGC
    - “CESC” - MartinezJimenez
    - “CESC” - Bailey
- CCRCC
    - "clear cell renal cell carcinoma" - CGC
    - "clear cell renal carcinoma" - CGC
    - “CCRCC” - MartinezJimenez
    - “KIRC” - Bailey
    - “Kidney_CCRCC” - Kinnersley
- CHOL
    - “biliary tract” - CGC
    - “cholangiocarcinoma” - CGC
    - “CHOL” - MartinezJimenez
    - “CHOL” - Bailey
    - “BileDuct_AdenoCA” - Kinnersley
- CHONDRO
    - “chondrosarcoma” - CGC
    - “Connective_Chondro” - Kinnersley
- CHRCC
    - “CHRCC” - MartinezJimenez
    - “Kidney_ChRCC” - Kinnersley
- CLLSLL
    - “B-CLL” - CGC

  - “CLL” - CGC
  - “T-CLL” - CGC
  - “chemorefractory CLL” - CGC
  - “CLLSLL”  - MartinezJimenez
- CNS_ASTRO
  - “pilocytic astrocytoma” - CGC
  - “PAST” - MartinezJimenez
  - “CNS_ASTRO” - Kinnersley
- CNS_MEN
  - "Meningioma" - CGC
  - “CNS_Menin”  - Kinnersley
- CNS_OLIGO
  - “oligodendroglioma” - CGC
  - “CNS_OLIGO” - Kinnersley
- COADREAD
  - “CRC” - CGC
  - “colon” - CGC
  - “colon carcinoma” - CGC
  - “colorectal” - CGC
  - “colorectal adenocarcinoma” - CGC
  - “colorectal cancer” - CGC
  - “colorectal carcinoma” - CGC
  - “large intestine” - CGC
  - “large intestine carcinoma” - CGC
  - “COAD” - MartinezJimenez
  - “COADREAD”  - MartinezJimenez
  - “COADREAD” - Bailey
  - “ColoRect_AdenoCA” - Kinnersley
- CSCC
  - “skin SCC” - CGC
  - “skin squamous cell” - CGC
  - “skin squamous cell carcinoma-burn scar related” - CGC
  - “skin” - CGC
  - “skin cancer” - CGC
  - “CSCC” - MartinezJimenez
- DLBCL
  - “ABC-DLBCL” - CGC
  - “DLBCL” - CGC
  - “DLBCLNOS” - MartinezJimenez
- ES
  - "Ewing sarcoma" - CGC
  - “ES” - MartinezJimenez
- ESCA
  - "oesophagus"  - CGC
  - “ESCA” - CGC
  - “ESCA” - Bailey
  - “Eso_AdenoCA” - Kinnersley
- GBM
  - “glioblastoma” - CGC
  - “paediatric GBM” - CGC
  - “paediatric glioblastoma” - CGC

  - “GBM”  - MartinezJimenez
  - “GBM” - Bailey
  - “CNS_GBM_IDHmut” - Kinnersley
  - “CNS_GBM_IDHwt” - Kinnersley
- GINET
  - “small intestine neuroendocrine tumours” - CGC
  - “GINET”  - MartinezJimenez
- HGG
  - “DIPG” - CGC
  - “Glioma” - CGC
  - “HGGNOS” - MartinezJimenez
- HNSC
  - “HNSCC” - CGC
  - “head and neck” - CGC
  - “head and neck SCC” - CGC
  - “head and neck cancer” - CGC
  - “head-neck squamous cell” - CGC
  - “HNSC” - MartinezJimenez
  - “HNSC” - Bailey
  - HeadNeck_SCC
- LGG
  - “angiocentric glioma” - CGC
  - “ganglioglioma” - CGC
  - “oligodendroglioma” - CGC
  - “glioma” - CGC
  - “pilocytic astrocytoma” - CGC
  - “LGGNOS” -  MartinezJimenez
  - “PAST” - MartinezJimenez
  - “LGG” - Bailey
  - “CNS_OLIGO” - Kinnersley
- LIHB
  - “hepatoblastoma” - CGC
  - “LIHB” - MartinezJimenez
- LIHC
  - “fibrolamellar hepatocellular carcinoma” - CGC
  - “hepatocellular” - CGC
  - “hepatocellular carcinoma” - CGC
  - “HCC” - MartinezJimenez
  - “LIHC” - Bailey
  - “Liver_HCC” - Kinnersley
- LMS
  - “LMS” - MartinezJimenez
  - “Connective_Leiomyo” - Kinnersley
- LPS
  - “liposarcoma” - CGC
  - “Connective_Liposcarc” - Kinnersley
- LUAD
  - “lung adenocarcinoma” - CGC
  - “lung” - CGC
  - “lung cancer” - CGC
  - “lung carcinoma” - CGC

  - “LUAD” - MartinezJimenez
  - “LUAD” - Bailey
  - “Lung_AdenoCA” - Kinnersley
- LUSC
  - “lung SCC” - CGC
  - “lung” - CGC
  - “lung cancer” - CGC
  - “lung carcinoma” - CGC
  - “LUSC” - MartinezJimenez
  - “LUSC” - Bailey
  - “Lung_SCC” - Kinnersley
- MBL
  - “medulloblastoma” - CGC
  - “sporadic medulloblastoma” - CGC
  - “MBL” - MartinezJimenez
- MDS
  - “MDS” - CGC
  - “MDS/MPN-U” - CGC
  - “myelodysplastic syndrome” - CGC
  - "myeloid neoplasms" - CGC
  - “MDS” - MartinezJimenez
- MESO
  - “malignant mesothelioma” - CGC
  - “mesothelioma” - CGC
  - “PLMESO” - MartinezJimenez
  - “MESO” - Bailey
  - “Mes_mesothelioma” - Kinnersley
- MFS
  - “myxofibrosarcoma” - CGC
  - “Connective_Myxofibro” - Kinnersley
- MGCT
  - “intracranial germ cell tumour” - CGC
  - “ovarian mixed germ cell tumour” - CGC
  - “testicular germ cell tumours and other tumour types” - CGC
  - “TGCT” - Bailey
  - “MGCT” - MartinezJimenez
  - “Testis_GCT” - Kinnersley
- MPN
  - “MPN” - CGC
  - “MDS/MPN-U” - CGC
  - “myeloid neoplasms" - CGC
- NBL
  - “neuroblastoma” - CGC
  - “NBL” - MartinezJimenez
- NHL
  - “NHL” - CGC
  - “ALCL” - CGC
  - “B-NHL” - CGC
  - “BNHL” - CGC
  - “MALT” - CGC
  - “SMZL” - CGC

  - “T cell lymphomas” - CGC
  - “T cell prolymphocytic leukaemia” - CGC
  - “T-PLL” - CGC
  - “T-cell large granular lymphocytic leukaemia” - CGC
  - “T-cell leukaemia” - CGC
  - “T-cell lymphoma” - CGC
  - “T-cell lymphomas” - CGC
  - “WM” - CGC
  - “follicular lymphoma” - CGC
  - “intestinal T-cell lymphoma” - CGC
  - “mantle cell lymphoma” - CGC
  - “marginal zone B-cell lymphomas” - CGC
  - “marginal zone lymphoma” - CGC
  - “nasal NK/T-cell lymphoma” - CGC
  - “peripheral T-cell lymphoma” - CGC
  - “primary central nervous system lymphoma” - CGC
  - “splenic marginal zone lymphoma” - CGC
  - “Burkitt lymphoma” - CGC
  - "paediatric Burkitt lymphoma" - CGC
  - “BL” - MartinezJimenez
  - “NHL” - MartinezJimenez
- NSCLC
  - “NSCLC” - CGC
  - “lung” - CGC
  - “lung cancer” - CGC
  - “lung carcinoma” - CGC
  - “NSCLC” - MartinezJimenez
- OS
  - “OS” - MartinezJimenez
  - “Connective_Osteosarc” - Kinnersley
- OSCC
  - “oral SCC” - CGC
  - “oral squamous cell” - CGC
  - “oral squamous cell carcinoma” - CGC
- OVT
  - “clear cell ovarian carcinoma” - CGC
  - “epithelial ovarian” - CGC
  - “ovarian” - CGC
  - “ovarian cancer” - CGC
  - “ovarian carcinoma” - CGC
  - “ovary” - CGC
  - “serous ovarian” - CGC
  - “OV” - Bailey
  - “OVT” - MartinezJimenez
  - “Ovary_AdenoCA” - Kinnersley
- PAAD
  - “pancreas” - CGC
  - “pancreatic” - CGC
  - “pancreatic cancer” - CGC
  - “pancreatic carcinoma” - CGC
  - “pancreatic ductal adenocarcinoma” - CGC

    - “pancreatic intraductal papillary mucinous neoplasm” - CGC
    - “PANCREAS” - MartinezJimenez
    - “PAAD” - MartinezJimenez
    - “PAAD” - Bailey
    - “Panc_AdenoCA” - Kinnersley
- PANET
    - “pancreatic neuroendocrine tumour” - CGC
    - “pancreatic neuroendocrine tumours” - CGC
    - “PANET” - MartinezJimenez
- PCM
    - “MM” - CGC
    - “multiple myeloma” - CGC
    - “myeloma” - CGC
    - “PCM” - MartinezJimenez
- PCPG
    - “paraganglioma” - CGC
    - “pheochromocytoma” - CGC
    - “PCNG” - MartinezJimenez
    - “PCPG” - Bailey
- PRAD
    - “prostate” - CGC
    - “prostate carcinoma” - CGC
    - “prostate cancer” - CGC
    - “PRAD” - MartinezJimenez
    - “PRAD” - Bailey
    - “Prost_AdenoCA” - Kinnersley
- PRCC
    - “papillary renal” - CGC
    - “PRCC” - MartinezJimenez
    - "KIRP" - Bailey
    - “Kidney_PRCC” - Kinnersley
- PSCC
    - “prostate” - CGC
    - “prostate carcinoma” - CGC
    - “prostate cancer” - CGC
    - “PSCC” - MartinezJimenez
- RBL
    - “retinoblastoma” - CGC
    - “RBL” - MartinezJimenez
- RCC
    - “RCC” - CGC
    - “renal” - CGC
    - “renal cell carcinoma” - CGC
    - “renal cell carcinoma (childhood epithelioid)” - CGC
    - “papillary renal” - CGC
    - "clear cell renal cell carcinoma" - CGC
    - "clear cell renal carcinoma" - CGC
    - “CHRCC” - MartinezJimenez
    - “RCC” - MartinezJimenez
    - “CCRCC” - MartinezJimenez
    - “KIRC” - Bailey

  - "KIRP" - Bailey
  - “Kidney_CCRCC” - Kinnersley
  - “Kidney_ChRCC” - Kinnersley
  - “Kidney_PRCC” - Kinnersley
- RMS
  - “alveolar rhabdomyosarcoma" - CGC
  - "rhabdomyosarcoma" - CGC
  - “RMS” - MartinezJimenez
- SACA
  - “salivary gland mucoepidermoid” - CGC
  - “SACA”  - MartinezJimenez
- SARC
  - “DFSP” - CGC
  - “Ewing's sarcoma” - CGC
  - “alveolar soft part sarcoma” - CGC
  - “angiomatoid fibrous histiocytoma” - CGC
  - “chondrosarcoma” - CGC
  - “clear cell sarcoma” - CGC
  - “congenital fibrosarcoma” - CGC
  - “desmoplastic small round cell tumour” - CGC
  - “embryonal rhabdomyosarcoma” - CGC
  - “endometrial stromal sarcoma” - CGC
  - “epithelioid haemangioendothelioma” - CGC
  - “extraskeletal myxoid chondrosarcoma” - CGC
  - “fibromyxoid sarcoma” - CGC
  - “infrequent sarcomas” - CGC
  - “liposarcoma” - CGC
  - “mesenchymal chondrosarcoma” - CGC
  - “myxofibrosarcoma” - CGC
  - “sarcoma” - CGC
  - “soft tissue sarcoma” - CGC
  - “synovial sarcoma” - CGC
  - "Ewing sarcoma" - CGC
  - "alveolar rhabdomyosarcoma" - CGC
  - "rhabdomyosarcoma" - CGC
  - “SOFT_TISSUE” - MartinezJimenez
  - “LMS” - MartinezJimenez
  - “OS” - MartinezJimenez
  - “ES” - MartinezJimenez
  - “RMS” - MartinezJimenez
  - “SARC” - Bailey
  - “Connective_Chondro” - Kinnersley
  - “Connective_Leiomyo” - Kinnersley
  - “Connective_Liposarc” - Kinnersley
  - “Connective_Myxofibro” - Kinnersley
  - “Connective_Osteosarc” - Kinnersley
  - “Connective_SS” - Kinnersley
  - “Connective_SCS” - Kinnersley
- SBC
  - “small intestine” - CGC
  - “SBC” - MartinezJimenez

- SCLC
  - “small cell lung carcinoma” - CGC
  - “lung” - CGC
  - “lung cancer” - CGC
  - “lung carcinoma” - CGC
  - “SCLC” - CGC
  - “SCLC” - MartinezJimenez
  - “Lung_SCLC” - Kinnersley
- SKCM
  - “Spitzoid tumour” - CGC
  - “desmoplastic melanoma” - CGC
  - “melanoma” - CGC
  - “skin” - CGC
  - “skin cancer” - CGC
  - “MEL” - MartinezJimenez
  - “Skin_Melanoma” - Kinnersley
- SS
  - “synovial sarcoma” - CGC
  - “Connective_SS” - Kinnersley
- STAD
  - “diffuse gastric” - CGC
  - “gastric” - CGC
  - “gastric cancer” - CGC
  - “gastric carcinoma” - CGC
  - “stomach adenocarcinoma” - CGC
  - “stomach carcinoma” - CGC
  - “STAD” - MartinezJimenez
  - “STAD” - Bailey
  - “Stomach_AdenoCA” - Kinnersley
- THCA
  - “anaplastic thyroid” - CGC
  - “anaplastic thyroid cancer” - CGC
  - “follicular thyroid” - CGC
  - “medullary thyroid” - CGC
  - “papillary thyroid” - CGC
  - “thyroid” - CGC
  - “thyroid cancer” - CGC
  - “WDTC” - MartinezJimenez
  - “THCA” - Bailey
- UCEC
  - “endometrial” - CGC
  - “endometrial carcinoma” - CGC
  - “endometrioid carcinoma” - CGC
  - “endometrium” - CGC
  - “endometroid carcinoma” - CGC
  - “uterine serous carcinoma” - CGC
  - “UCEC” - MartinezJimenez
  - “UCEC” - Bailey
  - “Uterus_AdenoCA” - Kinnersley
- UCS
  - “UCS” - MartinezJiminez

    - “UCS” - Bailey
- UVM
    - “uveal melanoma” - CGC
    - “UM” - MartinezJimenez
    - “UVM” - Bailey
- WT
    - “Wilms tumour” - CGC
    - “WT” - MartinezJimenez
